# High-resolution Mean Apparent Propagator (MAP) MRI for *In Vivo* Assessment of Brain Microstructure

**DOI:** 10.64898/2026.12.18.775242

**Authors:** Alexandru V. Avram, An T. Vu, Magdoom Kulam Najmudeen, Alexander J.S. Beckett, David A. Feinberg, Peter J. Basser

## Abstract

**Introduction:** High-resolution diffusion MRI with strong diffusion weighting can reveal mesoscopic tissue organization such as cortical layers and cytoarchitectonic boundaries; however, technical limitations have constrained *in vivo* implementations. We evaluated the feasibility and anatomical sensitivity of submillimeter mean apparent propagator (MAP) MRI in the human brain.

**Materials and Methods:** Five healthy adults underwent diffusion MRI on the NexGen 7T scanner with high-performance gradients using a 26-minute protocol at 900 *µ*m isotropic resolution and *b*_max_ = 3000 s*/*mm^2^. MAP and diffusion tensor parameters were summarized within tissue and anatomical regions. Analyses compared native-resolution with retrospectively downsampled 1.8-mm data and return-to-axis probability (RTAP)-based with registered *T*_1_-weighted tissue segmentations. Cortical-depth analyses sampled three gray matter compartments and adjacent superficial white matter. Anatomically constrained tractography was evaluated as an illustrative application.

**Results:** MAP parameter maps revealed strong tissue contrast and fine cortical and subcortical detail in all five participants. Compared with downsampled data, 900 *µ*m maps more clearly depicted cortical-depth patterns, gray–white matter interfaces, and fine subcortical anatomy. RTAP supported native-space tissue segmentation with partial agreement with the structural-image-based comparator. Regional summaries demonstrated depth-dependent contrast, particularly in return-to-plane probability (RTPP) and anisotropy metrics. Selected RTPP transitions showed visual correspondence with FreeSurfer macroanatomical parcel boundaries across participants. Fiber orientation distributions estimated from MAP-synthesized signals supported exploratory tractography.

**Conclusion:** Submillimeter MAP-MRI is research-feasible on the NexGen 7T platform and provides complementary quantitative contrasts for tissue segmentation and characterization of cortical-depth and regional brain organization. These findings support further development of subject-specific, microstructure-informed brain mapping, with independent validation needed to establish cytoarchitectonic specificity and clinical utility.

## 1 Introduction

### 1.1 From Nanoscopic to Mesoscopic Brain Organization

Recent advances in three-dimensional electron microscopy (EM) have revealed an extraordinarily rich and hierarchically organized architecture of brain tissue spanning nanoscopic, microscopic, and mesoscopic length scales (Shapson-Coe et al., 2024). At nanometer resolution, individual cellular elements—including dendrites, axons, synapses, and glial processes—can be reconstructed with remarkable completeness within small, fixed tissue samples. When these features are aggregated across spatial scales on the order of several hundred micrometers, systematic variations in tissue organization become apparent. At this mesoscopic scale, distinctive architectural motifs emerge, including cortical layers composed of cell populations that differ in size, shape, orientation, and packing density, as well as subcortical nuclei (K. Saleem et al., 2026; K. S. Saleem et al., 2023) with region-specific cytoarchitectonic signatures (Shapson-Coe et al., 2024). These mesoscale structural features are closely linked to brain function and connectivity, and their disruption is a hallmark of numerous neurological and neuropsychiatric disorders, including neurodegeneration, neuroinflammation, traumatic brain injury (TBI), and developmental disorders.

Despite their importance, the ability to characterize mesoscopic brain organization non-invasively and across the entire brain in living humans remains limited. Conventional structural MRI provides excellent macroscopic anatomical contrast but limited specificity to tissue microstructure and cytoarchitecture. Diffusion MRI (dMRI), by contrast, is intrinsically sensitive to the structural organization of neural tissue because it encodes the thermally driven displacement of endogenous water molecules within the local cellular environment. In this sense, water molecules followed in dMRI effectively “palpate” tissue microstructure at microscopic length scales substantially finer than the nominal imaging voxel.

### 1.2 MAP-MRI as a Quantitative Probe of Tissue Microstructure

Diffusion tensor imaging (DTI) (Basser et al., 1994), the most widely used dMRI framework, captures the leading-order Gaussian properties of the net displacement distribution. DTI-derived metrics such as mean diffusivity (MD) reflect tissue cellularity and extracellular water content (Pierpaoli et al., 1996), while fractional anisotropy (FA) delineates coherent white matter pathways through directional biases in diffusion. However, the Gaussian diffusion model underlying DTI is insufficient to characterize water migration in complex biological tissue, particularly in gray matter, where diffusion is strongly influenced by heterogeneous cellular environments, restricted geometries, and multiple microstructural compartments.

Mean apparent propagator MRI (MAP-MRI) (Özarslan et al., 2013) is a clinically feasible (Avram et al., 2016) and principled generalization of DTI that uses diffusion-weighted images (DWIs) across a broad range of diffusion sensitizations and gradient orientations to reconstruct the three-dimensional average propagator, i.e., the distribution of net displacements of diffusing water molecules within each voxel. MAPMRI does not make any assumptions about the underlying tissue microstructure and does not assign signal components to specific tissue geometries or cellular compartments. In tissues with arbitrary microstructure, for a fixed diffusion time (Stejskal & Tanner, 1965), MAP-MRI efficiently approximates the signal in q-space (and the propagator in displacement space) using a fast-converging series of Fourier-dual Gauss-Hermite basis functions. This model-free continuous analytical representation accommodates complex diffusion behavior in tissues with arbitrary microstructure. Therefore, evaluating the fitted expansion at alternative q-space sampling locations allows a single MAP-MRI fit to generate synthetic diffusion-weighted datasets for multiple downstream analyses (Avram et al., 2017), including diffusion kurtosis imaging (DKI) (Jensen et al., 2005), generalized DTI (Liu et al., 2004; Özarslan & Mareci, 2003), isotropic generalized DTI (Avram et al., 2018), and constrained spherical deconvolution (CSD).

MAP-MRI yields quantitative descriptors of the diffusion propagator that can be measured in vivo with good reproducibility, provided sufficiently large b-values and dense orientation samplings are used (Avram et al., 2016) . These metrics are modulated by important features of tissue microstructure. Propagator anisotropy (PA) reflects the degree of alignment and packing of elongated cellular structures and is sensitive to axonal density, myelination, and membrane permeability. Non-Gaussianity (NG) metrics capture microstructural heterogeneity, compartmental complexity, and diffusion restriction. The family of zero-displacement probabilities—including return-to-origin probability (RTOP), return-to-axis probability (RTAP), and return-to-plane probability (RTPP)—provides geometric descriptors of diffusion restriction and are sensitive to cellular density, compartment size and shape, membrane properties, extracellular volume fraction, and cell packing. These parameters have demonstrated correlations with histological images in experimental fixed-brain studies (Avram, Saleem, Komlosh, et al., 2022; Pas et al., 2024; K. S. Saleem et al., 2021, 2024), although these associations do not establish a unique mapping to cellular properties in vivo.

Compared with multicompartment biophysical tissue models (Assaf & Basser, 2005; Assaf et al., 2008; H. Zhang et al., 2012), MAP-MRI offers an important conceptual advantage in that it does not rely on strong *a priori* assumptions regarding tissue geometry, compartment exchange, or microstructural composition. This model-free propagator framework may therefore provide greater robustness in complex tissue environments and in pathological conditions where standard model assumptions may not hold.

### 1.3 The Value of Mesoscopic Resolution

The scientific value and clinical utility of MAP-MRI is expected to increase substantially at submillimeter, or mesoscopic spatial resolutions. At conventional clinical resolutions of 2–3 mm, each voxel contains contributions from tissue elements spanning a broad range of orientations, compartment sizes, and microstructural environments. This intravoxel heterogeneity blurs the net displacements and limits sensitivity to local cytoarchitecture. As voxel size approaches the mesoscopic scale, intravoxel orientational dispersion decreases appreciably (Avram, Saleem, & Basser, 2022; Miller et al., 2011), increasing the net diffusion anisotropy within each voxel and enabling clearer visualization of local tissue organization, particularly within cortical gray matter where laminar and areal structure unfolds over spatial scales of approximately 200–500 *µ*m.

This principle has been demonstrated extensively in fixed tissue. High-resolution MAP-MRI in postmortem primate brains has shown strong correspondence with histological staining patterns (Avram, Saleem, Komlosh, et al., 2022; K. S. Saleem et al., 2023, 2024), enabling visualization of deep brain nuclei and direct atlas-free segmentation of cortical layers and cytoarchitectonic areas (Pas et al., 2024). Unlike histological or electron microscopy techniques, which require tissue sampling and are limited to small fields of view, MAP-MRI provides non-invasive whole-brain characterization of tissue microstructure by statistically aggregating microscopic information within each mesoscopic voxel.

These capabilities could have a considerable translational impact. MAP-MRI metrics have already demonstrated sensitivity to microstructural abnormalities in amyotrophic lateral sclerosis (H.-J. Chen et al., 2021), Alzheimer’s disease (Spotorno et al., 2022), traumatic brain injury (Gangolli et al., 2025), and Parkinson’s disease (Le et al., 2020). Extending these measurements to mesoscopic spatial resolutions could improve both the sensitivity and anatomical specificity of such biomarkers by resolving pathological changes within specific cortical structures or subcortical nuclei that are obscured at conventional resolutions. Potential applications include subject-specific cortical (Pas et al., 2024) and subcortical segmentation (K. S. Saleem et al., 2021) and high-resolution mapping of structural connectivity between cortical layers (Leuze et al., 2014), cortical areas, and deep brain nuclei. Such layer-specific structural connectomes could also provide information about the functional directionality of cortical pathways by distinguishing connections terminating in input versus output layers of specific cortical areas (L. Huber et al., 2021; Shipp, 2007; Yu et al., 2014).

### 1.4 Technical Challenges of In Vivo Whole-Brain Submillimeter MAP-MRI

Despite its promise, whole-brain submillimeter MAP-MRI *in vivo* remains technically challenging. MAP-MRI requires dense q-space sampling and strong diffusion sensitization to accurately reconstruct the propagator, placing substantial demands on signal-to-noise ratio (SNR), acquisition efficiency, and image stability. Small voxel volumes combined with strong diffusion attenuation at high b-values substantially reduce SNR, particularly in cortical and subcortical gray matter, where diffusion is intrinsically less restricted than in white matter. High SNR is also essential for accurate correction of subject motion and EPI-related geometric distortions, since heavily diffusion-weighted images often exhibit sparse anatomical contrast and limited structural support for image registration.

Achieving submillimeter whole-brain coverage (Huang et al., 2021; Wang et al., 2021) further requires extensive k-space sampling for each diffusion-weighted volume, substantially increasing acquisition time and susceptibility to subject motion, physiological pulsation, and scanner drift. Unlike submillimeter fMRI, which can leverage multishot acquisitions across repeated TRs (L. Huber et al., 2021), diffusion encoding introduces inter-TR phase variability that complicates reliable multishot dMRI acquisition, requiring long acquisitions with specialized navigators and reconstruction methods. Consequently, at the mesoscopic voxel scale, even dedicated dMRI studies (Dong et al., 2025; Heidemann et al., 2012; Setsompop et al., 2013; Wang et al., 2021) are often restricted to simplified acquisition schemes with relatively low b-values (e.g., DTI), limited angular sampling, partial brain coverage (Balasubramanian et al., 2021), or prolonged scan durations that remain impractical for routine clinical imaging (Heidemann et al., 2012; Wang et al., 2021).

The objective of this study was to evaluate the feasibility and anatomical sensitivity of whole-brain submillimeter MAP-MRI *in vivo* within a practical acquisition time. To address the technical challenges described above, we employed the NexGen 7T MRI system equipped with a high-performance gradient coil system (D. Feinberg et al., 2021; D. A. Feinberg et al., 2023) and developed an optimized 26-minute whole-brain MAP-MRI protocol at 900-*µ*m isotropic resolution. We investigated whether microstructural parameters obtained with *in vivo* MAP-MRI at unprecedented resolution could reveal insights into mesoscopic tissue organization throughout the living human brain. We assessed tissue and regional MAP contrasts, cortical-depth variation, agreement between RTAP-based and structural-image-based tissue segmentations, and the effects of retrospective spatial downsampling. Tractography and correspondence with macroanatomical cortical parcels were evaluated descriptively.

## 2 Methods

Five healthy adult volunteers (mean age 30.8 ± 5.72; range 24-39 years old; three women) were recruited and enrolled in this prospective cross-sectional feasibility study between September 2024 and May 2025 through institutional advertisement. Imaging data were acquired during the same recruitment period. Inclusion criteria were age 18 years or older and absence of self-reported neurologic or psychiatric disease. Exclusion criteria included standard contraindications to MRI (including implanted metallic devices, pregnancy, or claustrophobia). No participants were excluded after enrollment. The sample size (n = 5) was determined pragmatically for this initial technical feasibility study and was not based on formal power calculations . All imaging was performed under a protocol approved by the Institutional Review Board at UC Berkeley (CPHS no. 2020-07-13437), and written informed consent was obtained from all participants prior to imaging.

All scans were acquired on the NexGen 7T MRI scanner equipped with a high-performance head-only gradient system capable of a maximum gradient amplitude of 200 mT/m and a slew rate of 900 T/m/s (D. Feinberg et al., 2021; D. A. Feinberg et al., 2023). A 64-channel RF receive array was used for signal reception (Keil et al., 2013; Shajan et al., 2011). The combination of ultra-high field strength, strong gradients, and high-density receive coverage was selected to maximize *in vivo* signal-to-noise ratio (SNR) and acquisition efficiency for high-resolution diffusion MRI while reducing sensitivity to peripheral cortical signal loss, motion-related blurring, and distortion-correction errors.

The NexGen gradient and acquisition hardware have been characterized in dedicated studies (D. Feinberg et al., 2021; D. A. Feinberg et al., 2023; Vu et al., 2025). These reports provide hardware context but do not constitute subject-specific validation of the present data. No dedicated correction for gradient nonlinearities, concomitant fields, or signal drift was performed in this study.

### 2.1 MRI Data Acquisition

Diffusion-weighted images (DWIs) were acquired using a diffusion-weighted spin-echo sequence (Vu et al., 2025) with single-shot echo-planar imaging (EPI) readout in the axial plane. Acquisition parameters were: field-of-view (FOV) = 207 *×* 207 *×* 137 mm^3^, voxel size = 900 *µ*m isotropic, TE/TR = 52/5500 ms, readout bandwidth = 2175 Hz/pixel, GRAPPA factor = 3, 96 reference lines, multiband factor = 3, and partial Fourier encoding = 0.75. The 29.7 ms EPI readout used an echo train length of 58 and echo spacing of 520 *µs* (effective echo spacing 173.3 *µs*) . Diffusion sensitization was implemented using a monopolar Stejskal–Tanner scheme with gradient pulse duration *δ* = 7 ms and pulse separation Δ = 27 ms.

A total of 279 DWIs were acquired with uniform sampling within each shell and across shells (Avram et al., 2018; Koay et al., 2012) including 228-DWI dataset using b = 0(11), 100(4), 400(7), 700(11), 1000(15), 1300(21), 1600(25), 1900(29), 2200(33), 2600(35), 3000(37) *s/mm*^2^ and a 51-DWI single-shell dataset with reversed phase-encoding blip polarity (Andersson et al., 2003) using b = 0(3), 2000(48) *s/mm*^2^. The orders of the gradient tables were randomized within the blip-up and blip-down scans. To minimize data loss due to potential subject motion, the 228 blip-up DWIs were acquired in 3 separate scans with 76 DWIs each. Meanwhile, the blip-reversed DWIs were acquired in a single scan with 51 DWIs. Both the magnitude and phase components of the DWI signals were recorded. Total diffusion MRI acquisition time was 25 minutes and 35 seconds.

Two structural scans were acquired to support co-registration, segmentation, and cortical parcellation. A sagittal T2-weighted 3D turbo spin-echo (TSE) scan was acquired at 750-*µ*m isotropic resolution (TE/TR = 319/5900 ms, flip angle = 105*^◦^*, bandwidth = 200 Hz/pixel, GRAPPA factor = 4, FOV = 240 *×* 255 mm^2^; acquisition time = 6 min 12 s) and used as an anatomical reference during diffusion motion and distortion correction after alignment to the baseline diffusion image. A sagittal T1-weighted 3D MP2RAGE scan was acquired at 750-*µ*m isotropic resolution (TE/TR = 2.03/4300 ms, TI1/TI2 = 1000/3200 ms, flip angle_1_/flip angle_2_ = 4*^◦^*/4*^◦^*, bandwidth = 200 Hz/pixel, GRAPPA factor = 3, FOV = 240 *×* 255 mm^2^; acquisition time = 8 min 45 s) for tissue segmentation and cortical parcellation. Acquisition parameters for all scans are summarized in **Table 1**.

**Table 1:** MRI Acquisition Parameters.

| **Parameter** | **Diffusion MRI (MAP-MRI)** | **T1-Weighted MP2RAGE** | **T2-Weighted TSE** |
|---|---|---|---|
| Acquisition plane | Axial (2D) | Sagittal (3D) | Sagittal (3D) |
| FOV (mm<sup>2</sup>) | 207 × 207 | 240 × 255 | 240 × 255 |
| Spatial resolution | 900 *μ*m | 750 *μ*m | 750 *μ*m |
| TR (ms) | 5500 | 4300 | 5900 |
| TE (ms) | 52 | 2.03 | 319 |
| TI (ms) | — | 1000/3200 | — |
| Flip angle | 90° | 4°/4° | 105° |
| Bandwidth (Hz/pixel) | 2175 | 200 | 200 |
| Parallel imaging | GRAPPA 3 | GRAPPA 3 | GRAPPA 4 |
| Multiband factor | 3 | — | — |
| Partial Fourier | 0.75 | — | — |
| *b*-values (s/mm<sup>2</sup>) | 10 shells (*b*<sub>max</sub> = 3000) | — | — |
| Number of volumes | 279 (51 reversed phase) | — | — |
| Diffusion pulse duration *δ* (ms) | 7 | — | — |
| Diffusion pulse separation Δ (ms) | 27 | — | — |
| Acquisition time (min:s) | 25:35 | 8:45 | 6:12 |

### 2.2 Structural MRI processing

The 0.75-mm *T*_2_-weighted image was rigidly aligned with ANTs to the first 0.9-mm baseline (b = 0 s*/*mm^2^) diffusion image and used as an anatomical reference during TORTOISE motion and distortion correction. MP2RAGE images were processed to obtain a *T*_1_-weighted volume suitable for FreeSurfer cortical parcellation (Fischl, 2012; Marques et al., 2010). Structural images were subsequently transformed into the corrected diffusion grid for the structural comparisons and anatomical ROI analyses described below.

### 2.3 Diffusion MRI Preprocessing

For each participant, a background noise proxy was estimated as the standard deviation of signal in a region outside the brain in the raw magnitude baseline image, before denoising and TORTOISE processing. Displayed DWI intensities were divided by this value. We refer to these values as background-noise-normalized signal rather than calibrated voxelwise SNR: magnitude noise statistics, spatially varying parallel-imaging noise, and changes introduced by denoising and interpolation limit this estimate. The joint complex diffusion data (real and imaginary) were denoised using NORDIC (Moeller et al., 2021; Veraart et al., 2016). TORTOISE v4 (Irfanoglu et al., 2025) was then used for Gibbs-ringing correction (Kellner et al., 2016) and motion, eddy-current, and susceptibility-distortion correction using the opposite-phase-encoding acquisitions and the aligned *T*_2_-weighted reference (Irfanoglu et al., 2015) (**Supporting Information 1**). All 279 DWIs were used in this step. The diffusion *b*-matrix was rotated for each volume using the rotational component of the estimated motion transform. Final corrected DWIs were resampled with cubic B-spline interpolation at 0.9-mm isotropic resolution in RAS coordinates. Here, “native diffusion space” denotes this corrected diffusion grid, not an unresampled acquisition or a structurally independent preprocessing pipeline. Registrations were visually assessed; no participant dataset was excluded. **Figure 1** summarizes the workflow, and processing commands are described in **Supporting Information 1**.

**Figure 1:**
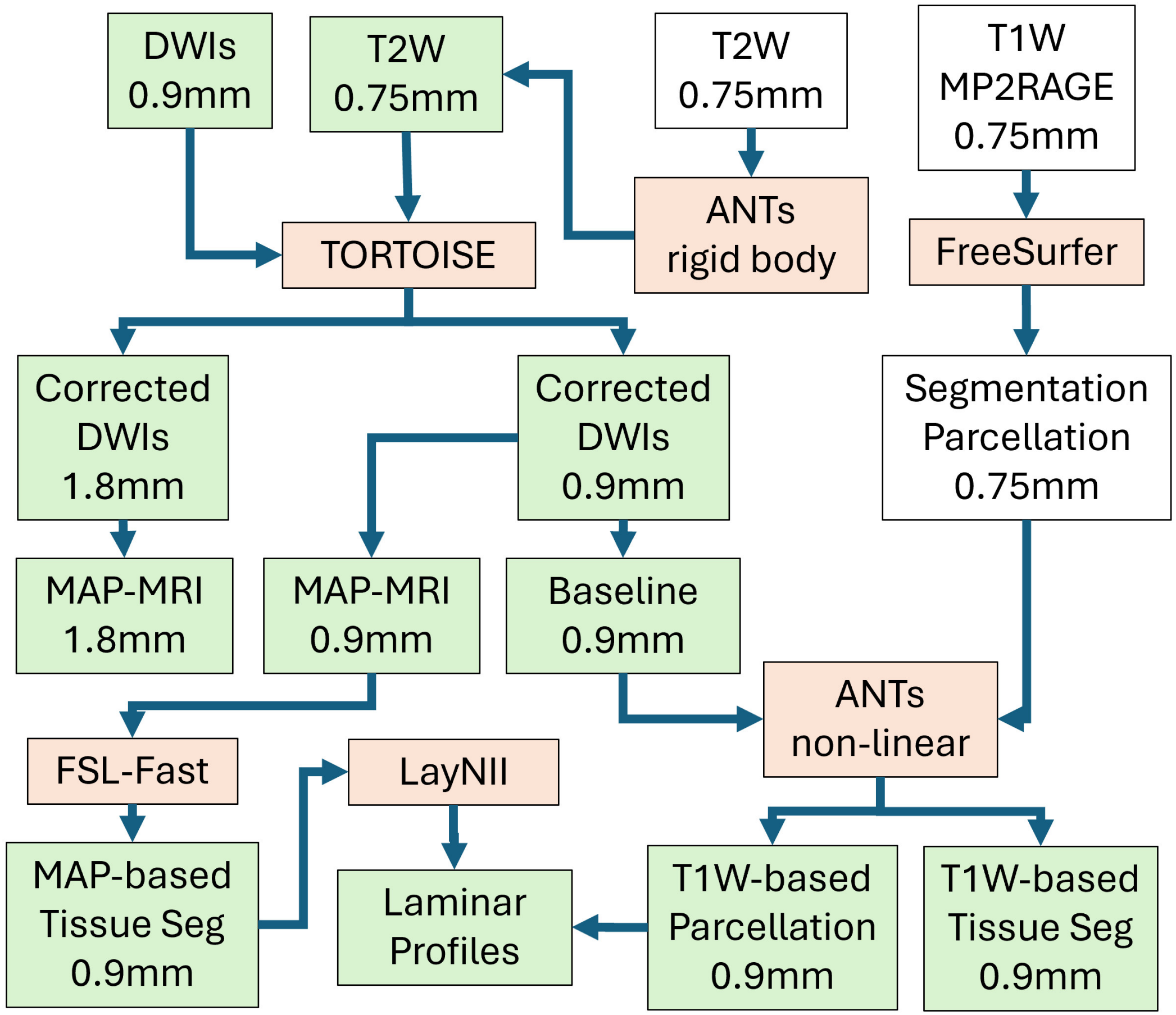
Data processing workflow. Light green boxes indicate data represented in the diffusion coordinate reference frame; corrected diffusion data have undergone motion/distortion correction and resampling. Detailed commands for processing steps (pink boxes) are available in **Supporting Information 1.**

The corrected diffusion data were brain-masked using FSL BET (Y. Zhang et al., 2001). To assess the effect of improved spatial resolution, we retrospectively downsampled the corrected magnitude DWIs to 1.8-mm isotropic resolution by adding each nonoverlapping 2 *×* 2 *×* 2 block of 0.9-mm voxels, without an additional interpolation kernel. MAP parameters were refitted from these downsampled signals rather than downsampling fitted parameter maps. This within-dataset comparison holds acquisition timing and encoding fixed, but does not reproduce a prospectively acquired lower-resolution scan.

### 2.4 MAP-MRI Parameter Estimation

MAP-MRI fitting used the TORTOISE implementation of the three-dimensional Gauss–Hermite expansion (Özarslan et al., 2013), truncated at order 4. No signal normalization was applied before fitting, no additional regularization was used, and propagator positivity was constrained on a finite displacement-space grid. All available *b*-shells were used to estimate the MAP basis scaling parameters and coefficients. Conventional DTI parameters were estimated separately using measurements with *b ≤* 1500 s*/*mm^2^. Thus, the MAP basis scaling and reported DTI metrics used different fitting ranges. To examine sensitivity to truncation order, we also fitted order 6 and compared parameter and root-mean-square residual maps (**Supporting Information 2**).

We computed conventional DTI-derived parameters, including fractional anisotropy (FA), mean diffusivity (MD), axial diffusivity (AD), and radial diffusivity (RD), as well as MAP-MRI parameters, including propagator anisotropy (PA), non-Gaussianity (NG), return-to-origin probability (RTOP), return-to-axis probability (RTAP), and return-to-plane probability (RTPP). PA summarizes the orientational dispersion of diffusing water displacements, while NG quantifies departures from Gaussian diffusion. RTOP, RTAP, and RTPP are zero-displacement probabilities that reflect diffusion restriction in three, two, and one dimensions, respectively, with dimensions of inverse volume, inverse area, and inverse length, respectively. In idealized experimental conditions with impermeable pore membranes, short gradient pulses and sufficiently long diffusion times, these parameters quantify statistical geometric descriptors of average pore volume, cross-sectional area, and length, respectively. Under the finite pulse conditions of our in vivo experiment, they should not be interpreted as direct measurements of average pore size, cell density, or permeability.

The 1.8-mm data were analyzed using the same MAP fitting procedure as the 0.9-mm data. Parameter maps were compared visually in all five participants to assess the visibility of cortical-depth patterns, tissue interfaces, and fine subcortical structures. No formal statistical test of resolution-dependent differences was performed.

### 2.5 Brain Tissue Segmentation in the Native Diffusion Space

RTAP-based tissue classification into gray matter (GM), white matter (WM), and cerebrospinal fluid (CSF) was performed with FSL FAST on the corrected diffusion grid (Y. Zhang et al., 2001). The registered *T*_1_-weighted volume was processed with the same FAST command to provide a structural-image-based comparator (see comments in **Supporting Information 1**). Agreement of the resulting CSF, GM, and WM maps was summarized using Dice similarity coefficients and tissue volumes; GM–

WM interface correspondence was assessed visually in all five participants. The structural segmentation was a comparator, not anatomical ground truth. RTAP classification does not require transfer of *T*_1_-derived tissue labels, avoiding errors from cross-modality registration/interpolation and preserving direct spatial correspondence between tissue boundaries and diffusion-derived microstructural parameters. The computation of RTAP relied on diffusion preprocessing, which used a *T*_2_-weighted reference with contrast similar to the baseline DWI during motion/distortion correction.

### 2.6 Region-of-Interest Analysis

Cortical parcellation and subcortical labeling were obtained from the MP2RAGE-derived *T*_1_-weighted volume (O’Brien et al., 2014) using FreeSurfer 8.2.0 (Fischl, 2012). ANTs nonlinear registration with a mutual-information metric aligned the *T*_1_-weighted volume to the corrected baseline diffusion reference (Avants et al., 2009). The transformation was applied with linear interpolation to structural intensities and nearest-neighbor interpolation to labels. Transformed FreeSurfer labels defined the thalamus, caudate, putamen, pallidum, hippocampus, amygdala, and nucleus accumbens ROIs; FAST did not generate these anatomical labels. RTAP-based tissue maps defined tissue ROIs. FreeSurfer cortical parcels were used for regional summaries and qualitative comparison with RTPP transitions, not as cytoarchitectonic ground truth.

In subcortical and tissue ROIs, we computed the statistics (median, 25th and 75th percentiles) for each subject, as well as the group statistics (mean and standard deviation) of ROI-median values.

### 2.7 Cortical Depth Profiles

The RTAP-based tissue segmentation was processed with LayNii (L. R. Huber et al., 2021) using equidistant spacing to define three cortical GM depth compartments (superficial, middle, and deep cortex) and an adjacent superficial WM compartment. The WM compartment is not a fourth cortical GM depth. These compartments were intersected with the registered FreeSurfer cortical parcels. For each participant and region, the median parameter value was computed within each compartment; group plots summarize the mean and standard deviation of these five participant-level medians. These are coarse depth-compartment summaries, not histological-layer measurements or continuous surface-normal profiles. With only approximately 3–4 voxels across much of the cortical ribbon, partial-volume effects and segmentation errors can influence adjacent compartments.

### 2.8 Statistical Analysis

Analyses were descriptive and exploratory. Within-participant ROI distributions were summarized by medians and interquartile ranges; group summaries report means and standard deviations of participant-level medians. Standard deviations describe between-participant variability, not scan–rescan repeatability or uncertainty of individual voxel estimates. No formal hypothesis tests, boundary-distance analyses, permutation tests, or confidence intervals were calculated. The five participants, rather than individual voxels, constitute the independent observational units for group summaries.

### 2.9 Fiber Orientation Distribution Estimation and Tractography

To characterize within-voxel fiber orientations, we synthesized a single-shell diffusion-weighted dataset from the voxel-wise MAP-MRI fits (**Supporting Information 1**). Using the fitted coefficients, basis scaling parameters, and diffusion tensor eigenvectors, we evaluated the MAP signal expansion at *b* = 3000 s*/*mm^2^ along 128 gradient directions distributed approximately uniformly over the unit sphere.

We applied constrained spherical deconvolution (CSD) to the MAP-synthesized signals to estimate fiber orientation distributions (FODs) with a maximum spherical harmonic degree of *ℓ*_max_ = 8 (J. D. Tournier et al., 2007; J.-D. Tournier et al., 2012) (**Supporting Information 1**). The FODs were used to visualize local diffusion orientations and perform tractography. Cortical FODs were interpreted as orientation descriptors rather than measurements of specific cellular populations.

As an illustrative application, we performed whole-brain probabilistic tractography in native diffusion space using second-order integration over fiber orientation distributions (iFOD2) in MRtrix3 (J.-D. Tournier et al., 2012). A five-tissue-type (5TT) image generated from the return-to-axis probability (RTAP)-based segmentation constrained streamline propagation and termination using anatomically constrained tractography (ACT) (Smith et al., 2012). Streamlines were seeded at the gray matter–white matter interface (**Supporting Information 1**).

## 3 Results

All five healthy volunteers completed the protocol, and no participant dataset was excluded. **Figure 2** shows individual baseline and diffusion-weighted volumes at *b* = 1300, 2200, and 3000 s*/*mm^2^ after correction. For visualization, corrected DWI intensities were normalized by the standard deviation measured in a background region of the raw magnitude baseline image. This normalization provides a common signal-to-background-noise scale across participants; it does not account for spatial variation in noise or changes in noise variance introduced by denoising and interpolation. Baseline intensity variation was consistent with *B*_1_ inhomogeneity. Chemical-shift ghosting was visible in participant 4, for whom fat suppression was inadvertently disabled. Visual inspection did not reveal additional systematic misregistration or gross signal dropout.

**Figure 2:**
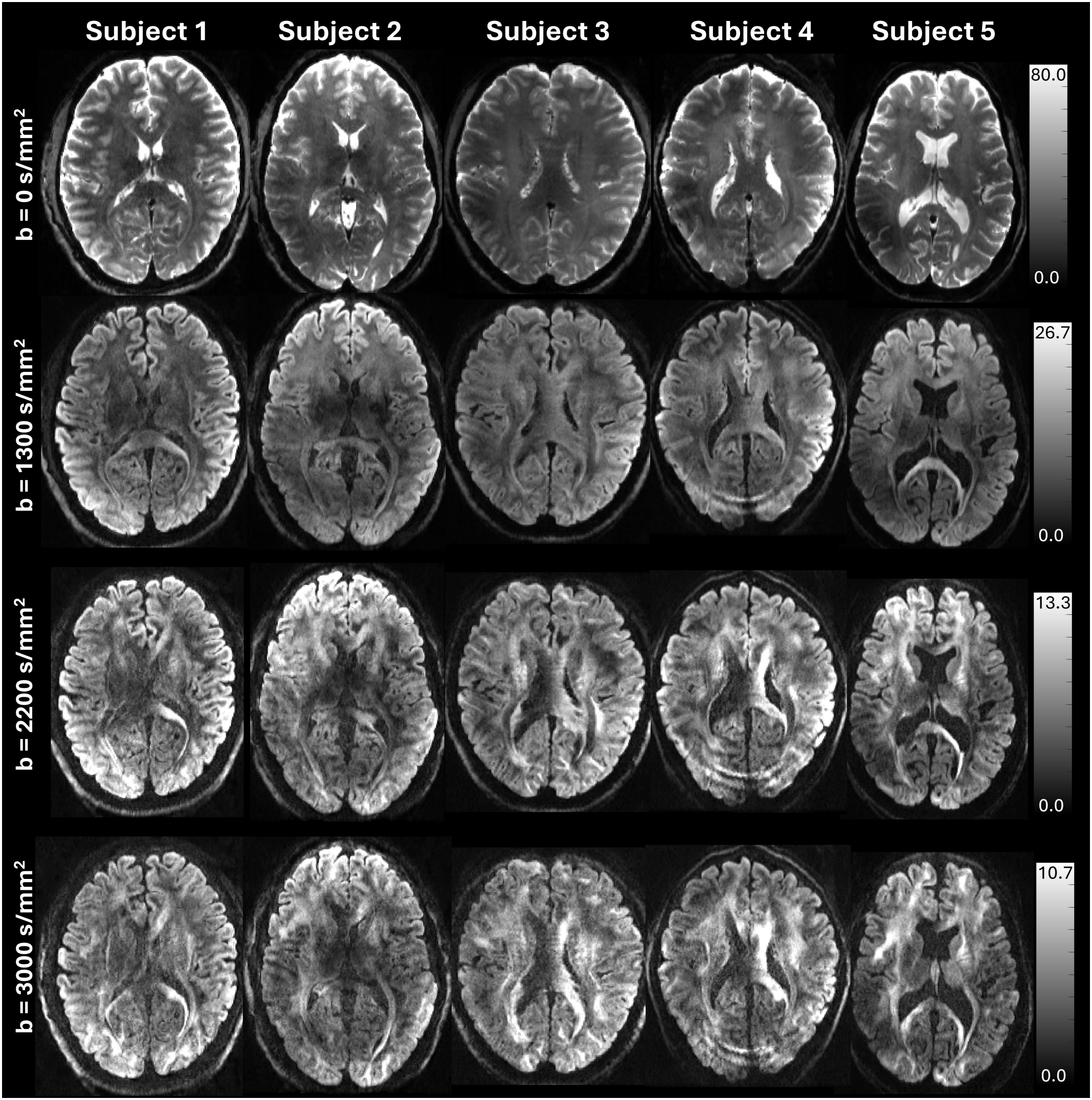
Axial views of individual single-direction 900-*µm*-resolution DWIs after motion and distortion correction at different b-values. Intensities are divided by a raw-background noise to provide a proxy for SNR and enable consistent scaling across subjects. To improve visualization, signal intensities in DWIs acquired with b=0, 1300, 2200, 3000 *s/mm*^2^ were rescaled by *×*1, *×*3, *×*6, *×*7.5, respectively, and the colorbars were adjusted accordingly.

### 3.1 High-Resolution In Vivo MAP-MRI Parameters

All DTI and MAP-MRI parameters exhibited values within previously reported ranges and tissue contrasts consistent with lower-resolution 3T studies (**Figures 3A-B**). FA, PA, RTAP, and RTOP spanned particularly broad dynamic ranges, driven primarily by pronounced differences between gray and white matter.

**Figure 3:**
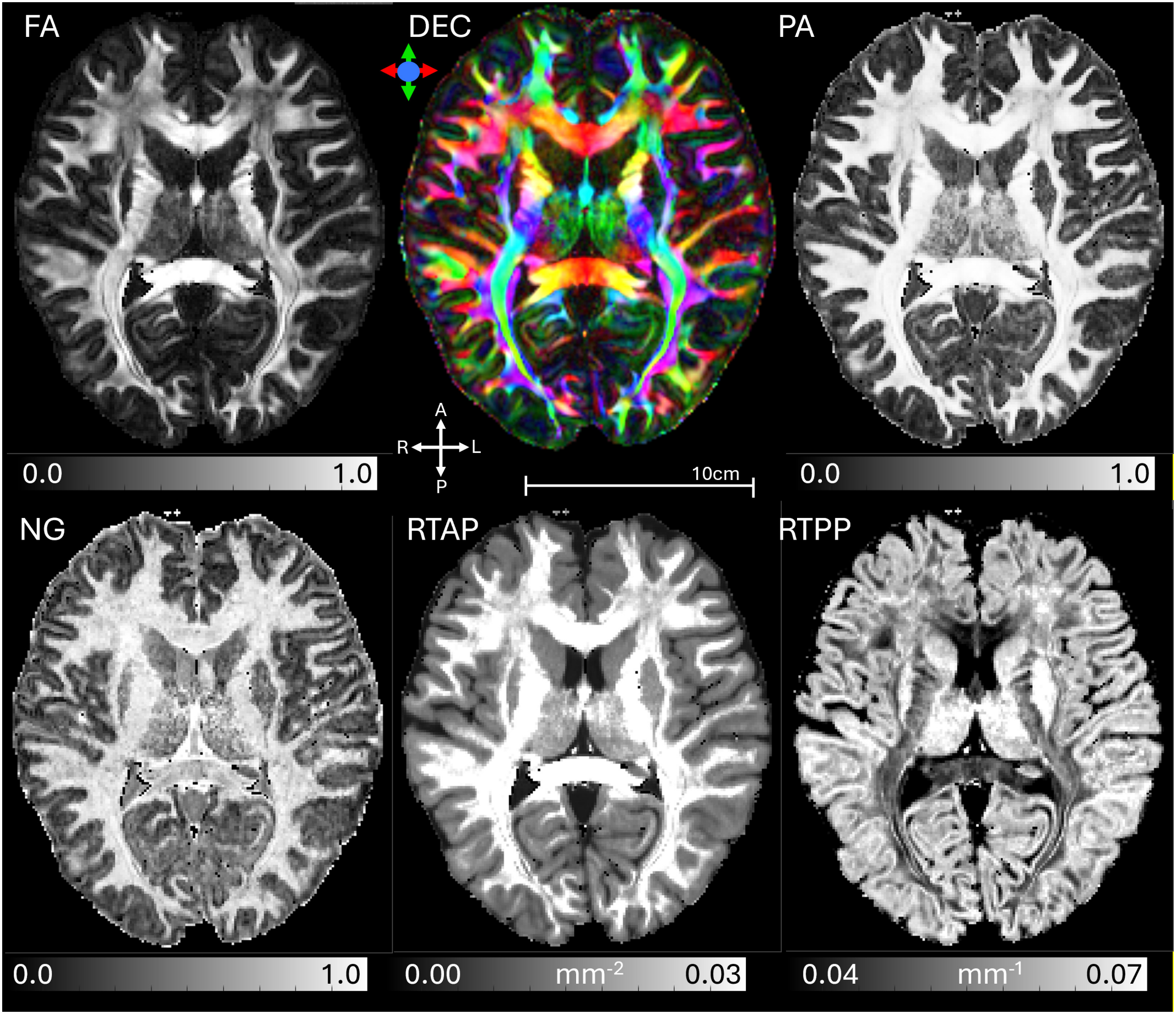
Axial views of microstructural DTI and MAP-MRI parameters acquired with 900-*µm* isotropic resolution during a 26-minute scan in a representative healthy volunteer. These quantitative parameters provide a comprehensive tissue microstructural characterization, revealing excellent contrast and good visualization of fine anatomical details in cortical and subcortical regions.

A fourth-order MAP-MRI expansion was selected to match the diffusion-weighting range and signal quality of the present acquisition. The expansion order required to represent the diffusion signal depends on the complexity of its angular and radial dependence over the sampled *q*-space range; higher maximum *b*-values generally require additional terms to capture departures from Gaussian diffusion. For the present densely sampled acquisition (279 volumes, *b*_max_ = 3000 s*/*mm^2^), the signal quality illustrated in **Figure 2** and previous in vivo characterization of MAP-MRI (Avram et al., 2016) support fourth-order reconstruction as an appropriate balance between representational flexibility and estimation stability. This choice also provides a compact analytical representation of the measured signal, limiting the contribution of noise to higher-order coefficients. As an acquisition-specific check, we additionally fitted sixth-order expansions and compared the resulting parameter maps and root-mean-square residual maps (**Supporting Information 2**). The similar anatomical contrasts and residual patterns obtained with both orders supported retaining the more parsimonious fourth-order expansion for all subsequent analyses.

Fractional anisotropy (FA) and direction-encoded color (DEC) maps (**Figures 3A-B**) provided excellent contrast within white matter, enabling clear visualization of major fiber pathways based on local diffusion anisotropy and dominant orientation. However, in regions of complex fiber architecture such as the centrum semiovale, FA exhibited reduced signal due to intravoxel orientation dispersion. In contrast, MAP-derived propagator anisotropy (PA) preserved anisotropic contrast in these regions (**Figure 3C**), reflecting the higher-order characterization of diffusion provided by the propagator framework. Non-Gaussianity (NG) maps (**Figure 3D**) demonstrated elevated signal throughout white matter and provided sharper delineation of the gray-white matter interface compared with FA at submillimeter resolution.

Together, PA and NG revealed fine-grained subcortical structural variation that was less apparent on conventional DTI-derived maps.

Notably, return-to-axis probability (RTAP) and mean diffusivity (MD) maps acquired at 900-*µ*m isotropic resolution exhibited tissue contrast patterns closely resembling those observed in T1-weighted MP2RAGE and T2-weighted turbo spin-echo (TSE) images, respectively (**Figure 4**), despite the fundamentally different biophysical mechanisms underlying these contrasts. RTAP demonstrated relatively hyperintense white matter and hypointense gray matter, similar to T1-weighted imaging, whereas MD demonstrated relatively hyperintense gray matter and hypointense white matter, resembling T2-weighted contrast. These findings suggest that MAP-derived parameters can mimic key structural tissue contrasts directly from a diffusion acquisition.

**Figure 4:**
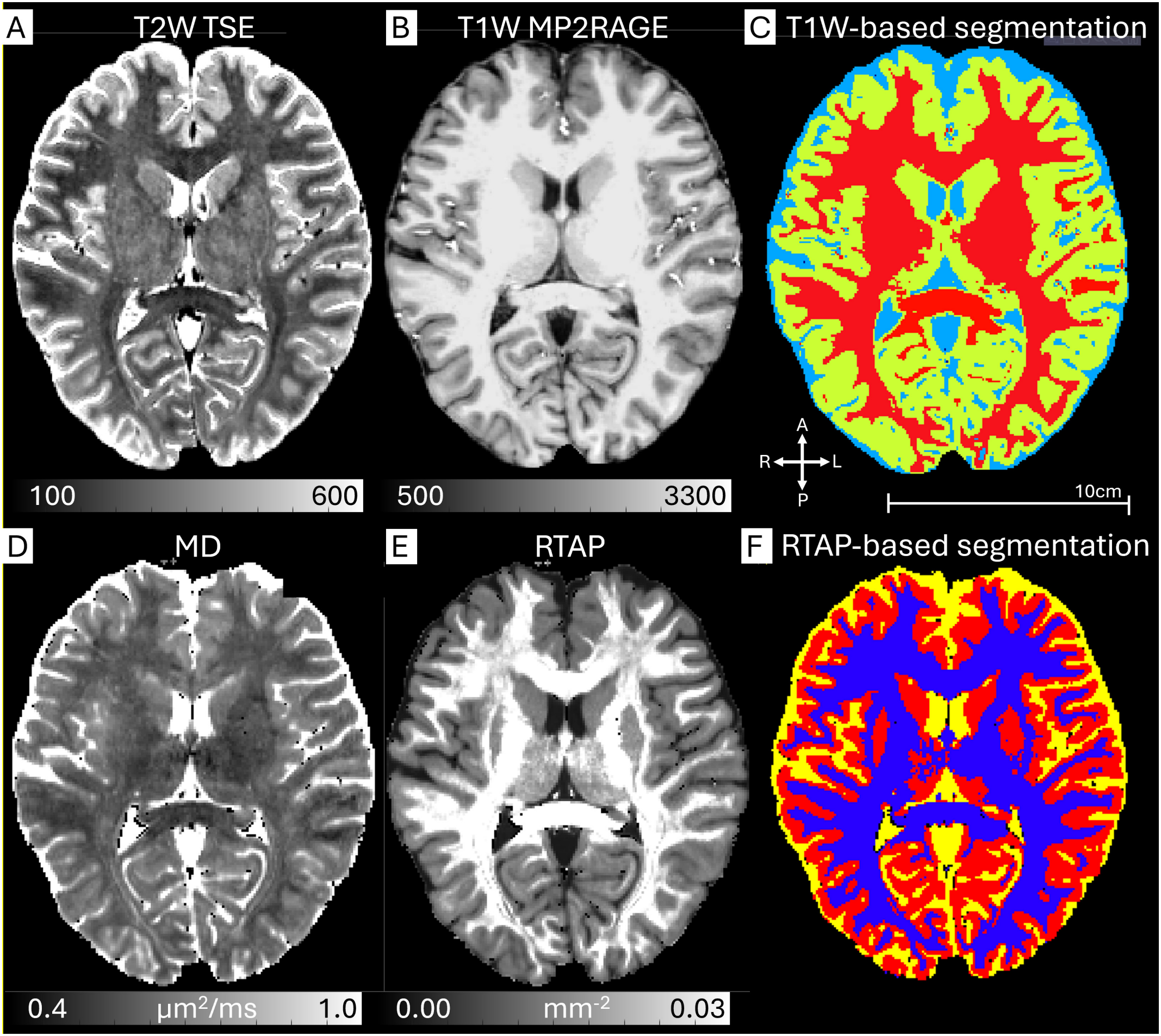
Axial views comparing conventional structural T_2_- and T_1_-weighted MRIs with DTI-derived mean diffusivity (MD) and MAP-derived return-to-axis probability (RTAP), respectively, in a representative healthy volunteer. RTAP and registered structural-image contrasts are shown for comparison. Quantitative tissue-classification agreement in all five participants is reported in Figure 8 and **Table 3**; neither classification is treated as anatomical ground truth.

Sagittal views showed fine anatomical detail in WM and deep GM (**Figure 5**). The internal capsule and corona radiata were visible in RTPP, FA, and PA-modulated DEC maps, and contrast delineated the putamen, caudate, and thalamus. These views illustrate anatomical visibility but do not independently validate spatial accuracy, effective resolution, or the cellular origins of the contrast.

**Figure 5:**
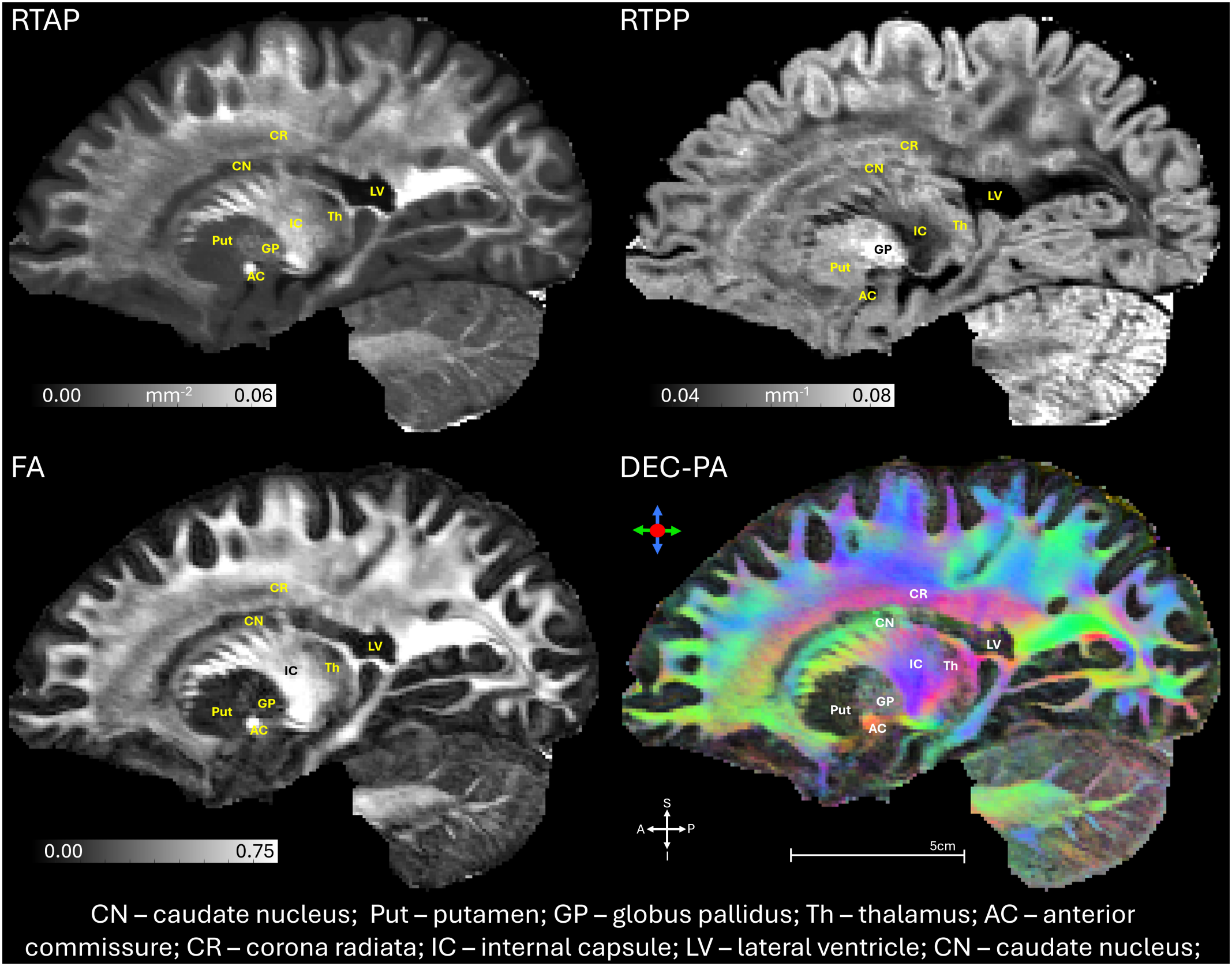
Sagittal views of the DTI/MAP-derived microstructural parameters shown in Figure 3 complement the visualization of the deep brain structures and fiber orientations in the internal capsule and the corona radiata, illustrating anatomical visibility in sagittal reformats.

Where cerebellar tissue was visible, RTAP and RTPP values were higher than in cerebral cortex (**Figure 5**), suggesting pronounced restricted diffusion in agreement with the presence of densely packed granule cell layer of the cerebellar cortex (Dell’Acqua et al., 2013). However, because cerebellar coverage varied and susceptibility distortion limited reliable analysis, these appearances were not used to infer cerebellar cellular density or to establish quantitative cerebellar findings.

**Table 2:** Group (N=5) statistics (mean *±* standard deviation) of median high-resolution DTI and MAP-MRI parameter values obtained in healthy volunteers.

| **ROI** | **FA** | **MD (***µm*<sup>2</sup>**/ms)** | **RD (***µm*<sup>2</sup>**/ms)** | **AD (***µm*<sup>2</sup>**/ms)** | **PA** | **NG** | **RTOP** ×10<sup>3</sup> **(***mm*<sup>-3</sup>**)** | **RTAP** ×10<sup>2</sup> **(***mm*<sup>-2</sup>**)** | **RTPP** ×10<sup>2</sup> **(***mm*<sup>-1</sup>**)** |
|---|---|---|---|---|---|---|---|---|---|
| CSF | 0.11±0.01 | 1.87±0.22 | 1.74±0.22 | 2.10±0.23 | 0.31±0.02 | 0.22±0.01 | 0.10±0.01 | 0.48±0.03 | 3.87±0.08 |
| WM | 0.43±0.03 | 0.75±0.03 | 0.57±0.04 | 1.12±0.02 | 0.86±0.02 | 0.38±0.01 | 0.79±0.07 | 2.63±0.23 | 5.93±0.05 |
| sWM | 0.20±0.01 | 0.76±0.02 | 0.68±0.02 | 0.91±0.03 | 0.44±0.04 | 0.21±0.02 | 0.47±0.01 | 1.55±0.05 | 6.44±0.07 |
| dcGM | 0.17±0.01 | 0.74±0.01 | 0.68±0.02 | 0.86±0.01 | 0.33±0.03 | 0.18±0.02 | 0.45±0.01 | 1.49±0.04 | 6.53±0.02 |
| mcGM | 0.15±0.01 | 0.74±0.01 | 0.68±0.01 | 0.87±0.01 | 0.27±0.01 | 0.15±0.01 | 0.41±0.01 | 1.42±0.03 | 6.44±0.02 |
| scGM | 0.13±0.01 | 0.85±0.04 | 0.80±0.04 | 0.97±0.03 | 0.28±0.01 | 0.18±0.01 | 0.37±0.01 | 1.28±0.04 | 6.14±0.08 |
| THA | 0.27±0.04 | 0.83±0.11 | 0.71±0.11 | 1.08±0.10 | 0.66±0.05 | 0.34±0.04 | 0.57±0.09 | 1.80±0.26 | 6.19±0.21 |
| CAU | 0.17±0.02 | 0.78±0.04 | 0.71±0.04 | 0.94±0.04 | 0.37±0.03 | 0.22±0.03 | 0.46±0.02 | 1.50±0.05 | 6.44±0.09 |
| PUT | 0.19±0.02 | 0.75±0.06 | 0.67±0.06 | 0.91±0.07 | 0.45±0.04 | 0.25±0.03 | 0.54±0.04 | 1.67±0.10 | 6.61±0.18 |
| NA | 0.20±0.03 | 0.87±0.05 | 0.76±0.07 | 1.06±0.05 | 0.41±0.03 | 0.21±0.03 | 0.40±0.03 | 1.38±0.10 | 5.97±0.11 |
| GP | 0.26±0.04 | 0.75±0.08 | 0.64±0.08 | 0.96±0.07 | 0.69±0.04 | 0.41±0.04 | 0.86±0.12 | 2.26±0.27 | 7.15±0.29 |
| HIP | 0.18±0.02 | 0.84±0.03 | 0.76±0.03 | 1.01±0.03 | 0.36±0.04 | 0.20±0.01 | 0.39±0.02 | 1.34±0.07 | 6.07±0.07 |
| AMY | 0.20±0.02 | 0.78±0.02 | 0.70±0.01 | 0.97±0.05 | 0.38±0.05 | 0.17±0.01 | 0.41±0.00 | 1.42±0.01 | 6.12±0.16 |

MAP-derived maps showed similar overall tissue contrast across the five participants (**Figure 6**). **Table 2** reports group means and standard deviations of participant-level ROI medians in 13 tissue or anatomical ROIs. Individual ROI medians and interquartile ranges are described in the **Supporting Information 3**. Cross-participant similarity is descriptive and does not establish scan–rescan reproducibility.

**Figure 6:**
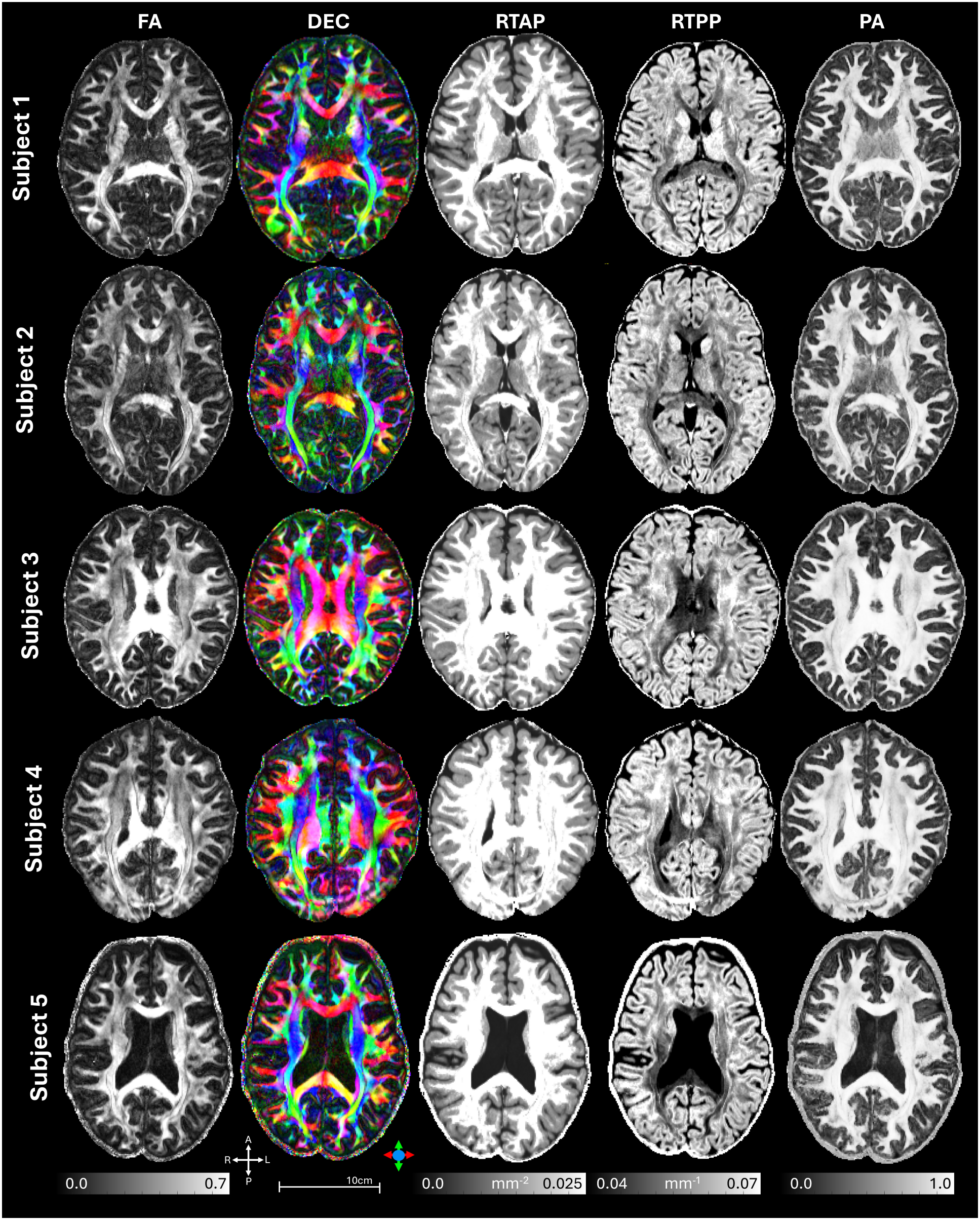
Consistency of quantitative microstructural MAP-MRI parameters acquired with 900-*µm* isotropic resolution during 26-minute scans in five healthy volunteers.

**Table 3:**
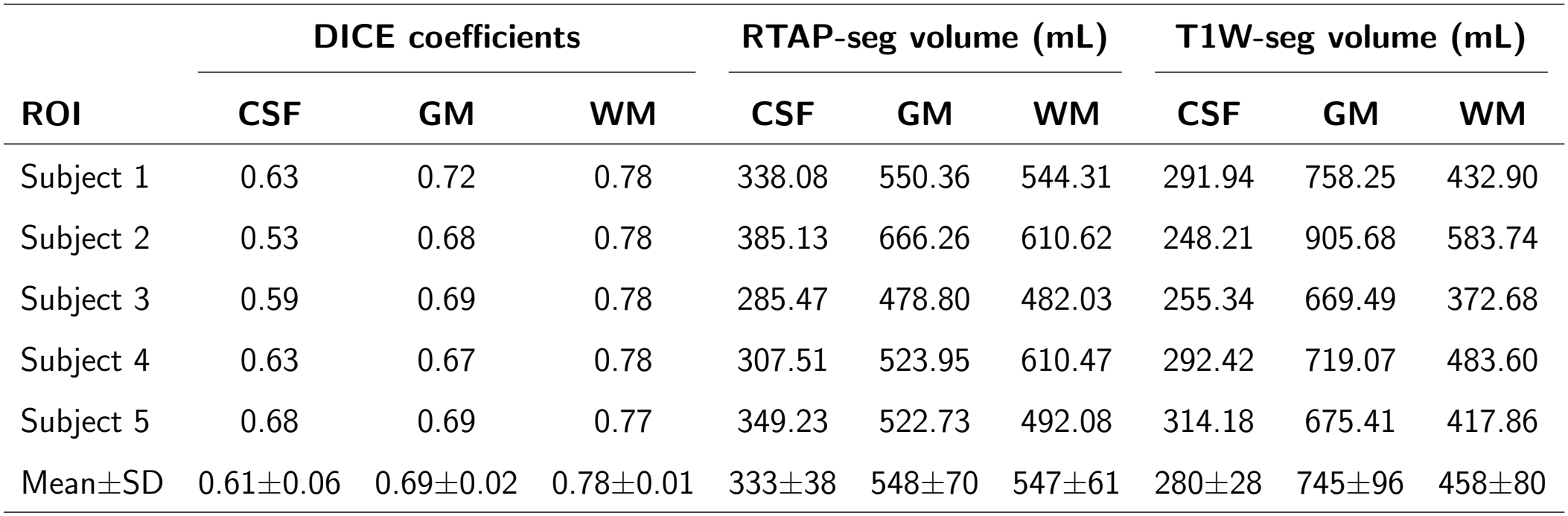
Quantitative comparison of RTAP and T1W-based segmentations in five healthy volunteers.

|  | **DICE coefficients** |  |  | **RTAP-seg volume (mL)** |  |  | **T1W-seg volume (mL)** |  |  |
| **ROI** | **CSF** | **GM** | **WM** | **CSF** | **GM** | **WM** | **CSF** | **GM** | **WM** |
|---|---|---|---|---|---|---|---|---|---|
| Subject 1 | 0.63 | 0.72 | 0.78 | 338.08 | 550.36 | 544.31 | 291.94 | 758.25 | 432.90 |
| Subject 2 | 0.53 | 0.68 | 0.78 | 385.13 | 666.26 | 610.62 | 248.21 | 905.68 | 583.74 |
| Subject 3 | 0.59 | 0.69 | 0.78 | 285.47 | 478.80 | 482.03 | 255.34 | 669.49 | 372.68 |
| Subject 4 | 0.63 | 0.67 | 0.78 | 307.51 | 523.95 | 610.47 | 292.42 | 719.07 | 483.60 |
| Subject 5 | 0.68 | 0.69 | 0.77 | 349.23 | 522.73 | 492.08 | 314.18 | 675.41 | 417.86 |
| Mean±SD | 0.61±0.06 | 0.69±0.02 | 0.78±0.01 | 333±38 | 548±70 | 547±61 | 280±28 | 745±96 | 458±80 |

### 3.2 Improved MAP-MRI Visualization at Submillimeter Resolution

**Figure 7** shows a comparison between MAP-MRI data at 0.9mm and 1.8mm resolution in a representative subject. Similar figures from all study participants are included in **Supporting Information 4**.

**Figure 7:**
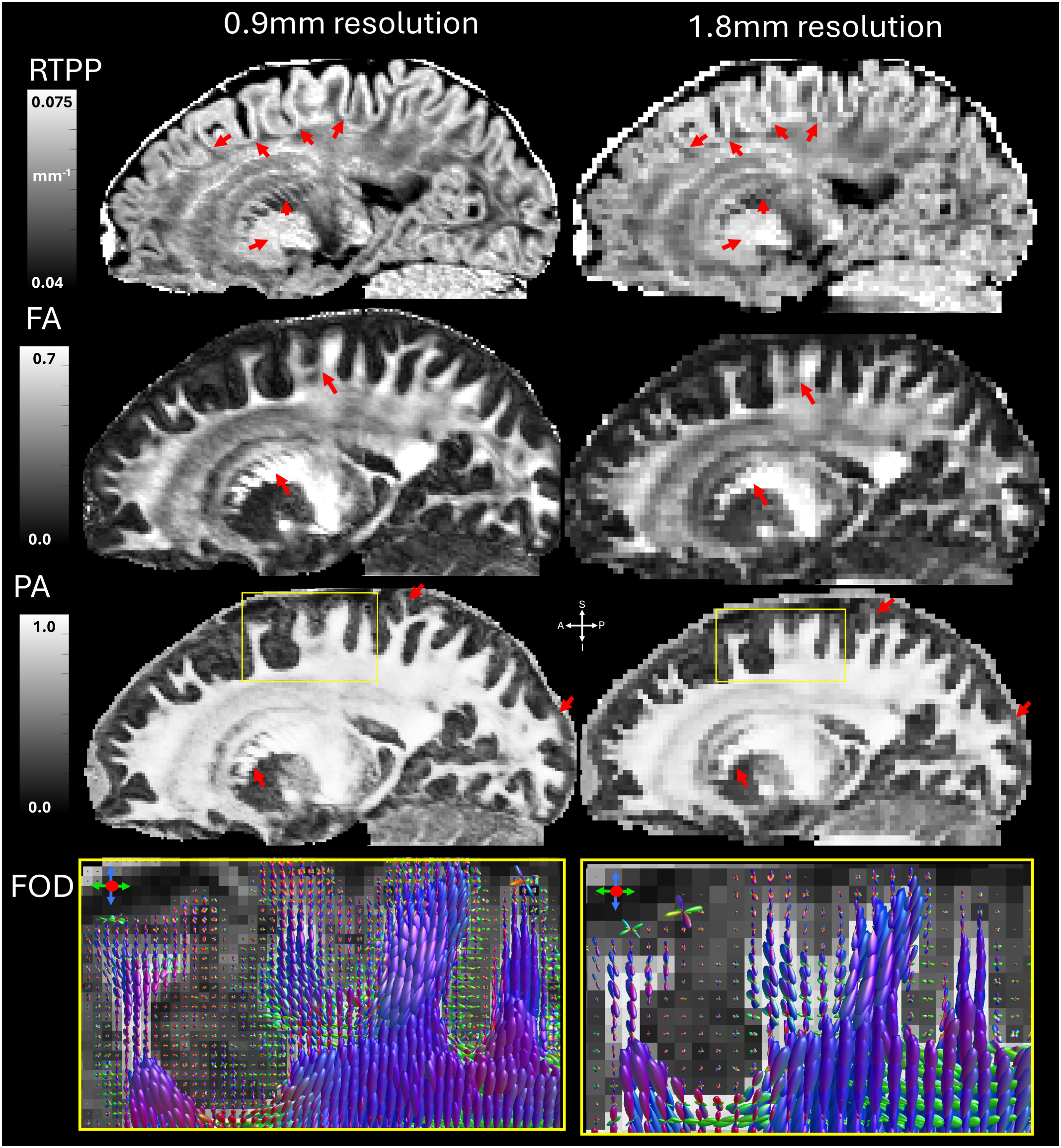
High-resolution MAP-derived microstructural parameters show improved visualization of the GM/WM boundary (PA), cortical ribbon (RTPP), and subcortical structures (RTPP, PA, FA) in a representative subject. See **Supporting Information 4** for examples from each subject.

The combination of high spatial resolution (0.9mm) and high-b-value diffusion MRI (using MAP-MRI) enables *in vivo* visualization of fine anatomical structures, such as subcortical brain structures, the gray/white matter boundary, discontinuities in laminar components along the cortical ribbon, and cortical anisotropy using FODs **Figure 7**. Improved visualization was observed in all five study participants **Supporting Information 4**. The 0.9mm resolution scan acquired in 25 minutes 35 seconds was achieved by synergistically integrating the high SNR on the NexGen 7T with high-performance Impulse gradients to enable accelerated single-shot whole-brain acquisition of high-quality DWIs with large b-values (*b_max_* = 3000*s/mm*^2^).

### 3.3 Tissue Segmentation in Native Diffusion Space

RTAP contrast supported CSF, GM, and WM classification in native diffusion space, i.e., the corrected diffusion grid (**Figure 8**). Compared with the registered *T*_1_-weighted comparator, mean Dice overlap was 0.61 for CSF, 0.69 for GM, and 0.78 for WM (**Table 3**). These values quantify agreement between contrast-based classifications, not segmentation accuracy against ground truth.

**Figure 8:**
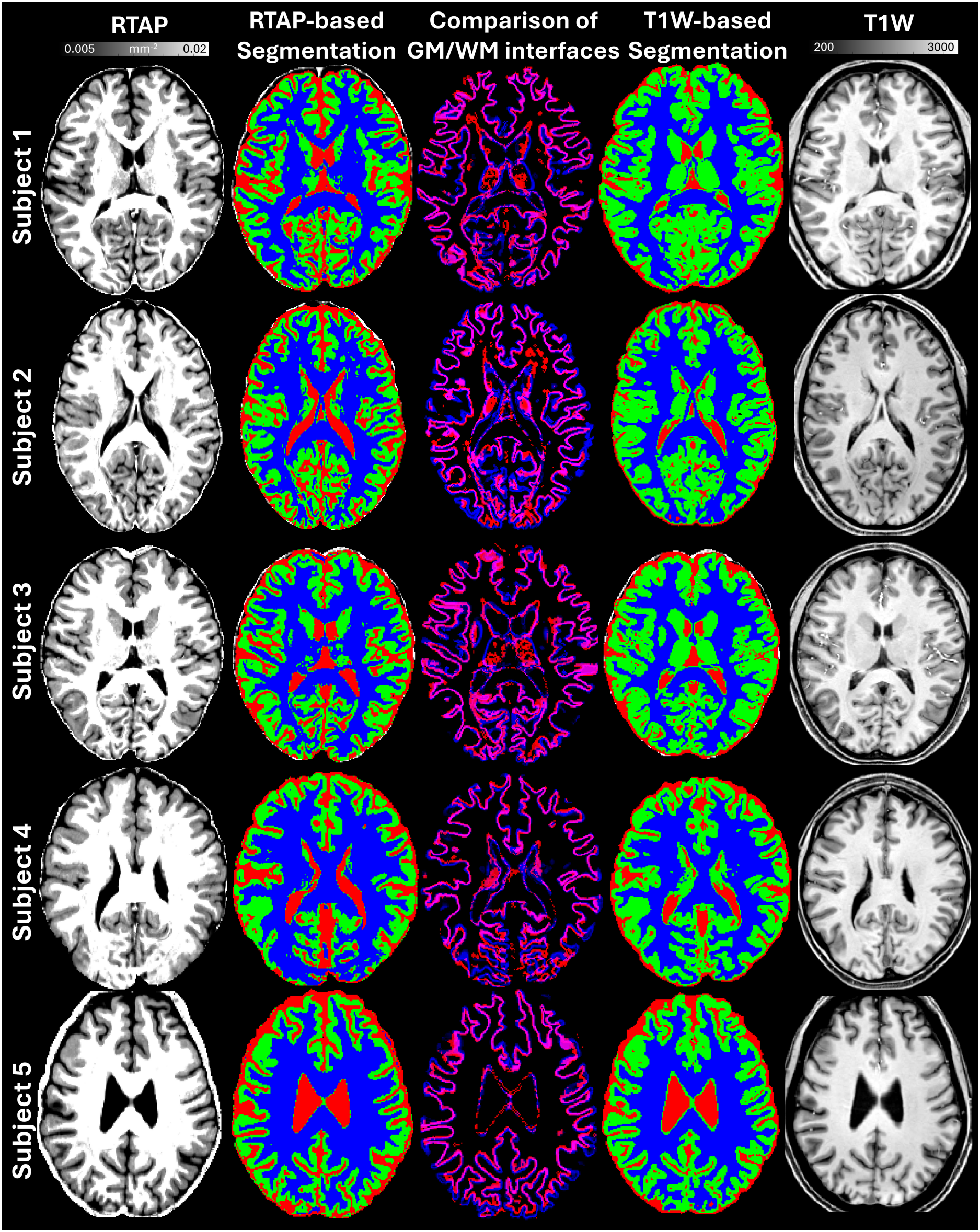
Comparison of RTAP- and *T*_1_-weighted tissue segmentations in all five participants. Tissue maps show CSF in red, GM in green, and WM in blue. In the interface overlays, red denotes the RTAP-derived GM–WM interface and blue denotes the *T*_1_-weighted image-derived interface.

RTAP-based tissue maps share the grid of the diffusion-derived parameters and avoid the additional step of transferring *T*_1_-derived tissue labels for tissue classification. They remain subject to diffusion preprocessing, partial-volume effects, and classification error. Anatomical subcortical ROIs and cortical parcels in the present study still depended on registered FreeSurfer labels.

Compared with the *T*_1_-weighted segmentations, the RTAP-based segmentations yielded larger CSF and WM volumes and smaller GM volumes in all five participants (**Table 3**). These differences may reflect the distinct biophysical contrast mechanisms underlying RTAP and *T*_1_-weighted images, as well as the effects of resampling the *T*_1_-weighted segmentation onto the diffusion grid.

The GM–WM interface masks generated from the respective five-tissue-type images using MRtrix3 (5tt2gmwmi) (Smith et al., 2012) similar overall anatomical contours on visual inspection in all five participants, with local differences (**Figure 8**).

### 3.4 Cortical Laminar Patterns

In cortical gray matter, RTPP and DEC maps provided the clearest visualization of laminar organization (**Figure 9**). Although the current spatial resolution does not permit direct imaging of individual cortical layers, zoomed views of the 900-*µ*m isotropic RTPP images revealed systematic signal variations across cortical depth spanning approximately 3-4 voxels across the cortical ribbon.

**Figure 9:**
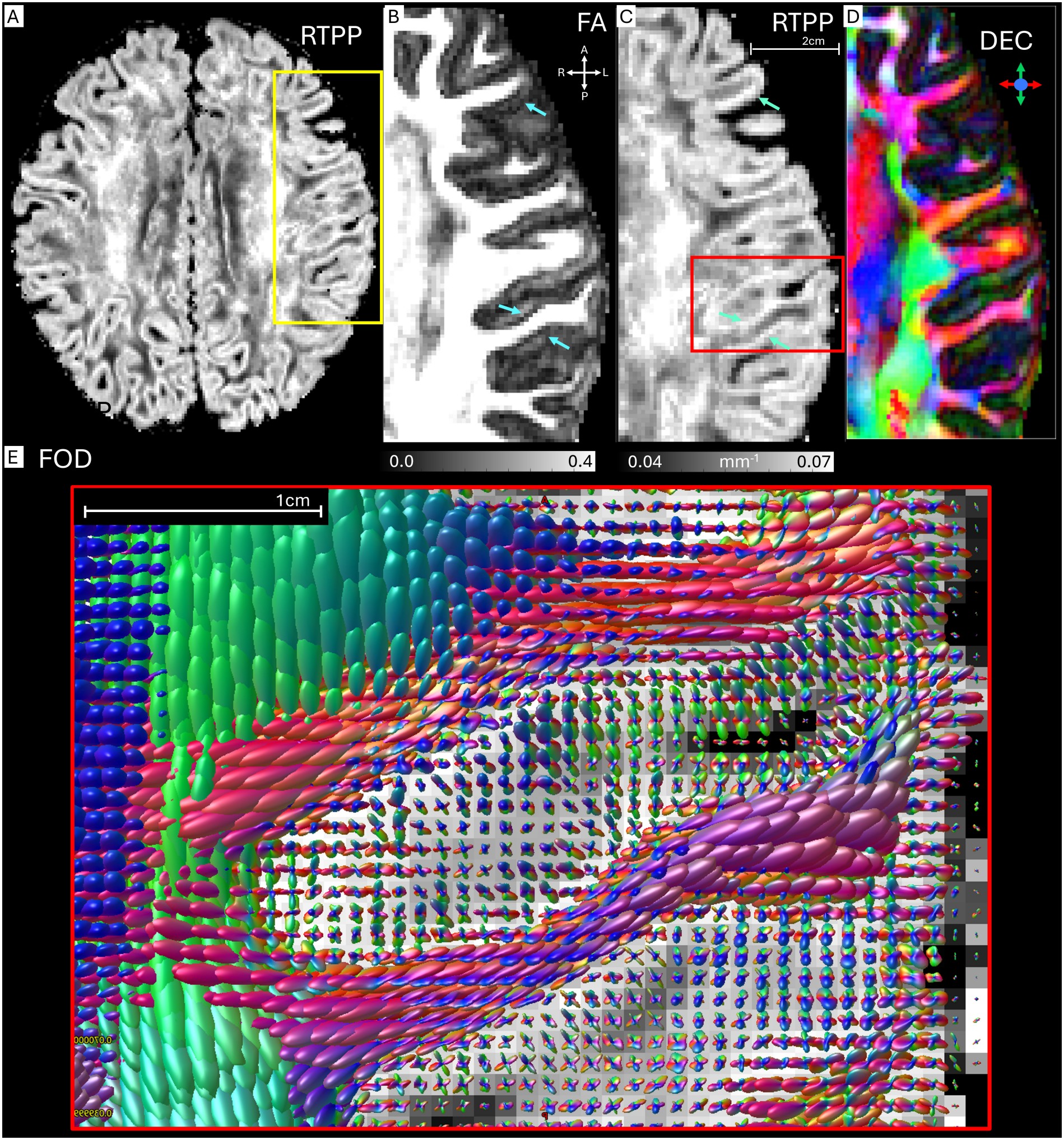
Cortical depth-dependent contrast and fiber orientation at 900 *µ*m isotropic resolution. Representative axial return-to-plane probability (RTPP) and direction-encoded color (DEC) maps (top row) show a band of higher RTPP in the deeper portion of the cortical ribbon (red arrows) and a band of higher DEC intensity at intermediate cortical depths (light blue arrows). In the regions shown, MAP-MRI-derived fiber orientation distributions (FODs) overlaid on the RTPP map show both approximately radial and tangential orientations in the deeper portion of the ribbon and predominantly radial orientations at intermediate depths, relative to the local cortical surface. Individual histological layers cannot be resolved with these data.

A prominent band of elevated RTPP was consistently observed in the deeper portion of the cortical ribbon across multiple regions in all five participants (**Figures 9–11**). In selected regions, this band coincided with lower DEC/FA intensity than in adjacent WM and at intermediate cortical depths. We refer to this feature as a deep cortical band, as the spatial resolution does not permit identification of individual histological layers.

**Figure 10:**
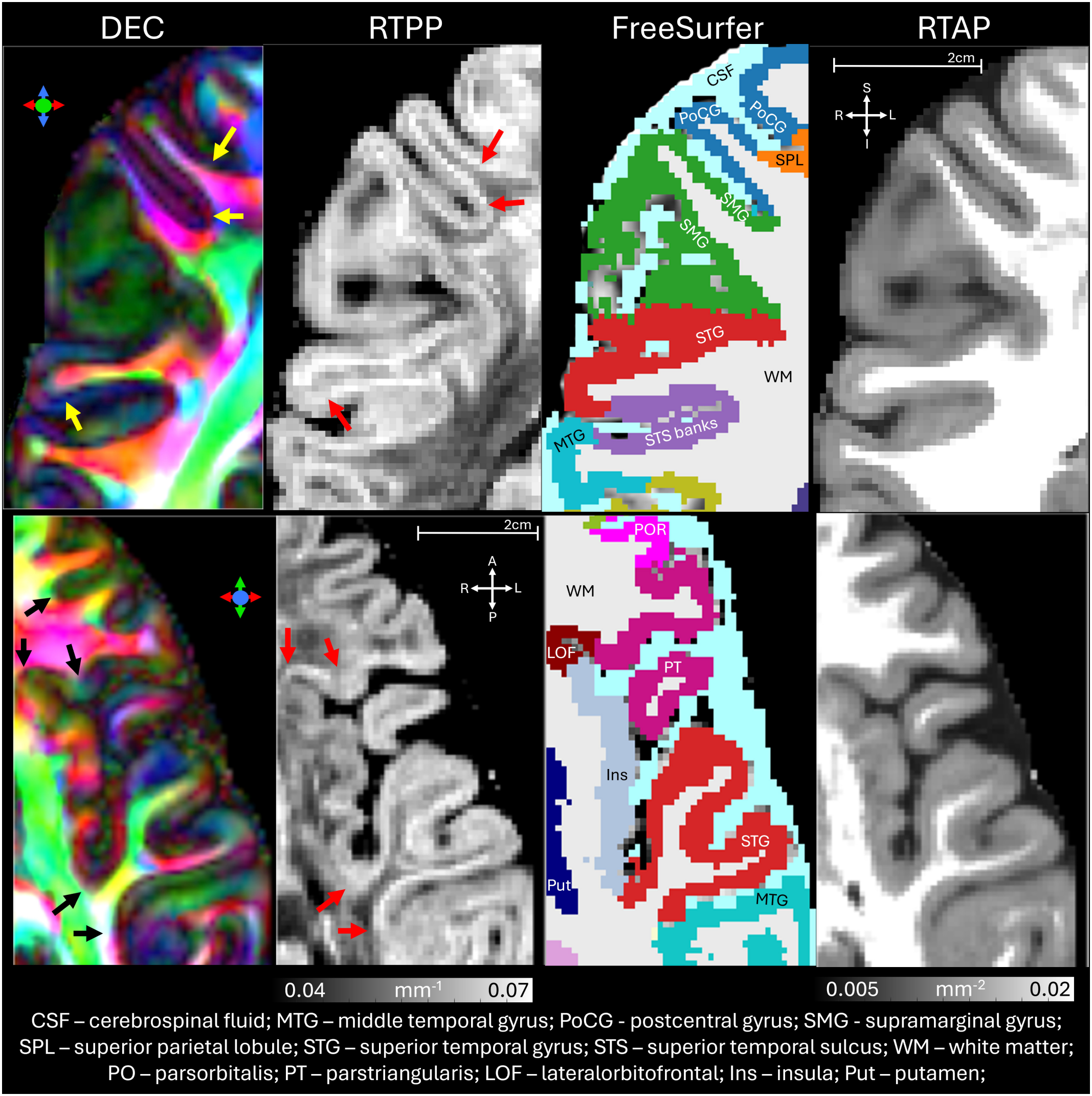
Coronal (top) and axial (bottom) views of DTI and MAP microstructural parameters acquired with 900-*µ*m isotropic resolution in a healthy volunteer enable good visualization and characterization of transition regions between cortical laminar patterns. Selected cortical-depth transitions (arrows) show preliminary visual correspondence with FreeSurfer macroanatomical parcel boundaries (Fischl, 2012); cytoarchitectonic boundary accuracy and atlas-free parcellation were not tested.

**Figure 11:**
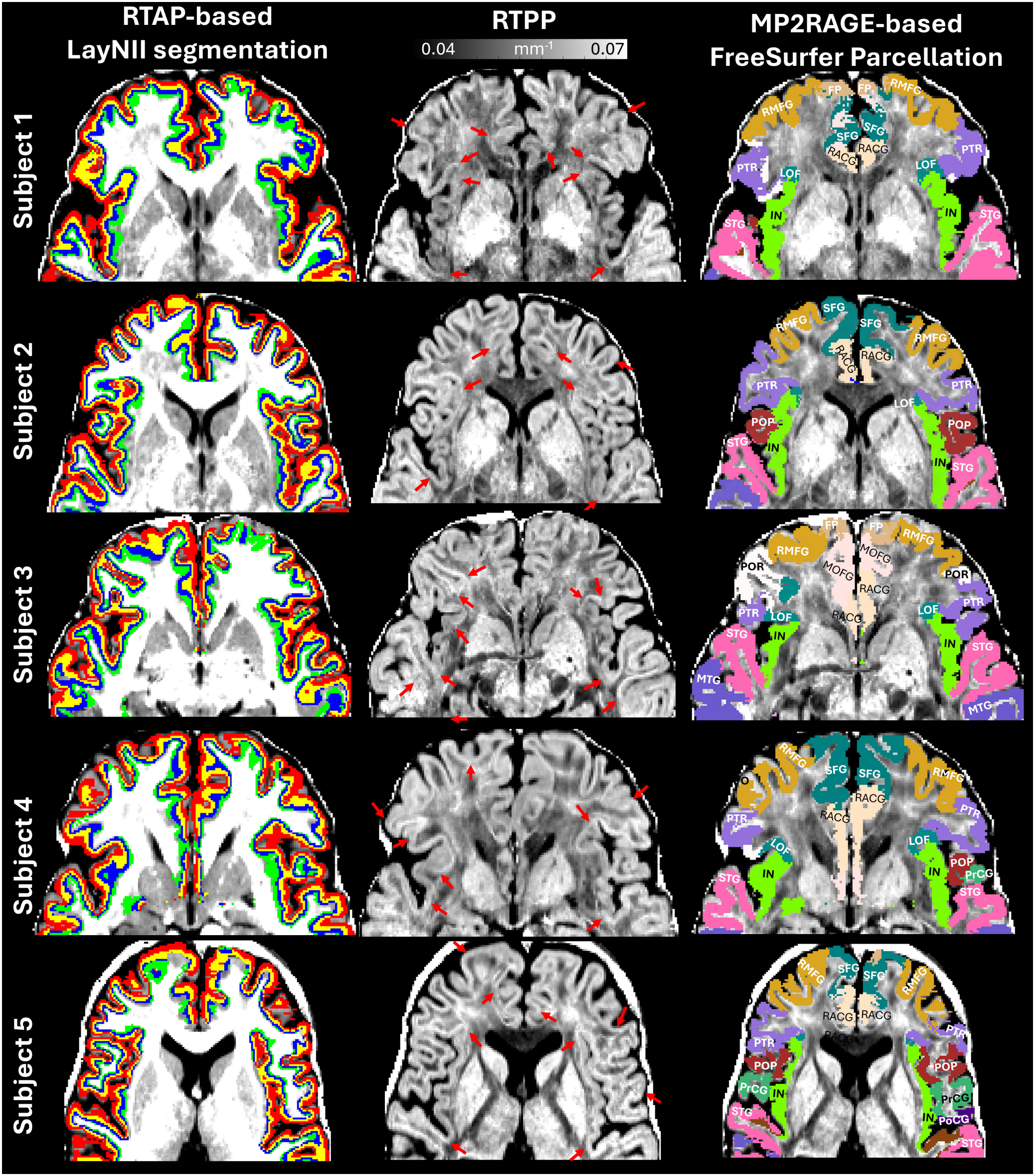
Examples of RTPP cortical-depth transitions (red arrows) in all five participants, shown alongside registered FreeSurfer macroanatomical parcels. Correspondence was assessed qualitatively; cytoarchitectonic boundary accuracy was not measured.

CSD FODs estimated from MAP-synthesized signals showed mixtures of approximately radial and tangential orientations in selected deep cortical regions and predominantly radial orientations at intermediate depths (**Figure 9**). These patterns are compatible with the intermingling of differently oriented neurites in deep cortex and more columnar organization at intermediate depths. The orientations are described qualitatively relative to local cortical geometry; the FODs do not distinguish contributions from specific dendritic or axonal populations.

The isotropic 900-*µ*m acquisition allowed cortical-depth patterns to be followed continuously in three dimensions. RTPP and DEC features extended across adjacent slices and were visible in axial, sagittal, and coronal reformats (**Figure 10**). Despite potential partial-volume effects, the continuity and conspicuity of the deep cortical RTPP band supported visualization of depth-dependent tissue organization along the cortical ribbon.

### 3.5 Transition Regions Between Cortical Laminar Patterns

RTPP images showed abrupt local onsets and terminations of the deep cortical band at discrete locations along the cortical ribbon (**Figure 10**). Similar regional transitions were observed across imaging planes and in all five participants despite differences in cortical folding patterns (**Figure 11**).

Selected transitions showed preliminary visual correspondence with FreeSurfer macroanatomical parcel boundaries. Transitions near the borders of the superior parietal, postcentral, supramarginal, superior temporal, and lateral orbitofrontal parcels were visible directly on RTPP maps (**Figure 10**, arrows). In some regions, FA maps provided complementary contrast where RTPP transitions were less pronounced.

**Figure 11** illustrates the consistency of the regional RTPP patterns across all five participants. **Figure 12** quantifies cortical-depth variation in RTPP and RTAP, showing group means and standard deviations of participant-level medians within compartments defined by intersecting LayNii depth labels with FreeSurfer parcels **Figure 11**. RTPP varied across cortical parcels and across depths within parcels, providing a quantitative counterpart to the observed regional contrasts. The relatively small between-participant standard deviations indicated similar regional parameter values within this cohort. Corresponding plots for the remaining DTI and MAP parameters are included in **Supporting Information 5**. Partial-volume effects, depth-compartment construction, label registration, and interindividual differences in cortical folding may affect the observed variation.

**Figure 12:**
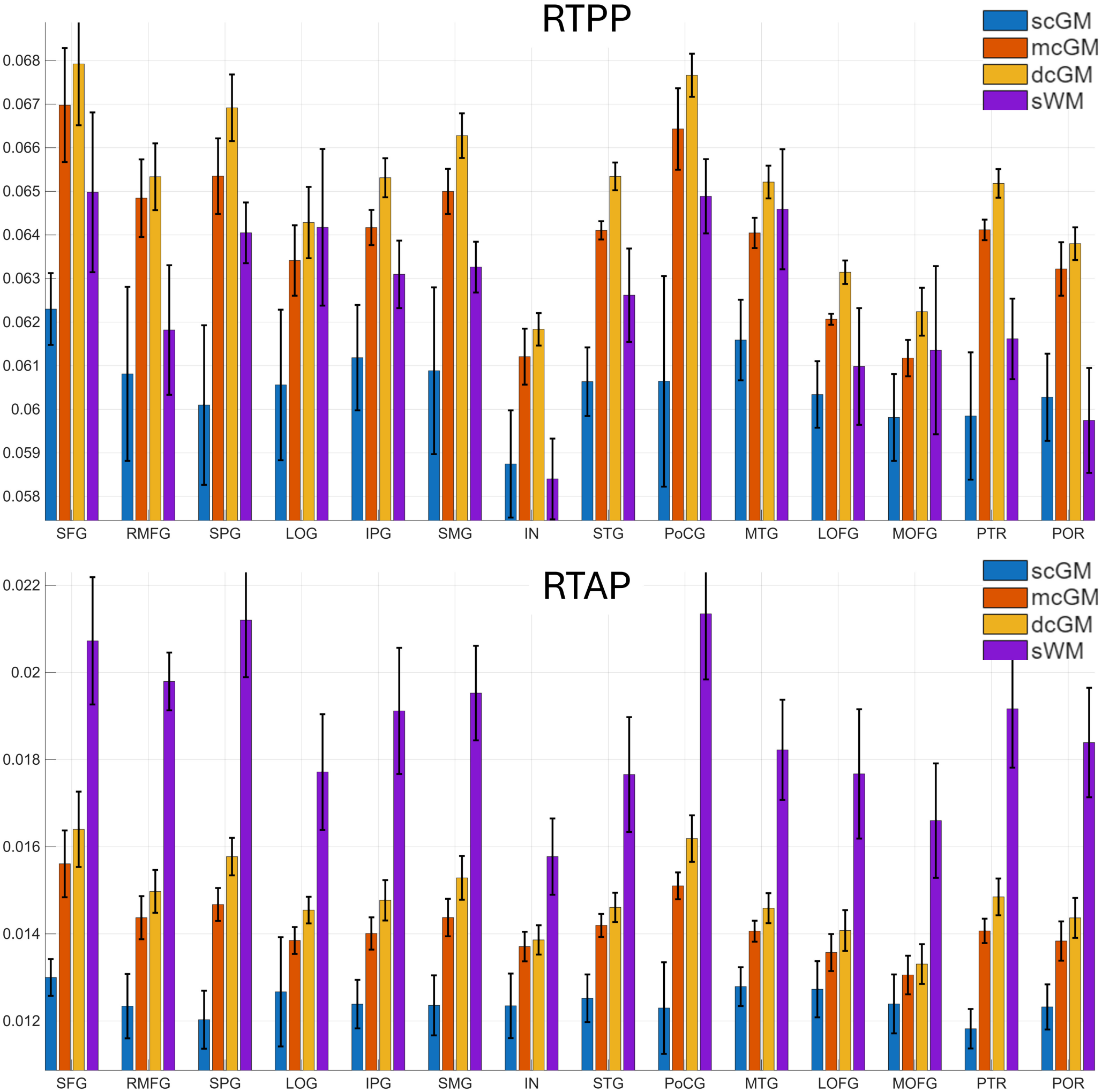
Cortical depth dependence of RTPP and RTAP quantified using bar charts in several cortical areas of healthy volunteers. The group (N=5) statistics summarise the means (bar heights) and standard deviations (error bars) of MAP parameter median values computed in ROIs defined by the intersections of the Freesurfer and Laynii-based segmentations for each subject (Figure 11). Similar figures for other MAP parameters are included in **Supporting Information 5**.

These findings motivate further investigation of microstructure-informed cortical segmentation, including the feasibility of atlas-free parcellation and validation of cytoarchitectonic boundary detection in individual human subjects (Pas et al., 2024).

### 3.6 Cortical Diffusion Anisotropy and Cytoarchitectonic Variation

At 900 *µ*m isotropic resolution, MAP-derived FODs revealed cortical diffusion organization and regional microstructural variation (**Figures 9 and 13**) that were less apparent in the downsampled data (**Figure 7**). Beyond the depth-dependent patterns described above, neighboring cortical territories exhibited marked differences in FOD amplitude, shape, and dominant orientation, potentially reflecting regional differences in tissue architecture.

**Figure 13:**
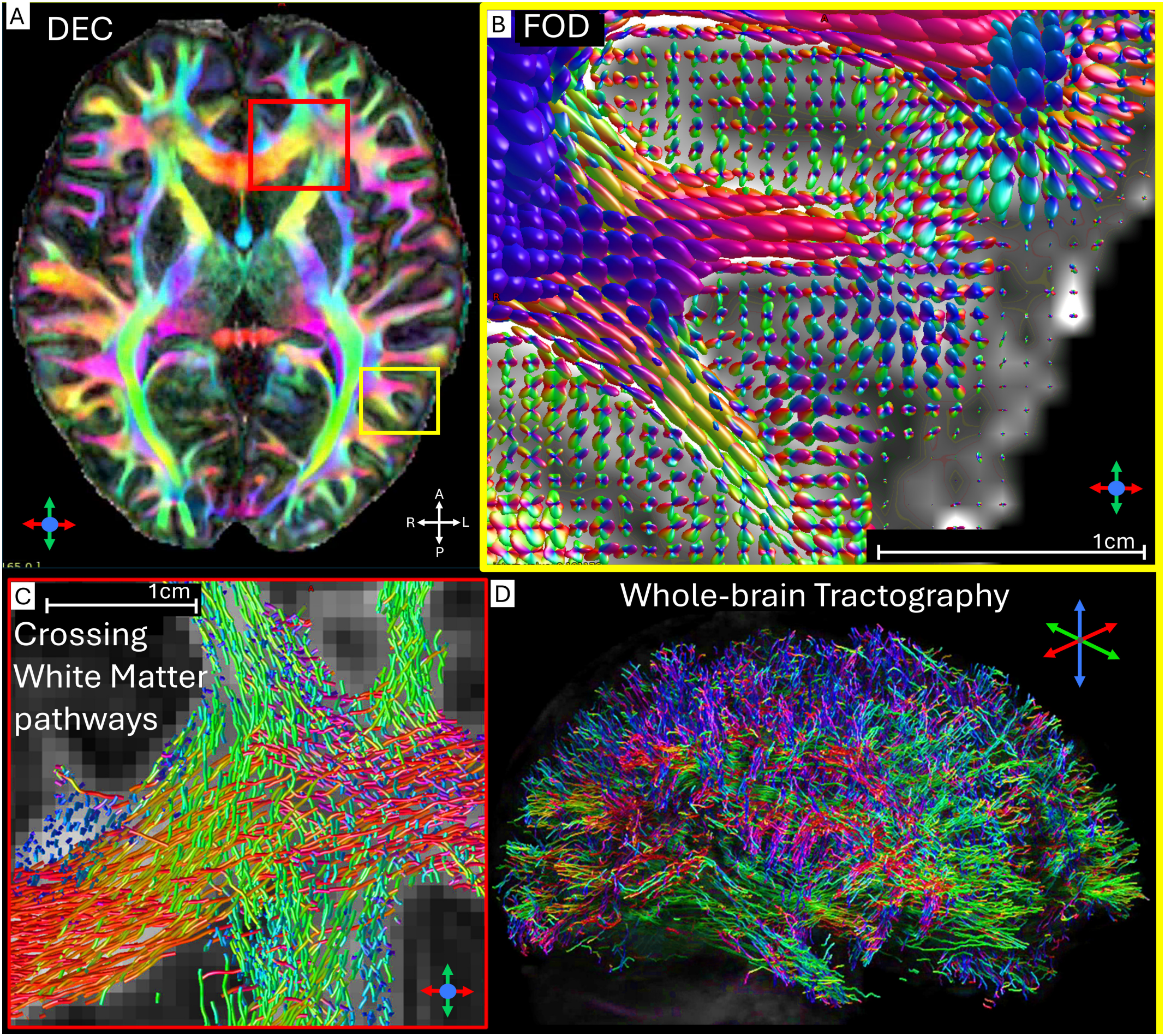
Fiber orientation distribution (FOD) functions in the live human brain (top row images) and anatomically constrained probabilistic fiber tractography (bottom image) derived from an *in vivo* MAP-MRI scan with 900-*µ*m isotropic spatial resolution acquired in 26 minutes.

Potential contributors to these differences include regional variations in cell density, dendritic arborization, axonal organization, and myeloarchitecture, although their individual contributions cannot be distinguished from the FODs. Previous studies have used cortical diffusion orientation features, including clustering of FOD spherical harmonic coefficients, to distinguish cortical areas (Bastiani et al., 2016; Nagy et al., 2013) and depth-dependent organization (J. Zhang et al., 2022). However, FOD orientations expressed in the image reference frame also reflect local cortical folding, potentially confounding areal discrimination (Cottaar et al., 2018; Kleinnijenhuis et al., 2015; Schilling et al., 2018). This sensitivity to cortical geometry complicates efforts to distinguish intrinsic microstructural variation from differences associated with macroscopic gyral and sulcal anatomy, which also guides conventional atlas-based parcellation.

MAP-derived scalar parameters instead characterize propagator shape without encoding its orientation in the image reference frame. They therefore facilitate comparisons across regions with different cortical orientations, although curvature-related changes in intravoxel orientation dispersion and partial volume can still influence their values. Accordingly, our analysis of regional cortical transitions focused on MAP-derived scalar contrasts rather than FOD orientations. The preliminary correspondence between RTPP transitions and FreeSurfer macroanatomical parcel boundaries (**Figures 10 and 11**) motivates further evaluation of these contrasts for subject-specific cortical delineation (Pas et al., 2024), including independent validation of their cytoarchitectonic correspondence.

### 3.7 High-resolution Whole-Brain Tractography

The high-resolution MAP-MRI dataset also enabled detailed visualization of complex white matter fiber configurations. In regions of crossing pathways, including the centrum semiovale, distinct fiber populations oriented along anterior-posterior, left-right, and superior-inferior axes were clearly resolved in the FOD maps (**Figure 13**), demonstrating the angular resolving capability of MAP-derived constrained spherical deconvolution at mesoscopic resolution.

FODs estimated from MAP-synthesized signals supported exploratory ACT tractography (**Figure 13**), yielding visually plausible trajectories consistent with major white matter pathways. Native-space MAP-based tissue segmentation provides tissue boundaries on the same grid as the FODs, avoiding the transfer of structural-image-derived boundaries for streamline seeding near the gray–white matter interface. This spatial correspondence may improve structural connectome analysis and future exploration of depth-dependent seeding. Anatomical accuracy and improvements in seeding or connectivity estimates were not quantified here and remain topics for future investigation.

## 4 Discussion

This study demonstrates the feasibility of *in vivo* 900 *µ*m isotropic in vivo MAP-MRI with *b*_max_ = 3000 s*/*mm^2^ in approximately 26 minutes on the specialized NexGen 7T platform. The data provided consistent cortical-depth and regional contrasts, supported tissue classification in native diffusion space, and enabled exploratory tractography. Retrospective downsampling illustrated the loss of fine anatomical contrast with spatial averaging (i.e., lower resolution). These findings support further investigation to establish reproducibility, cytoarchitectonic specificity, and clinical utility.

### 4.1 Technical considerations and sources of blurring

Achieving mesoscopic-resolution diffusion MRI *in vivo* requires controlling multiple sources of image blurring, including *T*_2_^∗^ decay during the EPI readout, inaccuracies in the co-registration of highly diffusion-weighted images, and subject and physiological motion (D. A. Feinberg & Mark, 1987). At submillimeter voxel sizes, these factors can substantially degrade effective spatial resolution, even when nominal voxel dimensions and SNR are adequate.

To limit *T*_2_^∗^-related blurring, the protocol used GRAPPA acceleration of 3, partial Fourier encoding of 0.75, and a high readout bandwidth enabled by the gradient system. These choices balance readout duration and signal quality. Although higher bandwidth reduces SNR, this penalty was partially offset by shorter TE and the intrinsically higher sensitivity available at 7T.

A second challenge is distortion correction and alignment of strongly diffusion-weighted images, which provide limited anatomical contrast, particularly in cortical gray matter. The signal quality afforded by the NexGen 7T system and high-performance gradients supported correction and alignment of DWIs acquired with *b*-values up to 3000 s*/*mm^2^, with satisfactory spatial correspondence on visual inspection. Single-shot acquisition further limited motion-related inconsistencies by avoiding the combination of k-space data across multiple excitations to reconstruct each volume.

These considerations emphasize that effective spatial resolution depends on controlling readout-, motion-, and registration-related blurring, even when signal quality is high (**Figure 2**). Although the present study did not measure the effective point-spread function or quantify the relative contributions of these effects, their mitigation remains essential for preserving fine anatomical contrast in submillimeter diffusion MRI.

### 4.2 Native-space tissue segmentation

RTAP provided GM/WM contrast resembling that of *T*_1_-weighted imaging and supported tissue classification on the corrected diffusion grid, despite its distinct biophysical origin. Dice overlap and tissue-volume differences demonstrated partial agreement with the registered structural-image-based classification, indicating that the two contrasts provide related but not interchangeable tissue delineations.

Deriving tissue maps directly from RTAP avoids transferring structural-image-derived labels for tissue classification and preserves spatial correspondence with diffusion parameters. This approach may facilitate tractography and quantitative assessment of tissue interfaces, including those affected by gliosis and reactive astrogliosis following traumatic or blast-related injury (Shively et al., 2016), peritumoral infiltration, and developmental malformations. Quantitative interface-distance measurements, evaluation in thin cortex and susceptibility-affected regions, and independent anatomical validation will help establish its reliability for these applications.

Conventional *T*_1_- and *T*_2_-weighted image intensities depend on proton density, relaxation weighting, and transmit and receive field profiles. In contrast, RTAP characterizes the diffusion propagator relative to the baseline signal, reducing dependence on multiplicative intensity variations shared across the diffusion-weighted and baseline images. This normalization emphasizes diffusion-dependent tissue contrast but does not eliminate relaxation-dependent compartmental weighting or all effects of *B*_1_ inhomogeneity (Avram, 2011; Avram et al., 2010). These properties motivate further evaluation of the spatial uniformity and reproducibility of RTAP-based segmentation, particularly at ultra-high field strengths.

More broadly, MAP-MRI provides complementary tissue contrast and quantitative microstructural descriptors on a common diffusion grid, preserving direct spatial correspondence between tissue classifications, microstructural parameters, and tractography inputs. The present results support further development of integrated segmentation and connectivity workflows.

### 4.3 Potential for microstructure-informed parcellation

A distinctive finding of this study was the visualization of depth-dependent cortical contrast that is largely obscured at conventional clinical dMRI resolutions (**Figure 7, Supporting Information 3**). A prominent hyperintense RTPP band was consistently observed in deep cortex across multiple regions and all five participants, despite interindividual differences in cortical folding. Regional depth-compartment summaries further demonstrated relatively small between-participant variability in RTPP, supporting the consistency of these contrasts within this cohort.

Because MAP-MRI characterizes the diffusion propagator, these depth-dependent patterns reflect variations in tissue organization probed through water mobility. They therefore provide information complementary to other mesoscopic MRI contrasts available at ultra-high field, including susceptibility-weighted imaging (Duyn et al., 2007), quantitative *T*_2_^∗^ mapping (Boulant et al., 2024; Gulban et al., 2026), and layer fMRI (L. Huber et al., 2021), which emphasize susceptibility sources such as myelin and iron or depth-dependent hemodynamic responses.

These in vivo observations invite comparison with previous ex vivo MAP-MRI findings in fixed primate brain (Avram, Saleem, Komlosh, et al., 2022; Pas et al., 2024). Although the regional and depth-dependent contrasts suggest related sensitivity to tissue architecture, differences in species, fixation, acquisition conditions, and spatial resolution preclude direct assignment to histological structures. At 900 *µ*m isotropic resolution, individual cortical layers remain unresolved.

Selected RTPP transitions showed preliminary visual correspondence with FreeSurfer macroanatomical parcels. FreeSurfer processing, based on the subject’s *T*_1_-weighted image lacking subcortical contrast, provides a folding-informed anatomical reference rather than a cytoarchitectonic ground truth. RTPP, on the other hand, reflects intrinsic cortical diffusion contrast sensitive to the subject-specific local tissue organization. The correspondence observed here motivates a microstructure-informed approach to subject-specific cortical parcellation, building on atlas-free MAP-MRI-based cytoarchitectonic segmentation demonstrated in postmortem macaque brain (Pas et al., 2024). Establishing the cytoarchitectonic correspondence of these transitions in living humans remains an important next step.

### 4.4 High-resolution fiber tractography

CSD of MAP-synthesized signals enabled visualization of crossing white matter orientations and illustrative anatomically constrained tractography using RTAP-based tissue segmentation in native diffusion space. Integrating orientation information and tissue boundaries on a common diffusion grid provides a framework for combining local microstructural characterization with structural connectivity analysis. Submillimeter sampling may be particularly valuable for investigating superficial association fibers, gyral-crown anatomy, and streamline termination near cortical interfaces (Gulban et al., 2018; Leuze et al., 2014; Li et al., 2025; Song et al., 2014). Dedicated studies of these features will help establish how the increased spatial resolution translates into improved anatomical delineation and connectivity estimates.

### 4.5 Limitations and future directions

This initial feasibility study included five healthy young adults. Although regional contrasts were consistent across participants, the reported parameter values remain preliminary. Larger and more diverse cohorts, together with repeat acquisitions, will be needed to characterize measurement reproducibility and variation across age groups and neurological conditions (Avram et al., 2019). Within large anatomical ROIs, substantial variation in MAP parameters suggests that regional summaries may obscure finer microstructural heterogeneity. Conversely, measurements in smaller cortical compartments are more sensitive to partial-volume effects and the accuracy of segmentation and registration. Refining subject-specific ROI definitions will therefore be important for relating these contrasts to regional brain organization.

Although 900 *µ*m isotropic imaging revealed depth-dependent cortical contrast, it does not resolve individual histological layers. Establishing the anatomical origins of these patterns and their correspondence with cytoarchitectonic transitions will require complementary microstructural measurements and comparisons with histology. The retrospective downsampling analysis illustrates the loss of fine anatomical contrast with spatial averaging, but prospective comparisons will be useful for optimizing the trade-offs among spatial resolution, signal quality, and acquisition time. Cerebellar coverage and susceptibility-related distortion also limited quantitative assessment of this region. Finally, the protocol relied on a specialized 7T system with high-performance gradients (D. Feinberg et al., 2021; Foo et al., 2020; Huang et al., 2021), which currently restricts its availability and motivates adaptation to more widely accessible scanners.

Continued advances in acquisition and reconstruction may broaden access to mesoscopic MAP-MRI. Reduced-field-of-view approaches such as inner-volume or ZOOM-EPI (D. A. Feinberg et al., 1985; Wheeler-Kingshott et al., 2002), segmented multishot acquisitions (Avram et al., 2014; N.-k. Chen et al., 2013), AI-assisted reconstruction, and super-resolution methods (Avram, Magdoom, et al., 2022; Dong et al., 2025) offer potential routes to improving effective spatial resolution and acquisition efficiency on more widely available platforms. Beyond spatial resolution (Dong et al., 2025; Wang et al., 2021), advanced diffusion-encoding strategies (Aggarwal et al., 2012; Avram et al., 2021; Chakwizira et al., 2023) may provide additional sensitivity to tissue organization. Integrating propagator imaging with complementary model-free (Avram, Saleem, & Basser, 2022; Magdoom et al., 2023) and biophysical frameworks (Jelescu et al., 2022; Palombo et al., 2020; H. Zhang et al., 2012) could further connect mesoscopic anatomical contrast with underlying microstructure, supporting subject-specific brain mapping, connectivity analysis, and investigation of neurological disease.

## 5 Conclusions

This study demonstrates the feasibility of *in vivo* MAP-MRI at 900 *µ*m isotropic resolution in approximately 26 minutes using the NexGen 7T system with high-performance gradients. In five healthy adults, a single diffusion acquisition yielded complementary quantitative contrasts for characterizing cortical and subcortical anatomy, defining tissue compartments in native diffusion space, and exploring structural connectivity.

Depth-dependent RTPP and anisotropy patterns revealed regional variations in cortical organization, while selected RTPP transitions showed preliminary correspondence with macroanatomical parcel boundaries. These observations highlight the potential of diffusion propagator imaging to connect mesoscopic anatomical features with microstructural contrast and motivate further investigation of subject-specific, microstructure-informed cortical mapping.

More broadly, high-resolution MAP-MRI provides a common diffusion-space framework for integrating tissue segmentation, quantitative microstructural characterization, and tractography. Continued advances in acquisition, reconstruction, and biological interpretation may extend this approach to more widely available platforms and support its application to individual brain organization and microstructural alterations in neurological disease.

## Data and Code Availability

The software packages used in this study are freely available: TORTOISE for diffusion MRI registration and distortion correction (https://tortoise.nibib.nih.gov/); ANTs for image registration (https://stnava.github.io/ANTs/); FSL for tissue segmentation (https://fsl.fmrib.ox.ac.uk/fsl/fslwiki/FslInstallation); FreeSurfer for automated cortical parcellation (https://surfer.nmr.mgh.harvard.edu/fswiki/DownloadAndInstall); and MRtrix3 for diffusion MRI visualization and fiber tractography (https://www.mrtrix.org/download/).

Relevant shell commands for processing and analysis are provided in **Supporting Information 1**.

## Author Contributions

**Alexandru V. Avram**: Conceptualization, Data acquisition, Data curation, Formal analysis, Investigation, Methodology, Software, Supervision, Visualization, Writing -original draft, Writing - review & editing.

**An T. Vu**: Data acquisition, Data curation, Investigation, Methodology, Resources, Writing -review & editing.

**Magdoom Kulam**: Investigation, Methodology, Writing -review & editing.

**Alexander S. Beckett**: Data acquisition, Data curation, Methodology, Resources, Writing -review & editing.

**David Feinberg**: Conceptualization, Funding acquisition, Investigation, Project administration, Resources, Writing - review & editing.

**Peter J. Basser**: Conceptualization, Funding acquisition, Investigation, Project administration, Resources, Writing - review & editing.

## Acknowledgments

This work was supported by the Intramural Research Program (IRP) of the Eunice Kennedy Shriver National Institute of Child Health and Human Development (NICHD), within the National Institutes of Health (NIH) and the NIH BRAIN Initiative grants 5U24NS129949-02 and 1U01EB026996-01. The funding agencies had no role in the design of the study; collection, analysis, or interpretation of data; or preparation of the manuscript.

The contributions of the NIH author(s) are considered Works of the United States Government. The findings and conclusions presented in this paper are those of the author(s) and do not necessarily reflect the views of the NIH, the U.S. Department of Health and Human Services, the Uniformed Services University of the Health Sciences (USUHS), the Department of Defense (DoD), or any other US government agency or the Henry M. Jackson Foundation.

This study utilized the high-performance computational capabilities of the Biowulf Linux cluster at the National Institutes of Health, Bethesda, MD (http://biowulf.nih.gov).

## References

Aggarwal, M., Jones, M. V., Calabresi, P. A., Mori, S., & Zhang, J. (2012). Probing mouse brain microstructure using oscillating gradient diffusion MRI. Magnetic resonance in medicine, 67 (1), 98–109. 10.1002/mrm.22981

Andersson, J. L., Skare, S., & Ashburner, J. (2003). How to correct susceptibility distortions in spin-echo echo-planar images: Application to diffusion tensor imaging. Neuroimage, 20 (2), 870–888. 10.1016/S1053-8119(03)00336-7

Assaf, Y., & Basser, P. J. (2005). Composite hindered and restricted model of diffusion (CHARMED) MR imaging of the human brain. Neuroimage, 27 (1), 48–58. 10.1016/j.neuroimage.2005.03.042

Assaf, Y., Blumenfeld-Katzir, T., Yovel, Y., & Basser, P. J. (2008). AxCaliber: a method for measuring axon diameter distribution from diffusion MRI. Magnetic Resonance in Medicine, 59 (6), 1347– 1354. 10.1002/mrm.21577

Avants, B. B., Tustison, N., & Song, G. (2009). Advanced normalization tools (ANTS). Insight J, 2, 1–35. 10.54294/uvnhin

Avram, A. V., Hutchinson, E., & Basser, P. J. (2017). Higher-order statistics of 3D spin displacement probability distributions measured with MAP MRI. Proceedings of the 25th Annual Meeting of the ISMRM, 25, 3367. https://archive.ismrm.org/2017/3367.html

Avram, A. V., Magdoom, K. M., Sarlls, J. E., Freidlin, R. Z., & Basser, P. J. (2022). Super-resolution mean diffusivity spectroscopic MRI in the human brain. Proceedings of the 30th Annual Meeting of the ISMRM, *30*, 1152. https://archive.ismrm.org/2022/1152.html

Avram, A. V. (2011, May). *Diffusion tensor imaging of myelin water* [Ph.D. Dissertation]. Duke University. https://dukespace.lib.duke.edu/server/api/core/bitstreams/2a9f968e-637f-41e0-a769-778b6080a58b/content

Avram, A. V., Bernstein, A. S., Irfanoglu, M. O., Weinkauf, C. C., Cota, M., Gai, N., Simmons, A., Moses, A., Turtzo, L. C., Jikaria, N., Latour, L., Pham, D. L., Butman, J. A., & Basser, P. J. (2019). A framework for spatial normalization and voxelwise analysis of diffusion propagators in multiple MAP-MRI data sets. bioRxiv, 697284. 10.1101/697284

Avram, A. V., Guidon, A., & Song, A. W. (2010). Myelin water weighted diffusion tensor imaging. Neuroimage, 53 (1), 132–138. 10.1016/j.neuroimage.2010.06.019

Avram, A. V., Guidon, A., Truong, T.-K., Liu, C., & Song, A. W. (2014). Dynamic and inherent B0 correction for DTI using stimulated echo spiral imaging. Magnetic resonance in medicine, 71 (3), 1044–1053. 10.1002/mrm.24767

Avram, A. V., Saleem, K. S., & Basser, P. J. (2022). COnstrained Reference frame diffusion TEnsor Correlation Spectroscopic (CORTECS) MRI: A practical framework for high-resolution diffusion tensor distribution imaging. Frontiers in Neuroscience. 10.3389/fnins.2022.1054509

Avram, A. V., Saleem, K. S., Komlosh, M. E., Yen, C. C., Ye, F. Q., & Basser, P. J. (2022). High-resolution cortical MAP-MRI reveals areal borders and laminar substructures observed with histological staining. NeuroImage, 264, 119653. 10.1016/j.neuroimage.2022.119653

Avram, A. V., Sarlls, J. E., Barnett, A. S., Ö zarslan, E., Thomas, C., Irfanoglu, M. O., Hutchinson, E., Pierpaoli, C., & Basser, P. J. (2016). Clinical feasibility of using mean apparent propagator (MAP) MRI to characterize brain tissue microstructure. NeuroImage, 127, 422–434. 10.1016/j.neuroimage.2015.11.027

Avram, A. V., Sarlls, J. E., & Basser, P. J. (2021). Whole-Brain Imaging of Subvoxel T1-Diffusion Correlation Spectra in Human Subjects. Frontiers in Neuroscience, 15 (682). 10.3389/fnins.2021.671465

Avram, A. V., Sarlls, J. E., Hutchinson, E., & Basser, P. J. (2018). Efficient experimental designs for isotropic generalized diffusion tensor MRI (IGDTI). Magnetic Resonance in Medicine, 79 (1), 180– 194. 10.1002/mrm.26656

Balasubramanian, M., Mulkern, R. V., Neil, J. J., Maier, S. E., & Polimeni, J. R. (2021). Probing in vivo cortical myeloarchitecture in humans via line-scan diffusion acquisitions at 7 T with 250-500 micron radial resolution. Magnetic resonance in medicine, 85 (1), 390–403. 10.1002/mrm.28419

Basser, P. J., Mattiello, J., & LeBihan, D. (1994). MR diffusion tensor spectroscopy and imaging. Biophysical Journal, 66 (1), 259–267. 10.1016/S0006-3495(94)80775-1

Bastiani, M., Oros-Peusquens, A. M., Seehaus, A., Brenner, D., Möllenhoff, K., Celik, A., Felder, J., Bratzke, H., Shah, N. J., Galuske, R., Goebel, R., & Roebroeck, A. (2016). Automatic segmentation of human cortical layer-complexes and architectural areas using ex vivo diffusion MRI and its validation. Frontiers in Neuroscience, 10. 10.3389/fnins.2016.00487

Boulant, N., Mauconduit, F., Gras, V., Amadon, A., Le Ster, C., Luong, M., Massire, A., Pallier, C., Sabatier, L., Bottlaender, M., et al. (2024). In vivo imaging of the human brain with the Iseult 11.7-T MRI scanner. Nature Methods, 21 (11), 2013–2016. 10.1038/s41592-024-02472-7

Chakwizira, A., Zhu, A., Foo, T., Westin, C.-F., Szczepankiewicz, F., & Nilsson, M. (2023). Diffusion MRI with free gradient waveforms on a high-performance gradient system: Probing restriction and exchange in the human brain. NeuroImage, 283, 120409. 10.1016/j.neuroimage.2023.120409

Chen, H.-J., Zhan, C., Cai, L.-M., Lin, J.-H., Zhou, M.-X., Zou, Z.-Y., Yao, X.-F., & Lin, Y.-J. (2021). White matter microstructural impairments in amyotrophic lateral sclerosis: A mean apparent propagator mri study. NeuroImage: Clinical, 32, 102863. 10.1016/j.nicl.2021.102863

Chen, N.-k., Guidon, A., Chang, H.-C., & Song, A. W. (2013). A robust multi-shot scan strategy for high-resolution diffusion weighted MRI enabled by multiplexed sensitivity-encoding (MUSE). Neuroimage, 72, 41–47. 10.1016/j.neuroimage.2013.01.038

Cottaar, M., Bastiani, M., Chen, C., Dikranian, K., Van Essen, D., Behrens, T. E., Sotiropoulos, S. N., & Jbabdi, S. (2018). A gyral coordinate system predictive of fibre orientations. NeuroImage, 176, 417–430. 10.1016/j.neuroimage.2018.04.040

Dell’Acqua, F., Bodi, I., Slater, D., Catani, M., & Modo, M. (2013). MR diffusion histology and microtractography reveal mesoscale features of the human cerebellum. Cerebellum, 12 (6), 923–931. 10.1007/s12311-013-0503-x

Dong, Z., Reese, T. G., Lee, H.-H., Huang, S. Y., Polimeni, J. R., Wald, L. L., & Wang, F. (2025). Romer-EPTI: rotating-view motion-robust super-resolution EPTI for SNR-efficient distortion-free in-vivo mesoscale diffusion MRI and microstructure imaging. Magnetic Resonance in Medicine, 93 (4), 1535–1555. 10.1002/mrm.30365

Duyn, J. H., van Gelderen, P., Li, T.-Q., de Zwart, J. A., Koretsky, A. P., & Fukunaga, M. (2007). High-field MRI of brain cortical substructure based on signal phase. Proceedings of the National Academy of Sciences, 104 (28), 11796–11801. 10.1073/pnas.0610821104

Feinberg, D., Dietz, P., Liu, C., Setsompop, K., Mukherjee, P., Wald, L. L., Vu, A. T., Beckett, A., Gonzalez Insua, I., Schroeder, M., Stocker, S., Bell, P., Rummert, E., & Davids, M. (2021). Design and development of a next-generation 7T human brain scanner with high-performance gradient coil and dense RF arrays. Proceedings of the 29th Annual Meeting of the ISMRM, *29*, 562. https://archive.ismrm.org/2021/0562.html

Feinberg, D. A., Beckett, A. J., Vu, A. T., Stockmann, J., Huber, L., Ma, S., Ahn, S., Setsompop, K., Cao, X., Park, S., Liu, C., Wald, L. L., Polimeni, J. R., Mareyam, A., Gruber, B., Stirnberg, R., Liao, C., Yacoub, E., Davids, M., . . . Dietz, P. (2023). Next-generation MRI scanner designed for ultra-high-resolution human brain imaging at 7 Tesla. Nature Methods, 20 (12), 2048–2057. 10.1038/s41592-023-02068-7

Feinberg, D. A., Hoenninger, J., Crooks, L., Kaufman, L., Watts, J., & Arakawa, M. (1985). Inner volume MR imaging: technical concepts and their application. Radiology, 156 (3), 743–747. 10.1148/radiology.156.3.4023236

Feinberg, D. A., & Mark, A. S. (1987). Human brain motion and cerebrospinal fluid circulation demonstrated with MR velocity imaging. Radiology, 163 (3), 793–799. 10.1148/radiology.163.3.3575734

Fischl, B. (2012). Freesurfer. NeuroImage, 62 (2), 774–781. 10.1016/j.neuroimage.2012.01.021

Foo, T. K., Tan, E. T., Vermilyea, M. E., Hua, Y., Fiveland, E. W., Piel, J. E., Park, K., Ricci, J., Thompson, P. S., Graziani, D., et al. (2020). Highly efficient head-only magnetic field insert gradient coil for achieving simultaneous high gradient amplitude and slew rate at 3.0 T (MAGNUS) for brain microstructure imaging. Magnetic resonance in medicine, 83 (6), 2356–2369. 10.1002/mrm.28087

Gangolli, M., Nadar, P., Marinelli, L., Basser, P. J., & Avram, A. V. (2025). Quantifying Longitudinal Microstructural Changes in Mild Traumatic Brain Injury Patients with Mean Apparent Propagator MRI. Journal of Neurotrauma, 42 (21-22), 1923–1935. 10.1177/08977151251377449

Gulban, O. F., De Martino, F., Vu, A. T., Yacoub, E., Ugurbil, K., & Lenglet, C. (2018). Cortical fibers orientation mapping using in-vivo whole brain 7T diffusion MRI. NeuroImage, 178, 104–118. 10.1016/j.neuroimage.2018.05.010

Gulban, O. F., Stirnberg, R., Tse, D. H. Y., Pizzuti, A., Koiso, K., Archila-Melendez, M. E., Huber, L., Bollmann, S., Goebel, R., Kay, K., et al. (2026). Whole-brain meso-vein imaging in living humans using fast 7-T MRI. Science advances, 12 (2), eaea4540. 10.1126/sciadv.aea4540

Heidemann, R. M., Anwander, A., Feiweier, T., Knösche, T. R., & Turner, R. (2012). k-space and q-space: combining ultra-high spatial and angular resolution in diffusion imaging using ZOOPPA at 7 T. Neuroimage, 60 (2), 967–978. 10.1016/j.neuroimage.2011.12.081

Huang, S. Y., Witzel, T., Keil, B., Scholz, A., Davids, M., Dietz, P., Rummert, E., Ramb, R., Kirsch, J. E., Yendiki, A., Fan, Q., Tian, Q., Ramos-Llorden, G., Lee, H.-H., Nummenmaa, A., Bilgic, B., Setsompop, K., Wang, F., Avram, A. V., . . . Rosen, B. R. (2021). Connectome 2.0: Developing the next-generation ultra-high gradient strength human MRI scanner for bridging studies of the micro-, meso-and macro-connectome. NeuroImage, 243, 118530. 10.1016/j.neuroimage.2021.118530

Huber, L., Finn, E. S., Chai, Y., Goebel, R., Stirnberg, R., Stöcker, T., Marrett, S., Uludag, K., Kim, S.-G., Han, S., Bandettini, P. A., & Poser, B. A. (2021). Layer-dependent functional connectivity methods. Progress in Neurobiology, 207, 101835. 10.1016/j.pneurobio.2020.101835

Huber, L. R., Poser, B. A., Bandettini, P. A., Arora, K., Wagstyl, K., Cho, S., Goense, J., Nothnagel, N., Morgan, A. T., van den Hurk, J., Müller, A. K., Reynolds, R. C., Glen, D. R., Goebel, R., & Gulban, O. F. (2021). LayNii: A software suite for layer-fMRI. NeuroImage, 237, 118091. 10.1016/j.neuroimage.2021.118091

Irfanoglu, M. O., Modi, P., Nayak, A., Hutchinson, E. B., Sarlls, J., & Pierpaoli, C. (2015). DR-BUDDI (Diffeomorphic Registration for Blip-Up blip-Down Diffusion Imaging) method for correcting echo planar imaging distortions. Neuroimage, 106, 284–299. 10.1016/j.neuroimage.2014.11.042

Irfanoglu, M. O., Nayak, A., Taylor, P., Thai, A., & Pierpaoli, C. (2025). TORTOISEV4: Reimagining the NIH diffusion MRI processing pipeline. Imaging Neuroscience, 3, IMAG–a. 10.1162/IMAG.a.948

Jelescu, I. O., de Skowronski, A., Geffroy, F., Palombo, M., & Novikov, D. S. (2022). Neurite Exchange Imaging (NEXI): A minimal model of diffusion in gray matter with inter-compartment water exchange. NeuroImage, 256, 119277. 10.1016/j.neuroimage.2022.119277

Jensen, J. H., Helpern, J. A., Ramani, A., Lu, H., & Kaczynski, K. (2005). Diffusional kurtosis imaging: the quantification of non-gaussian water diffusion by means of magnetic resonance imaging. Magnetic Resonance in Medicine, 53 (6), 1432–1440. 10.1002/mrm.20508

Keil, B., Blau, J. N., Biber, S., Hoecht, P., Tountcheva, V., Setsompop, K., Triantafyllou, C., & Wald, L. L. (2013). A 64-channel 3T array coil for accelerated brain MRI. Magnetic Resonance in Medicine, 70 (1), 248–258. 10.1002/mrm.24427

Kellner, E., Dhital, B., Kiselev, V. G., & Reisert, M. (2016). Gibbs-ringing artifact removal based on local subvoxel-shifts. Magnetic Resonance in Medicine, 76 (5), 1574–1581. 10.1002/mrm.26054

Kleinnijenhuis, M., van Mourik, T., Norris, D. G., Ruiter, D. J., van Cappellen van Walsum, A. M., & Barth, M. (2015). Diffusion tensor characteristics of gyrencephaly using high resolution diffusion MRI in vivo at 7T. NeuroImage, 109, 378–387. 10.1016/j.neuroimage.2015.01.001

Koay, C. G., Ö zarslan, E., Johnson, K. M., & Meyerand, M. E. (2012). Sparse and optimal acquisition design for diffusion MRI and beyond. Medical Physics, 39 (5), 2499–2511. 10.1118/1.3700166

Le, H., Zeng, W., Zhang, H., Li, J., Wu, X., Xie, M., Yan, X., Zhou, M., Zhang, H., Wang, M., Hong, G., & Shen, J. (2020). Mean Apparent Propagator MRI Is Better Than Conventional Diffusion Tensor Imaging for the Evaluation of Parkinson’s Disease: A Prospective Pilot Study. Frontiers in Aging Neuroscience, 12 (306). 10.3389/fnagi.2020.563595

Leuze, C. W. U., Anwander, A., Bazin, P. L., Dhital, B., Stüber, C., Reimann, K., Geyer, S., & Turner, R. (2014). Layer-specific intracortical connectivity revealed with diffusion MRI. Cerebral Cortex, 24 (2), 328–339. 10.1093/cercor/bhs311

Li, Z., Zhu, S., Miller, K. L., & Wu, W. (2025). Submillimeter diffusion MRI using an in-plane segmented 3D multi-slab acquisition and denoiser-regularized reconstruction. Medical Image Analysis, 103834. 10.1016/j.media.2025.103834

Liu, C., Bammer, R., Acar, B., & Moseley, M. E. (2004). Characterizing non-Gaussian diffusion by using generalized diffusion tensors. Magnetic Resonance in Medicine, 51 (5), 924–937. 10.1002/mrm.20071

Magdoom, K. N., Avram, A. V., Sarlls, J. E., Dario, G., & Basser, P. J. (2023). A novel framework for in-vivo diffusion tensor distribution MRI of the human brain. NeuroImage, 271, 120003. 10.1016/j.neuroimage.2023.120003

Marques, J. P., Kober, T., Krueger, G., van der Zwaag, W., Van de Moortele, P.-F., & Gruetter, R. (2010). MP2RAGE, a self bias-field corrected sequence for improved segmentation and T1-mapping at high field. Neuroimage, 49 (2), 1271–1281. 10.1016/j.neuroimage.2009.10.002

Miller, K. L., Stagg, C. J., Douaud, G., Jbabdi, S., Smith, S. M., Behrens, T. E. J., Jenkinson, M., Chance, S. A., Esiri, M. M., Voets, N. L., Jenkinson, N., Aziz, T. Z., Turner, M. R., Johansen-Berg, H., & McNab, J. A. (2011). Diffusion imaging of whole, post-mortem human brains on a clinical MRI scanner. NeuroImage, 57 (1), 167–181. 10.1016/j.neuroimage.2011.03.070

Moeller, S., Pisharady, P. K., Ramanna, S., Lenglet, C., Wu, X., Dowdle, L., Yacoub, E., Uğurbil, K., & Aķcakaya, M. (2021). NOise reduction with DIstribution Corrected (NORDIC) PCA in dMRI with complex-valued parameter-free locally low-rank processing. Neuroimage, 226, 117539. 10.1016/j.neuroimage.2020.117539

Nagy, Z., Alexander, D. C., Thomas, D. L., Weiskopf, N., & Sereno, M. I. (2013). Using High Angular Resolution Diffusion Imaging Data to Discriminate Cortical Regions. PLoS ONE, 8 (5). 10.1371/journal.pone.0063842

O’Brien, K. R., Kober, T., Hagmann, P., Maeder, P., Marques, J., Lazeyras, F., Krueger, G., & Roche, A. (2014). Robust T1-weighted structural brain imaging and morphometry at 7T using MP2RAGE. PloS one, 9 (6), e99676. 10.1371/journal.pone.0099676

Ö zarslan, E., Koay, C. G., Shepherd, T. M., Komlosh, M. E., Irfanoğlu, M. O., Pierpaoli, C., & Basser, P. J. (2013). Mean apparent propagator (MAP) MRI: a novel diffusion imaging method for mapping tissue microstructure. NeuroImage, 78, 16–32. 10.1016/j.neuroimage.2013.04.016

Ö zarslan, E., & Mareci, T. H. (2003). Generalized diffusion tensor imaging and analytical relationships between diffusion tensor imaging and high angular resolution diffusion imaging. Magnetic Resonance in Medicine, 50 (5), 955–965. 10.1002/mrm.10596

Palombo, M., Ianus, A., Guerreri, M., Nunes, D., Alexander, D. C., Shemesh, N., & Zhang, H. (2020). SANDI: A compartment-based model for non-invasive apparent soma and neurite imaging by diffusion MRI. Neuroimage, 215, 116835. 10.1016/j.neuroimage.2020.116835

Pas, K. E., Saleem, K. S., Basser, P. J., & Avram, A. V. (2024). Direct segmentation of cortical cytoarchitectonic domains using ultra-high-resolution whole-brain diffusion MRI. Imaging Neuroscience, 2, 1–24. 10.1162/imag_a_00393

Pierpaoli, C., Jezzard, P., Basser, P. J., Barnett, A., & Di Chiro, G. (1996). Diffusion tensor MR imaging of the human brain. Radiology, 201 (3), 637–648. 10.1148/radiology.201.3.8939209

Saleem, K., Avram, A. V., Glen, D., & Basser, P. (2026). Asymmetric scaling of cerebellar cortex and deep nuclei reshapes input-output architecture across primates. https://www.researchsquare.com/article/rs-9464995/v1

Saleem, K. S., Avram, A. V., Glen, D., Schram, V., & Basser, P. J. (2024). The Subcortical Atlas of the Marmoset (“SAM”) monkey based on high-resolution MRI and histology. Cerebral Cortex, 34 (4), bhae120. 10.1093/cercor/bhae120

Saleem, K. S., Avram, A. V., Glen, D., Yen, C. C.-C., Ye, F. Q., Komlosh, M., & Basser, P. J. (2021). High-resolution mapping and digital atlas of subcortical regions in the macaque monkey based on matched MAP-MRI and histology. NeuroImage, 245, 118759. 10.1016/j.neuroimage.2021.118759

Saleem, K. S., Avram, A. V., Yen, C. C.-C., Magdoom, K. N., Schram, V., & Basser, P. J. (2023). Multimodal anatomical mapping of subcortical regions in Marmoset monkeys using high-resolution MRI and matched histology with multiple stains. Neuroimage, 281, 120311. 10.1016/j.neuroimage.2023.120311

Schilling, K., Gao, Y., Janve, V., Stepniewska, I., Landman, B. A., & Anderson, A. W. (2018). Confirmation of a gyral bias in diffusion MRI fiber tractography. Human brain mapping, 39 (3), 1449–1466. 10.1002/hbm.23936

Setsompop, K., Kimmlingen, R., Eberlein, E., Witzel, T., Cohen-Adad, J., McNab, J. A., Keil, B., Tisdall, M. D., Hoecht, P., Dietz, P., et al. (2013). Pushing the limits of in vivo diffusion MRI for the Human Connectome Project. Neuroimage, 80, 220–233. 10.1016/j.neuroimage.2013.05.078

Shajan, G., Hoffmann, J., Budde, J., Adriany, G., Ugurbil, K., & Pohmann, R. (2011). Design and evaluation of an RF front-end for 9.4 T human MRI. Magnetic Resonance in Medicine, 66 (2), 594–602. 10.1002/mrm.22808

Shapson-Coe, A., Januszewski, M., Berger, D. R., Pope, A., Wu, Y., Blakely, T., Schalek, R. L., Li, P. H., Wang, S., Maitin-Shepard, J., Karlupia, N., Dorkenwald, S., Sjostedt, E., Leavitt, L., Lee, D., Troidl, J., Collman, F., Bailey, L., Fitzmaurice, A., . . . Lichtman, J. W. (2024). A petavoxel fragment of human cerebral cortex reconstructed at nanoscale resolution. Science, 384 (6696), eadk4858. 10.1126/science.adk4858

Shipp, S. (2007). Structure and function of the cerebral cortex. Current Biology, 17 (12), R443–R449. 10.1016/j.cub.2007.03.044

Shively, S. B., Horkayne-Szakaly, I., Jones, R. V., Kelly, J. P., Armstrong, R. C., & Perl, D. P. (2016). Characterisation of interface astroglial scarring in the human brain after blast exposure: a postmortem case series. The Lancet Neurology, 15 (9), 944–953. 10.1016/S1474-4422(16)30057-6

Smith, R. E., Tournier, J.-D., Calamante, F., & Connelly, A. (2012). Anatomically-constrained tractography: improved diffusion MRI streamlines tractography through effective use of anatomical information. Neuroimage, 62 (3), 1924–1938. 10.1016/j.neuroimage.2012.06.005

Song, A. W., Chang, H.-C., Petty, C., Guidon, A., & Chen, N.-K. (2014). Improved delineation of short cortical association fibers and gray/white matter boundary using whole-brain three-dimensional diffusion tensor imaging at submillimeter spatial resolution. Brain connectivity, 4 (9), 636–640. 10.1089/brain.2014.0270

Spotorno, N., Strandberg, O., Vis, G., Stomrud, E., Nilsson, M., & Hansson, O. (2022). Measures of cortical microstructure are linked to amyloid pathology in Alzheimer’s disease. Brain. 10.1093/brain/awac343

Stejskal, E. O., & Tanner, J. E. (1965). Spin diffusion measurements: spin echoes in the presence of a time-dependent field gradient. The Journal of Chemical Physics, 42 (1), 288–292. 10.1063/1.1695690

Tournier, J. D., Calamante, F., & Connelly, A. (2007). Robust determination of the fibre orientation distribution in diffusion MRI: Non-negativity constrained super-resolved spherical deconvolution. NeuroImage, 35 (4), 1459–1472. 10.1016/j.neuroimage.2007.02.016

Tournier, J.-D., Calamante, F., & Connelly, A. (2012). MRtrix: diffusion tractography in crossing fiber regions. International Journal of Imaging Systems and Technology, 22 (1), 53–66. 10.1002/ima.22005

Veraart, J., Novikov, D. S., Christiaens, D., Ades-aron, B., Sijbers, J., & Fieremans, E. (2016). Denoising of diffusion MRI using random matrix theory. NeuroImage, 142, 394–406. 10.1016/j.neuroimage.2016.08.016

Vu, A. T., Avram, A. V., Walker, E., Schilling, K. G., Magdoom, K. N., Beckett, A. J., Bunge, S., Basser, P. J., & Feinberg, D. A. (2025). Acquisition Optimization of Ultra-High Resolution Diffusion MRI for the Next-Generation 7T scanner. Proceedings of the 33rd Annual Meeting of the ISMRM, *33*, 2152. https://archive.ismrm.org/2025/2152.html

Wang, F., Dong, Z., Tian, Q., Liao, C., Fan, Q., Hoge, W. S., Keil, B., Polimeni, J. R., Wald, L. L., Huang, S. Y., et al. (2021). In vivo human whole-brain Connectom diffusion MRI dataset at 760 *µ*m isotropic resolution. Scientific Data, 8 (1), 1–12. 10.1038/s41597-021-00904-z

Wheeler-Kingshott, C. A., Parker, G. J., Symms, M. R., Hickman, S. J., Tofts, P. S., Miller, D. H., & Barker, G. J. (2002). ADC mapping of the human optic nerve: increased resolution, coverage, and reliability with CSF-suppressed ZOOM-EPI. Magnetic Resonance in Medicine, 47 (1), 24–31. 10.1002/mrm.10016

Yu, X., Qian, C., Chen, D.-y., Dodd, S. J., & Koretsky, A. P. (2014). Deciphering laminar-specific neural inputs with line-scanning fMRI. Nature methods, 11 (1), 55–58. 10.1038/nmeth.2730

Zhang, H., Schneider, T., Wheeler-Kingshott, C. A., & Alexander, D. C. (2012). NODDI: practical in vivo neurite orientation dispersion and density imaging of the human brain. Neuroimage, 61 (4), 1000–1016. 10.1016/j.neuroimage.2012.03.072

Zhang, J., Sun, Z., Duan, F., Shi, L., Zhang, Y., Sole-Casals, J., & Caiafa, C. F. (2022). Cerebral cortex layer segmentation using diffusion magnetic resonance imaging in vivo with applications to laminar connections and working memory analysis. Human Brain Mapping, 43 (17), 5220–5234. 10.1002/hbm.25998

Zhang, Y., Brady, M., & Smith, S. (2001). Segmentation of brain MR images through a hidden Markov random field model and the expectation-maximization algorithm. IEEE Transactions on Medical Imaging, 20 (1), 45–57. 10.1109/42.906424

