## Supporting Information 1 for "High-resolution Mean Apparent Propagator (MAP) MRI for *In Vivo* Assessment of Brain Microstructure"

### Supporting Information 1: Processing Commands

```
#!/bin/bash
# Motion/Distortion Correction. # cdwis.nii 228 volumes; cdwis_rev.
   nii 51 volumes
TORTOISEProcess --up_data cdwis.nii --down_data cdwis_rev.nii -s t2c
   .nii --gibbs 1 --denoising off --repol 1 --dti_bval 1100 --
   hardi_bval 2000 --drift off --output_res 0.9 0.9 0.9 --
   output_orientation RAS
# MAP-MRI fitting
EstimateTensor -i cdwis_TORTOISE_final.nii -m brain_mask.nii --
   reg_mode NLLS
EstimateMAPMRI -i cdwis_TORTOISE_final.nii -m brain_mask.nii --dti
   cdwis_TORTOISE_final_N1_DT.nii --A0 cdwis_TORTOISE_final_N1_AM.
   nii --small_delta 7 --big_delta 27
# generate synthethic single-shell data for CSD analysis
SynthesizeDWIsFromMAPMRI cdwis_TORTOISE_final_mapmri.nii
   cdwis_TORTOISE_final_N1_DT.nii cdwis_TORTOISE_final_N1_AM.nii 7
   27 synth_csd.bmtxt # for error computation
# DTI fitting
EstimateTensor -i cdwis_TORTOISE_final.nii -m brain_mask.nii --
   reg_mode NLLS -b 1500

# register Freesurfer segmentation fsseg.nii to native diffusion
   space (structural_0.nii output from TOROTISE)
mrconvert ../freesurfer/mri/orig.mgz -strides 1,2,3 orig.nii
mrconvert ../freesurfer/mri/aparc+aseg.mgz -strides 1,2,3 fsseg.nii
antsRegistration --dimensionality 3 --float 0 --output "[f2s_,
   f2s_Warped.nii.gz]" --interpolation Linear --winsorize-image-
   intensities '[0.005,0.995]' --use-histogram-matching 0 --initial-
   moving-transform "[structural_0.nii,orig.nii,1]" --transform '
   Rigid[0.1]' --metric "MI[structural_0.nii,orig.nii,1,32,Regular
   ,0.25]" --convergence '[1000x500x250x100,1e-6,10]' --shrink-
   factors 8x4x2x1 --smoothing-sigmas 3x2x1x0vox --transform 'Affine
   [0.1]' --metric "MI[structural_0.nii,orig.nii,1,32,Regular,0.25]"
    --convergence '[1000x500x250x100,1e-6,10]' --shrink-factors 8
   x4x2x1 --smoothing-sigmas 3x2x1x0vox --transform 'SyN[0.1,3,0]'
```

```
   --metric "MI[structural_0.nii,orig.nii,1,4]" --convergence '[100
   x70x50x20,1e-6,10]' --shrink-factors 8x4x2x1 --smoothing-sigmas 3
   x2x1x0vox
antsApplyTransforms -d 3 -i fsseg.nii -r structural_0.nii -o seg.nii
    -n NearestNeighbor --transform f2s_1Warp.nii.gz --transform
   f2s_0GenericAffine.mat
antsApplyTransforms -d 3 -i orig.nii -r structural_0.nii -o t1w.nii
   -n Linear --transform f2s_1Warp.nii.gz --transform
   f2s_0GenericAffine.mat

# FSL-FAST tissue segmentations
mrcalc cdwis_mapmri_RTAP.nii mask_0.nii -mult mrtap.nii
fast -t 1 -n 4 -H 0.1 -I 4 -l 20.0 -g -B -b -o mrtap mrtap
# Fast generates 4 labels: 1-CSF; 2-GM, 3 and 4 WM --> merge 3 and 4
    into WM
mrcalc mrtap_seg.nii 4 -eq - | mrcalc mrtap_seg.nii - -subtract - |
   mrcalc - brain_mask.nii -mult - | mrconvert - -datatype int32
   rseg.nii -force
mrcalc t1w.nii mask_0.nii -mult morig.nii
fast -t 1 -n 4 -H 0.1 -I 4 -l 20.0 -g -B -b -o morig morig
# Fast generates 4 labels; 1-CSF; 2 and 3 GM; 4-WM --> merge 2 and 3
    into GM
mrcalc morig_seg.nii 3 -eq - | mrcalc morig_seg.nii - -subtract tmp.
   nii
mrcalc tmp.nii 4 -eq - | mrcalc tmp.nii - -subtract - | mrconvert -
   -datatype int32 bseg.nii -force

# compute FODs
dwi2response tournier cdwis_TORTOISE_final_mapmri_synth.nii -fslgrad
    synth_csd.bvecs synth_csd.bvals wmresp.txt -force
dwi2fod csd -fslgrad synth_csd.bvecs synth_csd.bvals
   cdwis_TORTOISE_final_mapmri_synth.nii wmresp.txt fod.nii -force
fod2dec -contrast cdwis_TORTOISE_final_mapmri_PA.nii fod.nii DECFOD.
   nii -force
# whole-brain ACT tractography
5tt2gmwmi rseg_5tt.nii rseg_gmwm.nii
tckgen -act rseg_5tt.nii -algorithm iFOD2 -backtrack -crop_at_gmwmi
```

```
   -select 50k -cutoff 0.2 -seed_gmwmi rseg_gmwm.nii -nthreads 8 -
   maxlength 250 fod.nii fibs.tck -force

# Laynii processing
LN2_LAYERS -rim rim.nii -nr_layers 4 -thickness -curvature -
   streamlines -incl_borders
```
