## Supporting Information 2 for "High-resolution Mean Apparent Propagator (MAP) MRI for *In Vivo* Assessment of Brain Microstructure"

### 1 Supporting Information 2: Effect of Truncation Order on MAP-MRI Fitting

We estimated mean apparent propagators voxel by voxel from the motion- and distortion-corrected diffusion-weighted images using fourth- and sixth-order truncations of the MAP basis expansion (Avram et al., 2016; Özarslan et al., 2013). **Figure 1** compares the resulting MAP-MRI parameter maps and the corresponding voxel-wise root-mean-square error (RMSE) maps for the two fits.

The fourth- and sixth-order fits yielded visually similar parameter and RMSE maps, although the fourth-order expansion used 22 coefficients and the sixth-order expansion used 50. This comparison supports the use of the fourth-order expansion for estimating the reported MAP-MRI parameters from the in vivo data acquired at $900\,\mu\mathrm{m}$ isotropic resolution with a maximum $b$-value of $3000\,\mathrm{s/mm^2}$. We therefore used the fourth-order truncation for all MAP-MRI results in the main manuscript.

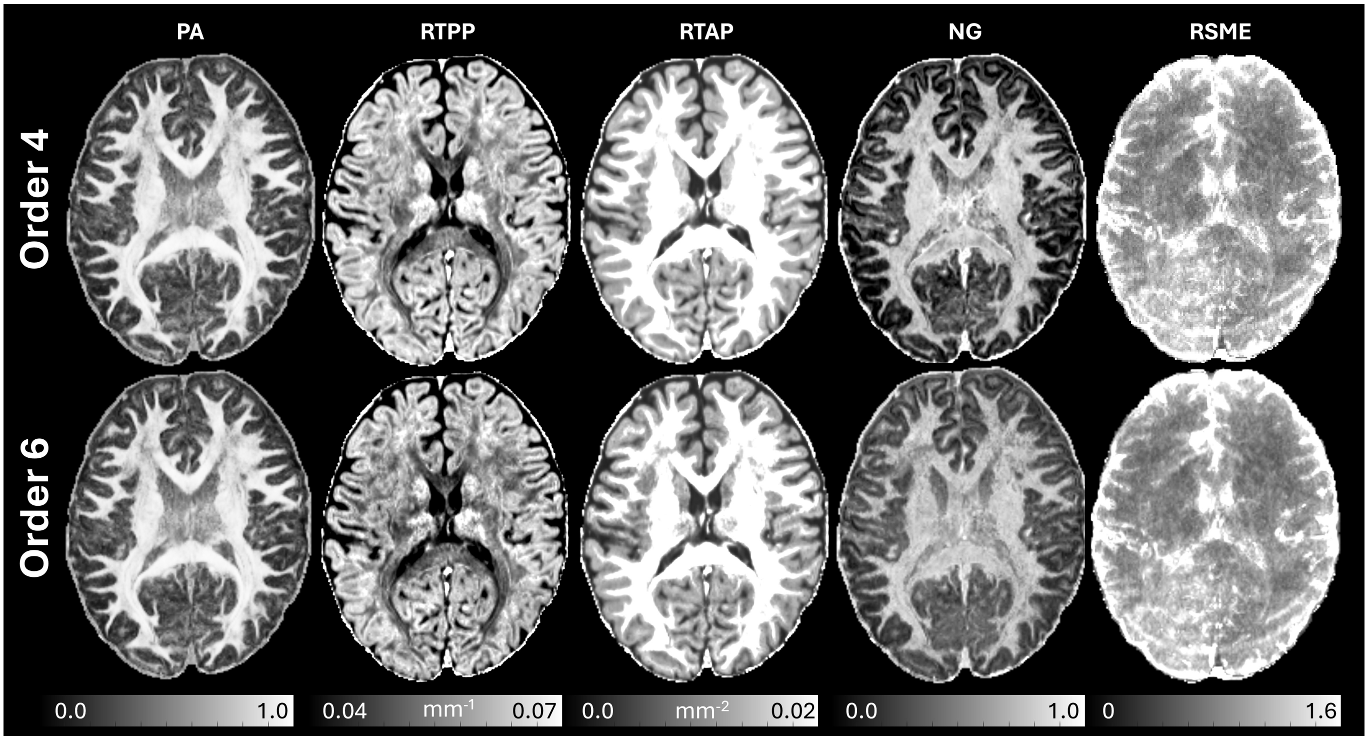


Figure 1: Microstructural parameters estimated using fourth and sixth order MAP series truncations show similar values and RMSE in brain tissues.

### References


Avram, A. V., Sarlls, J. E., Barnett, A. S., Özarslan, E., Thomas, C., Irfanoglu, M. O., Hutchinson, E., Pierpaoli, C., & Basser, P. J. (2016). Clinical feasibility of using mean apparent propagator (MAP) MRI to characterize brain tissue microstructure. *NeuroImage*, *127*, 422–434. https://doi.org/10.1016/j.neuroimage.2015.11.027

Özarslan, E., Koay, C. G., Shepherd, T. M., Komlosh, M. E., İrfanoğlu, M. O., Pierpaoli, C., & Basser, P. J. (2013). Mean apparent propagator (MAP) MRI: a novel diffusion imaging method for mapping tissue microstructure. *NeuroImage*, *78*, 16–32. https://doi.org/10.1016/j.neuroimage.2013.04.016
