## Supporting Information 3 for "High-resolution Mean Apparent Propagator (MAP) MRI for *In Vivo* Assessment of Brain Microstructure"

### Supporting Information 3: Quantitative ROI analysis

Individual-level ROI statistics were measured using the median and interquartile range (IQR) displayed as 25th percentile – 75th percentile. Group statistics (means and standard deviations) across all subjects (N=5) were computed for median-ROI values and are shown in the manuscript (**Table 2**). FA = fractional anisotropy; MD = mean diffusivity; AD = axial diffusivity; RD = radial diffusivity; PA = propagator anisotropy; NG = non-Gaussianity; RTOP = return-to-origin probability; RTAP = return-to-axis probability; RTPP = return-to-plane probability. CSF - cerebrospinal fluid; WM - white matter; sWM - superficial white matter; dcGM - deep cortical gray matter; mcGM - middle cortical gray matter; scGM - superficial cortical gray matter; THA - thalamus; CAU - caudate; PUT - putamen; NA - nucleus accumbens; GP - globus pallidus; HIP - hippocampus; AMY - amygdala;

Table 1: **Subject 1: ROI statistics (Median/IQR)**
Note: Values are reported as median (25th percentile–75th percentile).

| ROI | FA | MD ($\mu m^2$/ms) | RD ($\mu m^2$/ms) | AD ($\mu m^2$/ms) | PA | NG | RTOP $\times 10^3$ ($mm^{-3}$) | RTAP $\times 10^2$ ($mm^{-2}$) | RTPP $\times 10^2$ ($mm^{-1}$) |
| --- | --- | --- | --- | --- | --- | --- | --- | --- | --- |
| CSF | 0.10 (0.07-0.16) | 2.14 (1.34-2.56) | 2.02 (1.24-2.43) | 2.37 (1.54-2.83) | 0.30 (0.17-0.55) | 0.22 (0.14-0.36) | 0.08 (0.05-0.20) | 0.43 (0.34-0.77) | 3.76 (3.45-4.74) |
| WM | 0.39 (0.30-0.50) | 0.78 (0.71-0.86) | 0.60 (0.51-0.69) | 1.12 (1.00-1.28) | 0.84 (0.73-0.90) | 0.39 (0.35-0.42) | 0.75 (0.62-0.89) | 2.44 (2.02-2.98) | 6.00 (5.58-6.43) |
| sWM | 0.19 (0.14-0.25) | 0.78 (0.71-0.86) | 0.70 (0.64-0.78) | 0.93 (0.85-1.03) | 0.44 (0.33-0.51) | 0.23 (0.19-0.27) | 0.46 (0.41-0.53) | 1.50 (1.36-1.66) | 6.43 (6.13-6.70) |
| dcGM | 0.16 (0.12-0.21) | 0.76 (0.69-0.83) | 0.69 (0.63-0.76) | 0.88 (0.81-0.97) | 0.32 (0.23-0.43) | 0.19 (0.15-0.23) | 0.44 (0.39-0.50) | 1.44 (1.32-1.60) | 6.51 (6.25-6.77) |
| mcGM | 0.15 (0.11-0.19) | 0.76 (0.69-0.85) | 0.70 (0.63-0.79) | 0.88 (0.80-0.98) | 0.26 (0.20-0.33) | 0.16 (0.12-0.20) | 0.40 (0.37-0.45) | 1.38 (1.26-1.49) | 6.42 (6.15-6.68) |
| scGM | 0.12 (0.09-0.16) | 0.87 (0.75-1.09) | 0.82 (0.70-1.03) | 0.99 (0.86-1.21) | 0.26 (0.20-0.34) | 0.18 (0.13-0.23) | 0.35 (0.29-0.40) | 1.24 (1.04-1.38) | 6.12 (5.61-6.47) |
| THA | 0.21 (0.16-0.28) | 0.96 (0.85-1.10) | 0.84 (0.72-0.99) | 1.19 (1.05-1.38) | 0.64 (0.57-0.71) | 0.41 (0.37-0.44) | 0.54 (0.43-0.66) | 1.59 (1.33-1.89) | 6.17 (5.73-6.55) |
| CAU | 0.16 (0.12-0.21) | 0.83 (0.74-0.95) | 0.76 (0.68-0.87) | 0.97 (0.86-1.13) | 0.42 (0.35-0.51) | 0.26 (0.23-0.31) | 0.48 (0.40-0.55) | 1.49 (1.31-1.63) | 6.49 (5.97-6.85) |
| PUT | 0.18 (0.14-0.23) | 0.81 (0.75-0.89) | 0.73 (0.67-0.80) | 0.98 (0.88-1.09) | 0.51 (0.43-0.61) | 0.30 (0.27-0.34) | 0.53 (0.46-0.61) | 1.60 (1.46-1.78) | 6.48 (6.08-6.84) |
| NA | 0.17 (0.13-0.22) | 0.94 (0.87-1.03) | 0.86 (0.79-0.93) | 1.10 (0.99-1.27) | 0.43 (0.36-0.52) | 0.25 (0.22-0.29) | 0.38 (0.34-0.42) | 1.29 (1.20-1.38) | 5.97 (5.58-6.25) |
| GP | 0.23 (0.18-0.30) | 0.83 (0.73-0.92) | 0.72 (0.63-0.81) | 1.03 (0.90-1.15) | 0.70 (0.67-0.72) | 0.48 (0.44-0.50) | 0.89 (0.70-1.09) | 2.20 (1.87-2.53) | 7.41 (6.77-8.07) |
| HIP | 0.18 (0.14-0.23) | 0.87 (0.80-1.03) | 0.79 (0.72-0.92) | 1.05 (0.95-1.28) | 0.35 (0.26-0.50) | 0.21 (0.16-0.27) | 0.36 (0.31-0.41) | 1.26 (1.14-1.38) | 5.98 (5.51-6.28) |
| AMY | 0.20 (0.16-0.25) | 0.77 (0.72-0.85) | 0.69 (0.63-0.76) | 0.94 (0.86-1.06) | 0.35 (0.26-0.47) | 0.17 (0.14-0.22) | 0.40 (0.37-0.44) | 1.40 (1.30-1.51) | 6.23 (5.89-6.47) |

Table 2: **Subject 2: ROI statistics (Median/IQR)**
Note: Values are reported as median (25th percentile–75th percentile).

| ROI | FA | MD ($\mu m^2$/ms) | RD ($\mu m^2$/ms) | AD ($\mu m^2$/ms) | PA | NG | RTOP $\times 10^3$ ($mm^{-3}$) | RTAP $\times 10^2$ ($mm^{-2}$) | RTPP $\times 10^2$ ($mm^{-1}$) |
| --- | --- | --- | --- | --- | --- | --- | --- | --- | --- |
| CSF | 0.12 (0.07-0.20) | 1.69 (0.79-2.39) | 1.57 (0.68-2.24) | 1.92 (0.98-2.70) | 0.33 (0.16-0.66) | 0.23 (0.13-0.42) | 0.10 (0.05-0.31) | 0.48 (0.33-1.06) | 3.88 (3.36-5.46) |
| WM | 0.39 (0.31-0.48) | 0.78 (0.71-0.85) | 0.60 (0.53-0.68) | 1.12 (1.00-1.27) | 0.84 (0.74-0.90) | 0.37 (0.32-0.40) | 0.69 (0.57-0.83) | 2.35 (1.96-2.84) | 5.87 (5.46-6.29) |
| sWM | 0.19 (0.14-0.24) | 0.78 (0.72-0.85) | 0.70 (0.65-0.77) | 0.94 (0.85-1.04) | 0.45 (0.34-0.53) | 0.22 (0.18-0.26) | 0.46 (0.41-0.52) | 1.52 (1.38-1.67) | 6.36 (6.05-6.64) |
| dcGM | 0.16 (0.12-0.21) | 0.75 (0.69-0.81) | 0.69 (0.63-0.75) | 0.87 (0.80-0.95) | 0.33 (0.25-0.44) | 0.19 (0.15-0.23) | 0.45 (0.40-0.51) | 1.48 (1.36-1.65) | 6.51 (6.25-6.79) |
| mcGM | 0.15 (0.11-0.19) | 0.75 (0.69-0.82) | 0.69 (0.62-0.77) | 0.87 (0.79-0.95) | 0.28 (0.22-0.35) | 0.16 (0.13-0.20) | 0.42 (0.38-0.47) | 1.43 (1.31-1.56) | 6.45 (6.19-6.72) |
| scGM | 0.13 (0.09-0.17) | 0.86 (0.75-1.09) | 0.80 (0.69-1.02) | 0.98 (0.86-1.23) | 0.29 (0.23-0.37) | 0.19 (0.15-0.24) | 0.37 (0.30-0.43) | 1.28 (1.06-1.43) | 6.15 (5.60-6.51) |
| THA | 0.24 (0.18-0.31) | 0.92 (0.85-1.02) | 0.81 (0.72-0.90) | 1.18 (1.07-1.32) | 0.58 (0.49-0.69) | 0.31 (0.26-0.35) | 0.45 (0.38-0.52) | 1.48 (1.30-1.70) | 5.86 (5.49-6.14) |
| CAU | 0.16 (0.13-0.21) | 0.81 (0.74-0.95) | 0.74 (0.67-0.86) | 0.95 (0.86-1.16) | 0.37 (0.29-0.46) | 0.21 (0.18-0.25) | 0.43 (0.35-0.49) | 1.44 (1.25-1.58) | 6.35 (5.73-6.65) |
| PUT | 0.18 (0.13-0.25) | 0.82 (0.76-0.88) | 0.73 (0.68-0.79) | 0.98 (0.88-1.10) | 0.46 (0.37-0.59) | 0.25 (0.21-0.30) | 0.48 (0.42-0.54) | 1.54 (1.42-1.70) | 6.36 (5.93-6.68) |
| NA | 0.18 (0.14-0.24) | 0.85 (0.80-0.93) | 0.77 (0.73-0.83) | 1.01 (0.92-1.15) | 0.36 (0.29-0.46) | 0.18 (0.15-0.21) | 0.36 (0.32-0.39) | 1.29 (1.21-1.38) | 6.07 (5.71-6.29) |
| GP | 0.20 (0.15-0.26) | 0.84 (0.76-0.92) | 0.74 (0.67-0.82) | 1.02 (0.91-1.14) | 0.63 (0.56-0.70) | 0.37 (0.32-0.42) | 0.64 (0.54-0.75) | 1.81 (1.62-2.04) | 6.73 (6.30-7.17) |
| HIP | 0.17 (0.13-0.22) | 0.87 (0.80-1.00) | 0.80 (0.72-0.90) | 1.03 (0.93-1.24) | 0.34 (0.26-0.46) | 0.19 (0.16-0.24) | 0.36 (0.32-0.41) | 1.28 (1.16-1.40) | 6.02 (5.53-6.29) |
| AMY | 0.20 (0.15-0.26) | 0.78 (0.73-0.87) | 0.70 (0.65-0.78) | 0.96 (0.88-1.09) | 0.37 (0.28-0.49) | 0.17 (0.15-0.21) | 0.41 (0.37-0.44) | 1.42 (1.31-1.52) | 6.16 (5.82-6.43) |

Table 3: **Subject 3: ROI statistics (Median/IQR)**

Note: Values are reported as median (25th percentile–75th percentile).

| ROI | FA | MD ($\mu m^2$/ms) | RD ($\mu m^2$/ms) | AD ($\mu m^2$/ms) | PA | NG | RTOP $\times 10^3$ ($mm^{-3}$) | RTAP $\times 10^2$ ($mm^{-2}$) | RTPP $\times 10^2$ ($mm^{-1}$) |
|---|---|---|---|---|---|---|---|---|---|
| CSF | 0.10 (0.07-0.17) | 1.74 (0.86-2.45) | 1.62 (0.77-2.31) | 1.96 (1.04-2.71) | 0.30 (0.18-0.50) | 0.21 (0.14-0.31) | 0.10 (0.06-0.29) | 0.50 (0.34-1.05) | 3.90 (3.42-5.44) |
| WM | 0.47 (0.37-0.58) | 0.72 (0.66-0.77) | 0.52 (0.44-0.59) | 1.09 (0.97-1.26) | 0.88 (0.79-0.93) | 0.37 (0.32-0.40) | 0.84 (0.69-1.00) | 2.82 (2.30-3.48) | 5.94 (5.47-6.39) |
| sWM | 0.19 (0.14-0.24) | 0.72 (0.67-0.77) | 0.65 (0.60-0.71) | 0.86 (0.79-0.93) | 0.37 (0.27-0.48) | 0.18 (0.15-0.22) | 0.47 (0.42-0.53) | 1.55 (1.42-1.71) | 6.55 (6.29-6.80) |
| dcGM | 0.17 (0.12-0.22) | 0.72 (0.67-0.77) | 0.65 (0.60-0.71) | 0.84 (0.78-0.91) | 0.29 (0.21-0.40) | 0.16 (0.12-0.19) | 0.44 (0.40-0.50) | 1.49 (1.37-1.65) | 6.55 (6.30-6.81) |
| mcGM | 0.16 (0.11-0.21) | 0.73 (0.68-0.81) | 0.67 (0.61-0.76) | 0.86 (0.80-0.95) | 0.26 (0.21-0.33) | 0.14 (0.11-0.18) | 0.41 (0.37-0.45) | 1.42 (1.30-1.54) | 6.42 (6.15-6.67) |
| scGM | 0.13 (0.09-0.18) | 0.84 (0.72-1.12) | 0.78 (0.66-1.06) | 0.96 (0.84-1.25) | 0.28 (0.21-0.35) | 0.17 (0.13-0.22) | 0.36 (0.28-0.42) | 1.28 (1.02-1.44) | 6.14 (5.49-6.50) |
| THA | 0.29 (0.22-0.39) | 0.73 (0.65-0.84) | 0.60 (0.51-0.72) | 0.99 (0.86-1.17) | 0.68 (0.57-0.79) | 0.33 (0.27-0.38) | 0.65 (0.54-0.79) | 2.01 (1.72-2.45) | 6.33 (5.79-6.77) |
| CAU | 0.20 (0.15-0.27) | 0.78 (0.71-0.91) | 0.68 (0.63-0.77) | 0.97 (0.84-1.21) | 0.37 (0.29-0.49) | 0.21 (0.17-0.26) | 0.45 (0.39-0.51) | 1.49 (1.36-1.62) | 6.34 (5.62-6.70) |
| PUT | 0.21 (0.16-0.30) | 0.70 (0.65-0.75) | 0.61 (0.55-0.66) | 0.86 (0.78-0.98) | 0.40 (0.30-0.63) | 0.23 (0.18-0.28) | 0.56 (0.50-0.65) | 1.72 (1.57-2.02) | 6.75 (6.31-7.09) |
| NA | 0.23 (0.17-0.30) | 0.86 (0.82-0.92) | 0.73 (0.68-0.79) | 1.08 (1.00-1.35) | 0.41 (0.35-0.65) | 0.21 (0.18-0.28) | 0.41 (0.37-0.45) | 1.41 (1.33-1.57) | 5.92 (5.28-6.16) |
| GP | 0.28 (0.22-0.36) | 0.66 (0.60-0.73) | 0.56 (0.50-0.62) | 0.86 (0.77-0.96) | 0.68 (0.59-0.73) | 0.40 (0.34-0.45) | 0.91 (0.75-1.10) | 2.34 (2.02-2.71) | 7.40 (6.95-7.94) |
| HIP | 0.18 (0.14-0.24) | 0.81 (0.75-0.93) | 0.74 (0.67-0.83) | 0.97 (0.89-1.17) | 0.35 (0.25-0.53) | 0.18 (0.15-0.24) | 0.39 (0.35-0.43) | 1.37 (1.25-1.51) | 6.12 (5.61-6.40) |
| AMY | 0.23 (0.17-0.31) | 0.81 (0.75-0.92) | 0.70 (0.64-0.81) | 1.06 (0.93-1.27) | 0.46 (0.32-0.62) | 0.19 (0.15-0.25) | 0.40 (0.36-0.45) | 1.42 (1.28-1.59) | 5.85 (5.34-6.25) |

Table 4: **Subject 4: ROI statistics (Median/IQR)**

Note: Values are reported as median (25th percentile–75th percentile).

| ROI | FA | MD ($\mu m^2$/ms) | RD ($\mu m^2$/ms) | AD ($\mu m^2$/ms) | PA | NG | RTOP $\times 10^3$ ($mm^{-3}$) | RTAP $\times 10^2$ ($mm^{-2}$) | RTPP $\times 10^2$ ($mm^{-1}$) |
|---|---|---|---|---|---|---|---|---|---|
| CSF | 0.11 (0.07-0.17) | 1.69 (0.88-2.41) | 1.57 (0.80-2.26) | 1.91 (1.04-2.69) | 0.31 (0.20-0.46) | 0.21 (0.15-0.29) | 0.11 (0.06-0.29) | 0.53 (0.35-1.05) | 3.99 (3.43-5.46) |
| WM | 0.44 (0.35-0.55) | 0.75 (0.68-0.82) | 0.55 (0.47-0.64) | 1.13 (1.00-1.29) | 0.87 (0.78-0.92) | 0.38 (0.33-0.41) | 0.82 (0.66-0.99) | 2.71 (2.20-3.34) | 5.91 (5.46-6.38) |
| sWM | 0.21 (0.16-0.26) | 0.75 (0.70-0.82) | 0.67 (0.62-0.73) | 0.91 (0.84-1.01) | 0.44 (0.33-0.52) | 0.20 (0.17-0.24) | 0.47 (0.41-0.53) | 1.55 (1.42-1.71) | 6.42 (6.11-6.71) |
| dcGM | 0.18 (0.13-0.23) | 0.73 (0.68-0.79) | 0.67 (0.61-0.72) | 0.86 (0.80-0.95) | 0.34 (0.24-0.45) | 0.17 (0.13-0.22) | 0.45 (0.40-0.51) | 1.50 (1.38-1.65) | 6.52 (6.25-6.80) |
| mcGM | 0.16 (0.12-0.21) | 0.73 (0.68-0.79) | 0.67 (0.61-0.73) | 0.86 (0.80-0.94) | 0.27 (0.21-0.35) | 0.14 (0.11-0.18) | 0.42 (0.38-0.47) | 1.44 (1.33-1.56) | 6.46 (6.21-6.71) |
| scGM | 0.14 (0.10-0.19) | 0.80 (0.71-0.99) | 0.74 (0.65-0.93) | 0.93 (0.83-1.13) | 0.27 (0.21-0.35) | 0.16 (0.12-0.21) | 0.38 (0.31-0.43) | 1.34 (1.13-1.47) | 6.26 (5.77-6.59) |
| THA | 0.32 (0.26-0.40) | 0.75 (0.68-0.84) | 0.61 (0.54-0.71) | 1.02 (0.91-1.17) | 0.71 (0.62-0.79) | 0.35 (0.29-0.40) | 0.68 (0.55-0.84) | 2.08 (1.79-2.47) | 6.40 (5.89-6.85) |
| CAU | 0.16 (0.12-0.22) | 0.75 (0.69-0.96) | 0.69 (0.62-0.85) | 0.90 (0.80-1.20) | 0.35 (0.27-0.46) | 0.21 (0.17-0.25) | 0.46 (0.36-0.52) | 1.51 (1.29-1.65) | 6.49 (5.59-6.85) |
| PUT | 0.19 (0.13-0.29) | 0.73 (0.68-0.78) | 0.65 (0.59-0.70) | 0.88 (0.80-1.00) | 0.44 (0.33-0.62) | 0.24 (0.20-0.29) | 0.54 (0.48-0.62) | 1.69 (1.55-1.96) | 6.66 (6.25-6.96) |
| NA | 0.20 (0.14-0.27) | 0.89 (0.81-1.00) | 0.78 (0.72-0.86) | 1.09 (0.95-1.34) | 0.40 (0.32-0.61) | 0.20 (0.18-0.26) | 0.39 (0.35-0.43) | 1.38 (1.29-1.49) | 5.81 (5.23-6.25) |
| GP | 0.28 (0.21-0.37) | 0.73 (0.64-0.82) | 0.61 (0.51-0.71) | 0.96 (0.82-1.10) | 0.70 (0.65-0.76) | 0.42 (0.37-0.45) | 0.92 (0.75-1.13) | 2.42 (2.06-2.90) | 7.20 (6.58-7.89) |
| HIP | 0.21 (0.15-0.29) | 0.81 (0.75-0.91) | 0.72 (0.66-0.81) | 1.00 (0.91-1.20) | 0.43 (0.29-0.63) | 0.21 (0.17-0.28) | 0.42 (0.37-0.48) | 1.44 (1.30-1.65) | 6.11 (5.63-6.42) |
| AMY | 0.20 (0.16-0.25) | 0.78 (0.73-0.96) | 0.70 (0.64-0.86) | 0.96 (0.87-1.22) | 0.38 (0.29-0.52) | 0.17 (0.14-0.22) | 0.41 (0.35-0.44) | 1.43 (1.28-1.53) | 6.12 (5.50-6.41) |

Table 5: **Subject 5: ROI statistics (Median/IQR)**

Note: Values are reported as median (25th percentile–75th percentile).

| ROI | FA | MD ($\mu m^2$/ms) | RD ($\mu m^2$/ms) | AD ($\mu m^2$/ms) | PA | NG | RTOP $\times 10^3$ ($mm^{-3}$) | RTAP $\times 10^2$ ($mm^{-2}$) | RTPP $\times 10^2$ ($mm^{-1}$) |
|---|---|---|---|---|---|---|---|---|---|
| CSF | 0.11 (0.07-0.19) | 2.08 (1.17-2.67) | 1.94 (1.06-2.53) | 2.33 (1.38-2.90) | 0.34 (0.19-0.65) | 0.24 (0.16-0.42) | 0.10 (0.05-0.35) | 0.49 (0.33-1.16) | 3.84 (3.40-5.56) |
| WM | 0.44 (0.34-0.56) | 0.75 (0.69-0.82) | 0.55 (0.46-0.64) | 1.14 (1.00-1.32) | 0.88 (0.77-0.93) | 0.39 (0.35-0.42) | 0.86 (0.69-1.02) | 2.84 (2.28-3.55) | 5.93 (5.43-6.45) |
| sWM | 0.21 (0.15-0.26) | 0.75 (0.70-0.83) | 0.68 (0.61-0.75) | 0.92 (0.84-1.01) | 0.49 (0.37-0.56) | 0.23 (0.19-0.27) | 0.50 (0.43-0.57) | 1.62 (1.45-1.80) | 6.47 (6.17-6.77) |
| dcGM | 0.17 (0.12-0.22) | 0.74 (0.68-0.81) | 0.68 (0.61-0.74) | 0.87 (0.80-0.96) | 0.37 (0.27-0.48) | 0.20 (0.16-0.24) | 0.47 (0.41-0.54) | 1.54 (1.40-1.71) | 6.55 (6.26-6.85) |
| mcGM | 0.16 (0.12-0.20) | 0.75 (0.68-0.84) | 0.68 (0.62-0.78) | 0.88 (0.80-0.97) | 0.30 (0.23-0.37) | 0.17 (0.13-0.21) | 0.43 (0.38-0.48) | 1.45 (1.32-1.58) | 6.43 (6.13-6.71) |
| scGM | 0.12 (0.09-0.17) | 0.90 (0.74-1.26) | 0.84 (0.68-1.19) | 1.01 (0.86-1.39) | 0.28 (0.22-0.37) | 0.19 (0.14-0.23) | 0.36 (0.24-0.43) | 1.26 (0.91-1.46) | 6.05 (5.19-6.51) |
| THA | 0.28 (0.21-0.35) | 0.79 (0.70-0.90) | 0.67 (0.58-0.78) | 1.03 (0.91-1.18) | 0.69 (0.56-0.79) | 0.31 (0.25-0.37) | 0.56 (0.46-0.70) | 1.86 (1.59-2.23) | 6.16 (5.75-6.53) |
| CAU | 0.14 (0.11-0.19) | 0.74 (0.66-1.12) | 0.67 (0.61-1.01) | 0.88 (0.76-1.39) | 0.34 (0.23-0.53) | 0.21 (0.16-0.27) | 0.48 (0.31-0.54) | 1.57 (1.17-1.71) | 6.55 (5.12-6.98) |
| PUT | 0.20 (0.15-0.31) | 0.69 (0.64-0.74) | 0.61 (0.55-0.65) | 0.84 (0.75-0.98) | 0.45 (0.33-0.65) | 0.23 (0.18-0.28) | 0.57 (0.52-0.65) | 1.79 (1.66-2.03) | 6.77 (6.29-7.07) |
| NA | 0.24 (0.18-0.33) | 0.80 (0.73-0.87) | 0.68 (0.63-0.74) | 1.00 (0.87-1.21) | 0.46 (0.31-0.69) | 0.19 (0.14-0.28) | 0.44 (0.40-0.50) | 1.53 (1.43-1.72) | 6.07 (5.47-6.46) |
| GP | 0.29 (0.21-0.40) | 0.69 (0.61-0.77) | 0.57 (0.47-0.66) | 0.92 (0.79-1.07) | 0.73 (0.66-0.81) | 0.40 (0.34-0.43) | 0.92 (0.75-1.12) | 2.51 (2.14-3.05) | 7.01 (6.44-7.57) |
| HIP | 0.15 (0.11-0.21) | 0.83 (0.75-1.06) | 0.76 (0.69-0.95) | 0.97 (0.87-1.34) | 0.33 (0.23-0.52) | 0.20 (0.15-0.27) | 0.39 (0.32-0.44) | 1.34 (1.17-1.48) | 6.14 (5.31-6.48) |
| AMY | 0.18 (0.13-0.23) | 0.77 (0.72-0.85) | 0.70 (0.65-0.77) | 0.92 (0.84-1.05) | 0.32 (0.24-0.45) | 0.16 (0.13-0.21) | 0.41 (0.37-0.44) | 1.42 (1.33-1.51) | 6.24 (5.85-6.50) |
