## Supporting Information 4 for "High-resolution Mean Apparent Propagator (MAP) MRI for *In Vivo* Assessment of Brain Microstructure"

### 1 Supporting Information 4: Comparison of Downsampled and High-Resolution MAP-MRI

The figures below compare MAP-MRI parameter maps at the acquired $0.9\,\mathrm{mm}$ isotropic resolution with their downsampled counterparts for all five participants. Across participants, the high-resolution maps more clearly delineated subcortical structures and the gray matter–white matter boundary and revealed finer variations in laminar contrast along the cortical ribbon.

The whole-brain diffusion dataset was acquired *in vivo* in 25 minutes on the NexGen 7T scanner. The high signal-to-noise ratio and the performance of the Impulse gradient system enabled accelerated single-shot EPI at $0.9\,\mathrm{mm}$ isotropic resolution with a maximum $b$-value of $3000\,\mathrm{s/mm^2}$.

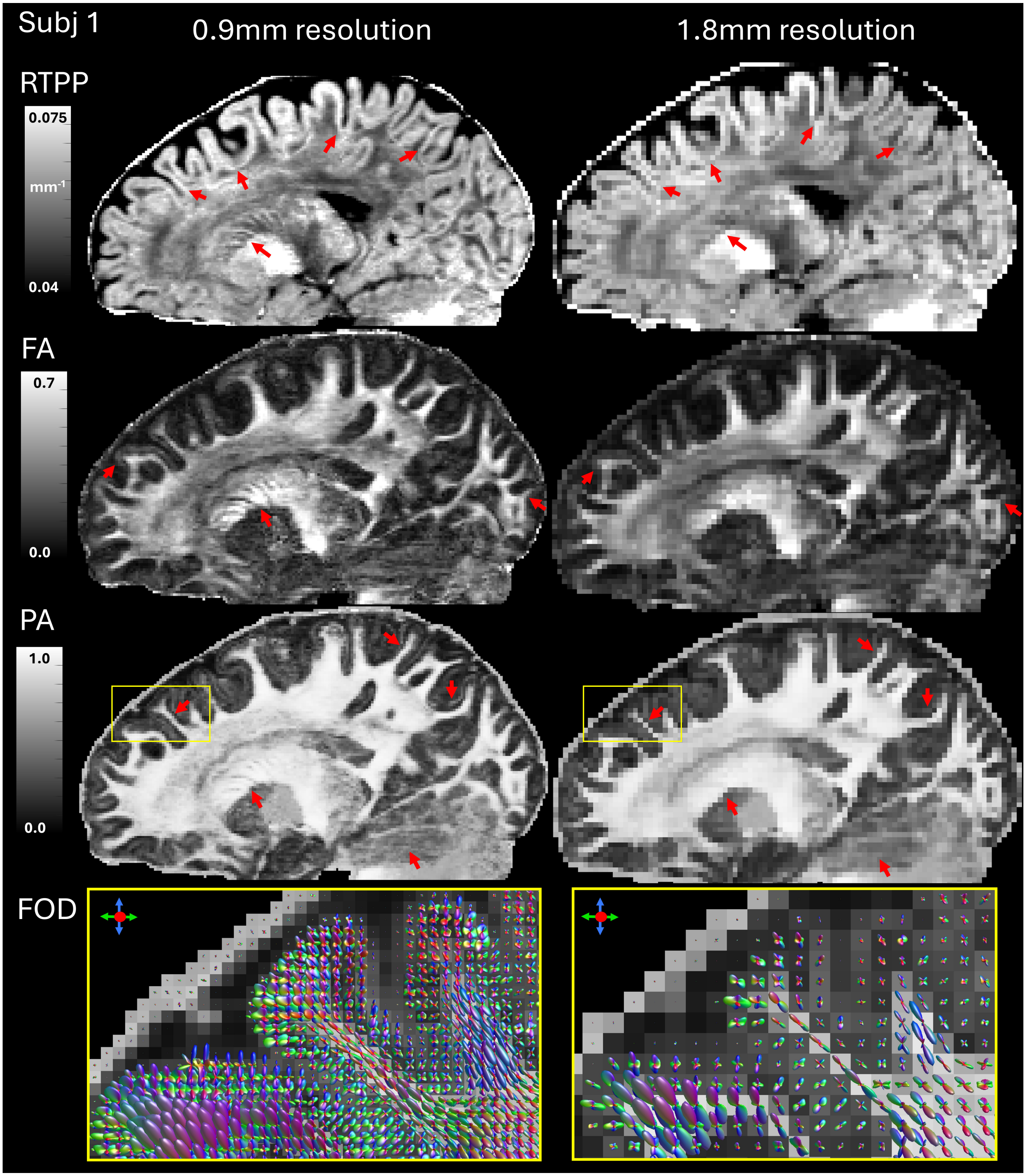


Figure 1: High-resolution MAP-derived microstructural parameters show improved visualization of the GM/WM boundary (PA), cortical ribbon (RTPP), and subcortical structures (RTPP, PA, FA). Results shown from Subject 1.

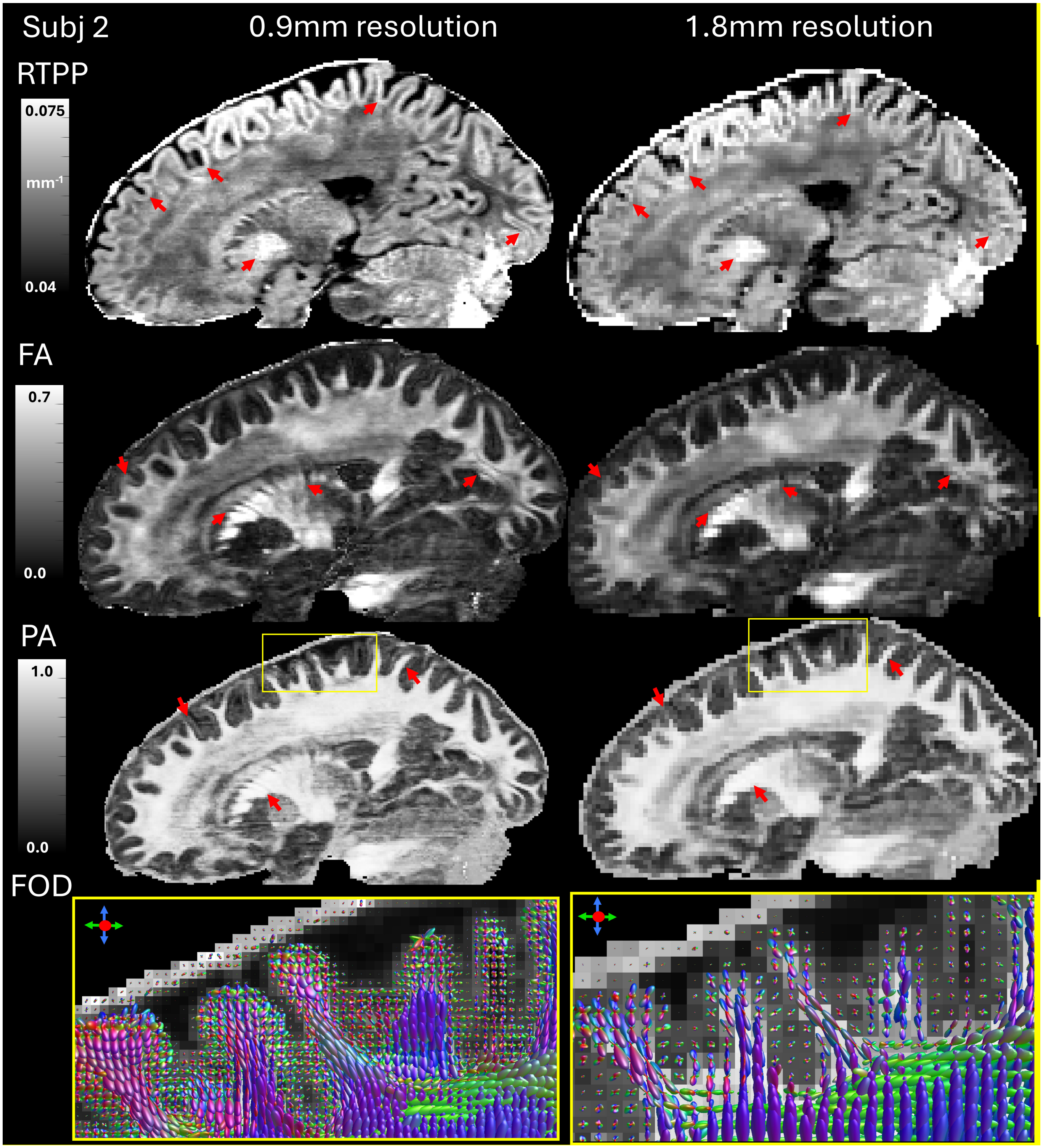


Figure 2: High-resolution MAP-derived microstructural parameters show improved visualization of the GM/WM boundary (PA), cortical ribbon (RTPP), and subcortical structures (RTPP, PA, FA). Results shown from Subject 2.

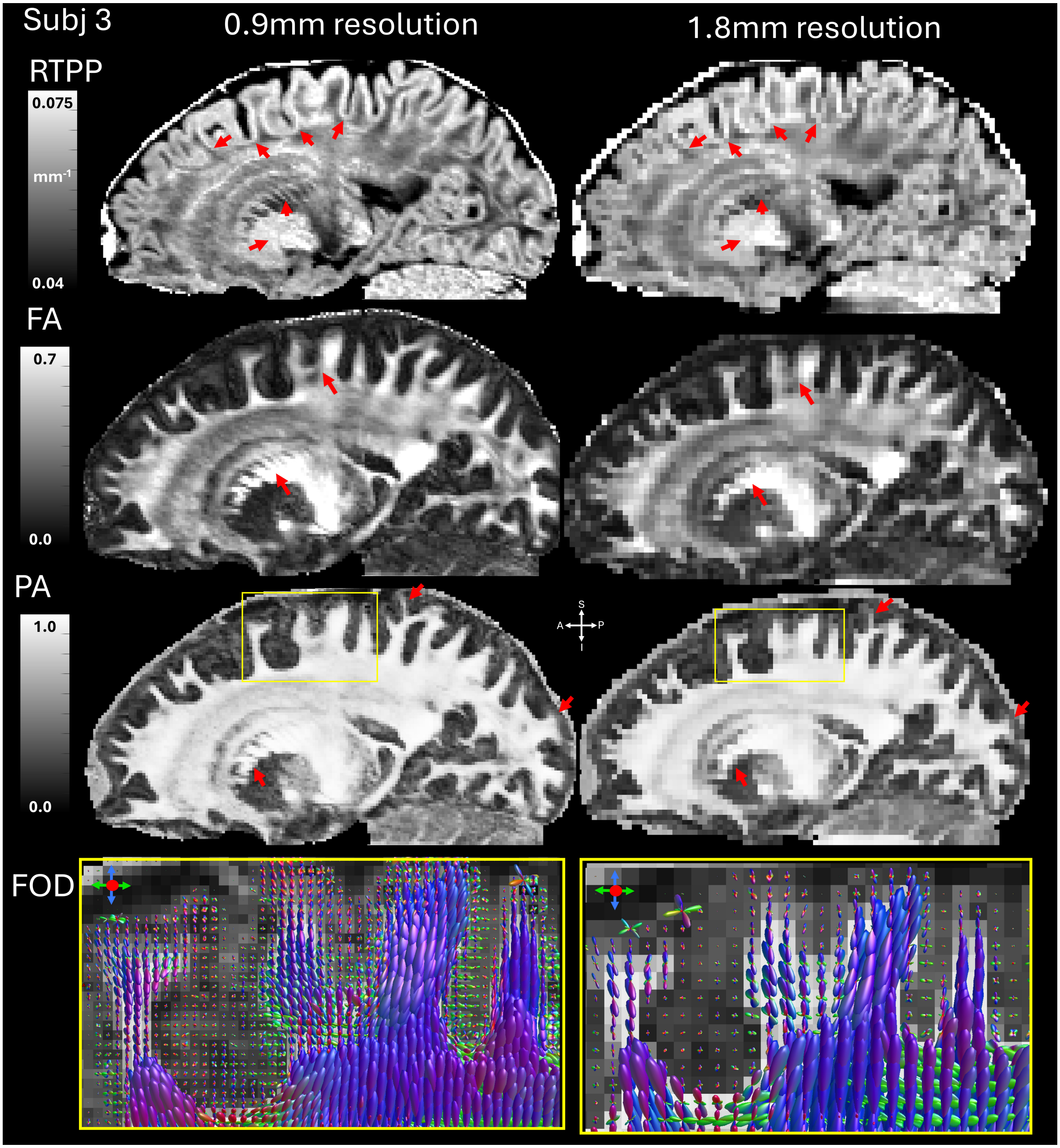


Figure 3: High-resolution MAP-derived microstructural parameters show improved visualization of the GM/WM boundary (PA), cortical ribbon (RTPP), and subcortical structures (RTPP, PA, FA). Results shown from Subject 3.

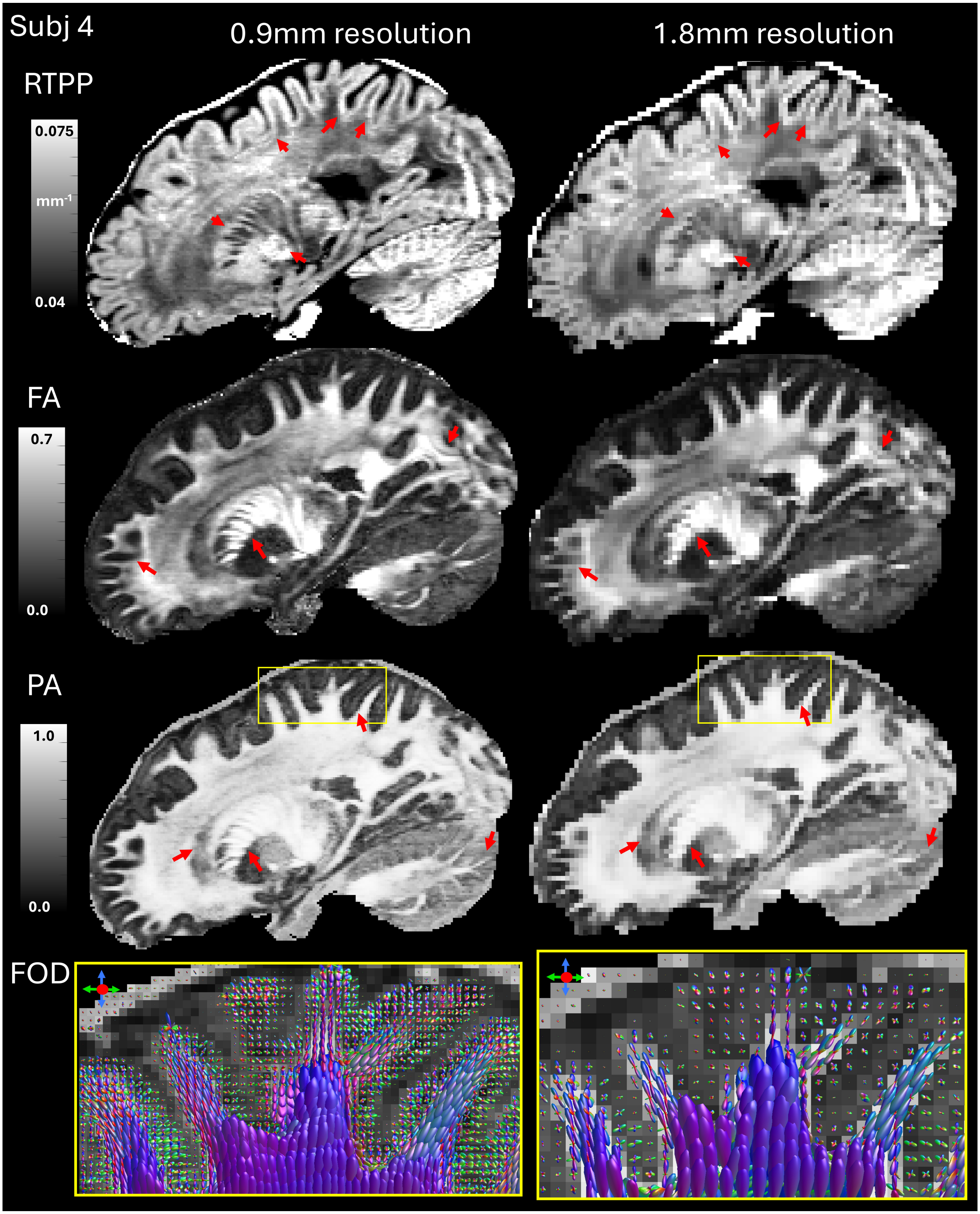


Figure 4: High-resolution MAP-derived microstructural parameters show improved visualization of the GM/WM boundary (PA), cortical ribbon (RTPP), and subcortical structures (RTPP, PA, FA). Results shown from Subject 4.

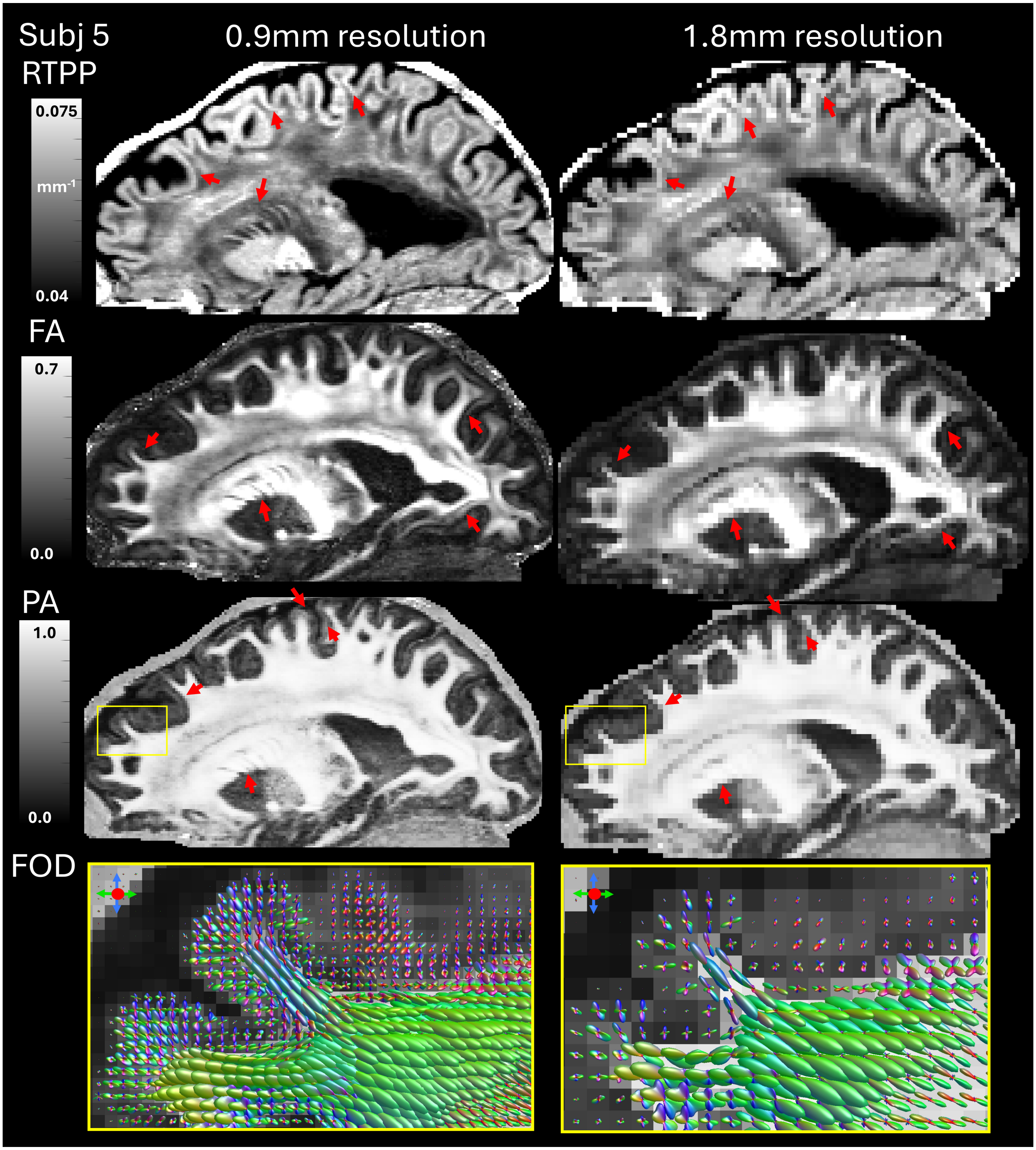


Figure 5: High-resolution MAP-derived microstructural parameters show improved visualization of the GM/WM boundary (PA), cortical ribbon (RTPP), and subcortical structures (RTPP, PA, FA). Results shown from Subject 5.
