## Supporting Information 5 for "High-resolution Mean Apparent Propagator (MAP) MRI for *In Vivo* Assessment of Brain Microstructure"

### 1 Supporting Information 5: Cortical Depth Profiles of MAP-MRI Parameters

For each participant, we intersected the FreeSurfer anatomical parcellation with the LayNii depth segmentation to define regions of interest (ROIs) for each anatomical region and depth compartment. We then computed the median of each MAP-MRI parameter across voxels within each ROI.

**Depth compartments.** scGM, superficial cortical gray matter; mcGM, middle cortical gray matter; dcGM, deep cortical gray matter; sWM, superficial white matter.

**Anatomical regions.** SFG, superior frontal gyrus; RMFG, rostral middle frontal gyrus; SPG, superior parietal cortex; LOG, lateral occipital cortex; IPG, inferior parietal cortex; SMG, supramarginal gyrus; IN, insula; STG, superior temporal gyrus; PoCG, postcentral gyrus; MTG, middle temporal gyrus; LOFG, lateral orbitofrontal cortex; MOFG, medial orbitofrontal cortex; PTR, pars triangularis; POR, pars orbitalis.

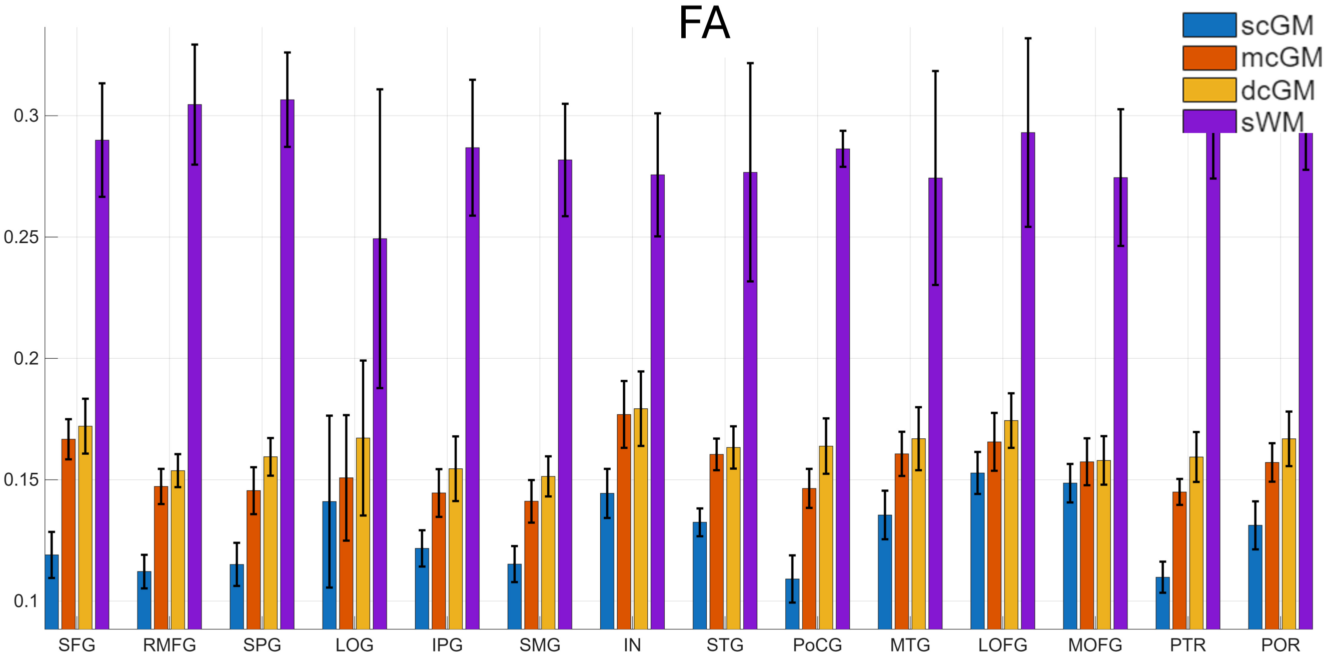


Figure 1: Group (N=5) statistics (mean and standard deviations) of the cortical depth dependence of the Fractional Anisotropy in several large cortical areas.

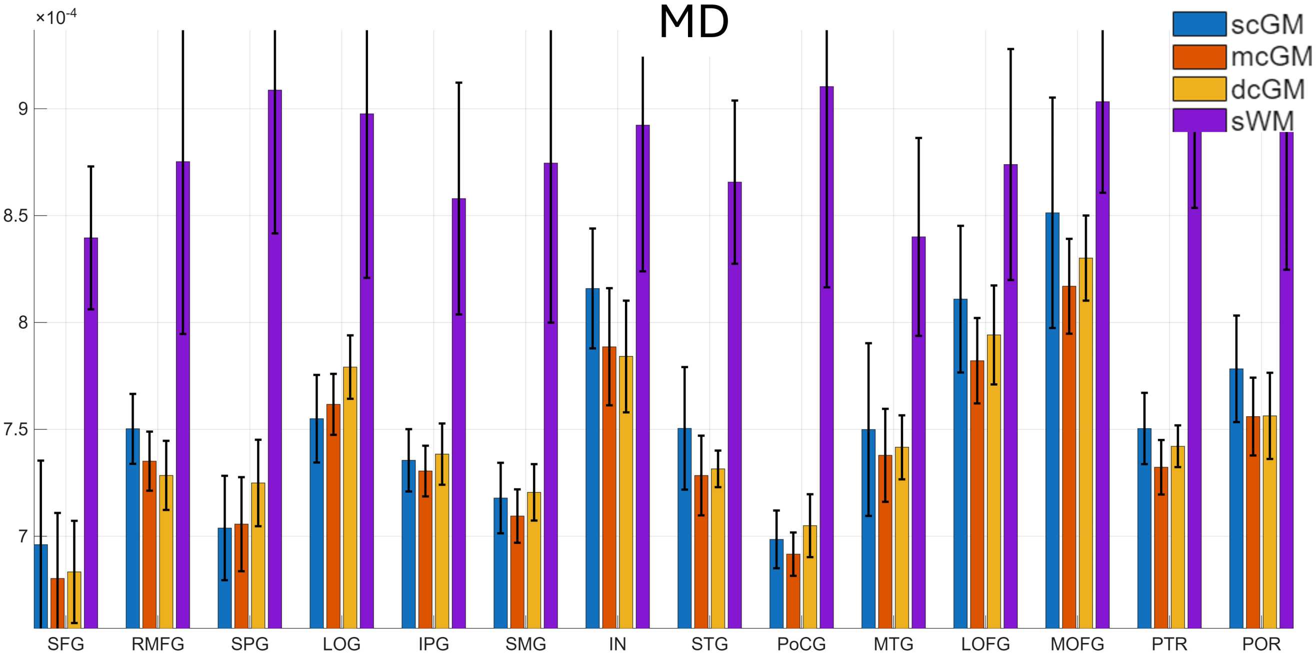


Figure 2: Group (N=5) statistics (mean and standard deviations) of the cortical depth dependence of the Mean Diffusivity in several large cortical areas.

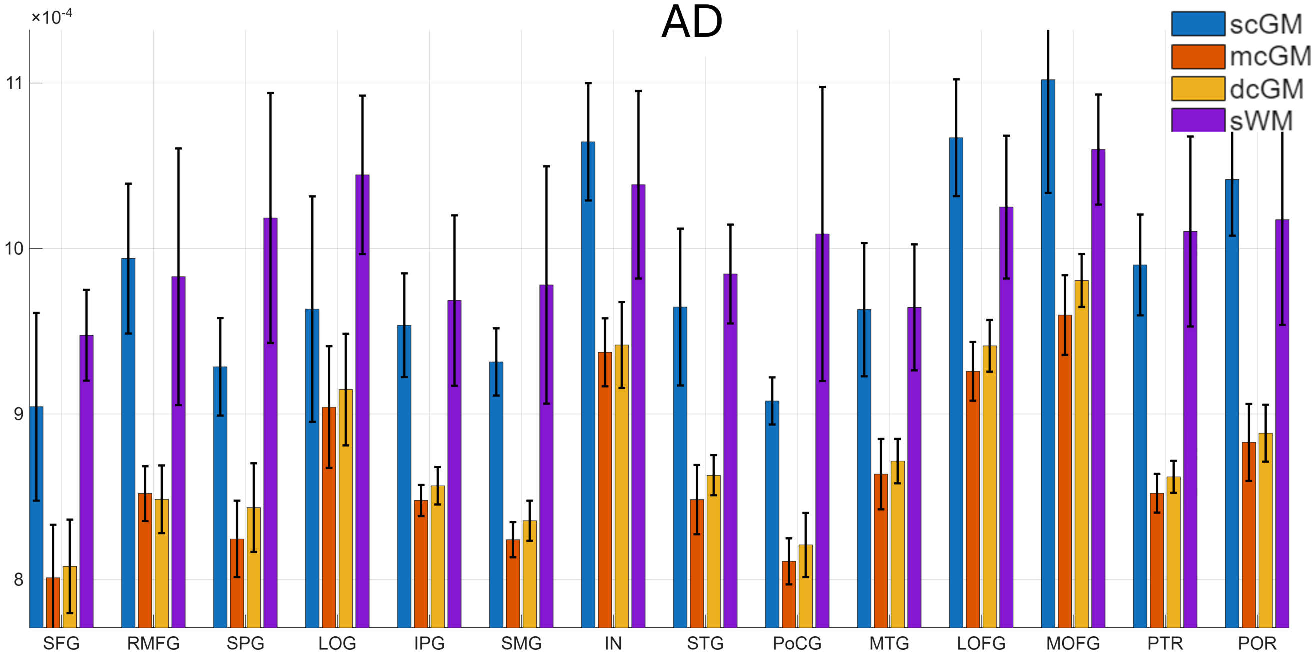


Figure 3: Group (N=5) statistics (mean and standard deviations) of the cortical depth dependence of the Axial Diffusivity in several large cortical areas.

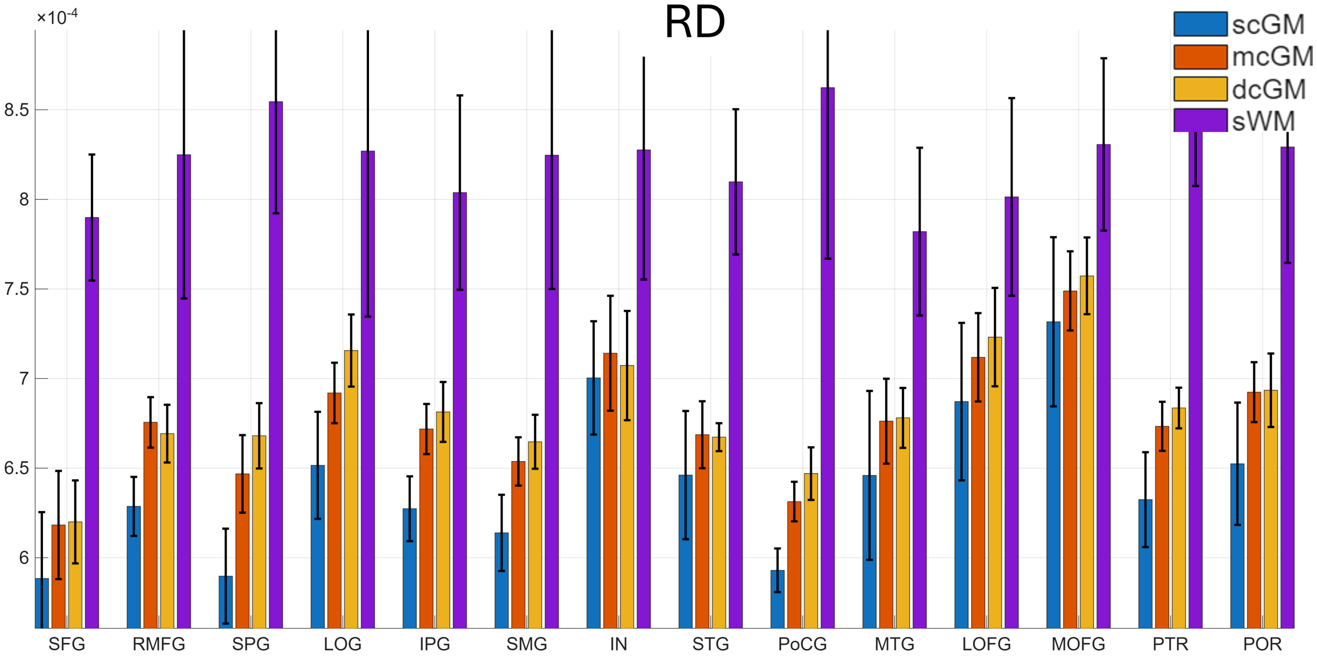


Figure 4: Group (N=5) statistics (mean and standard deviations) of the cortical depth dependence of the Radial Diffusivity in several large cortical areas.

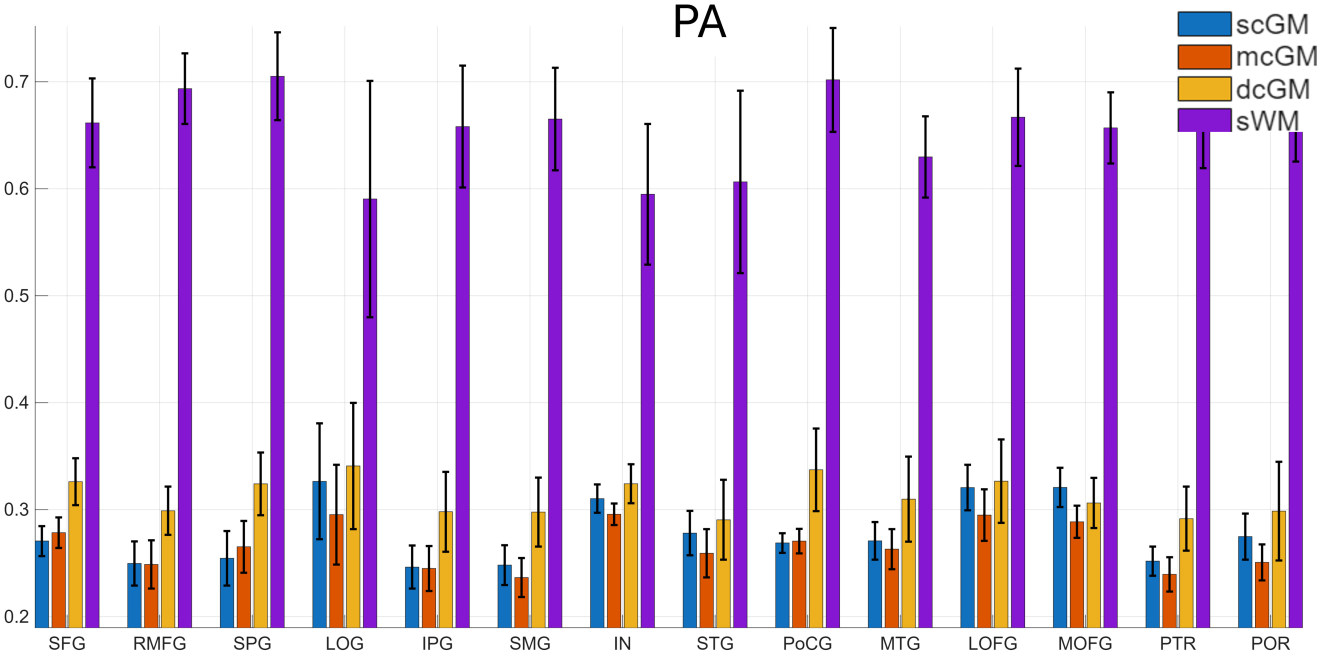


Figure 5: Group (N=5) statistics (mean and standard deviations) of the cortical depth dependence of the Propagator Anisotropy in several large cortical areas.

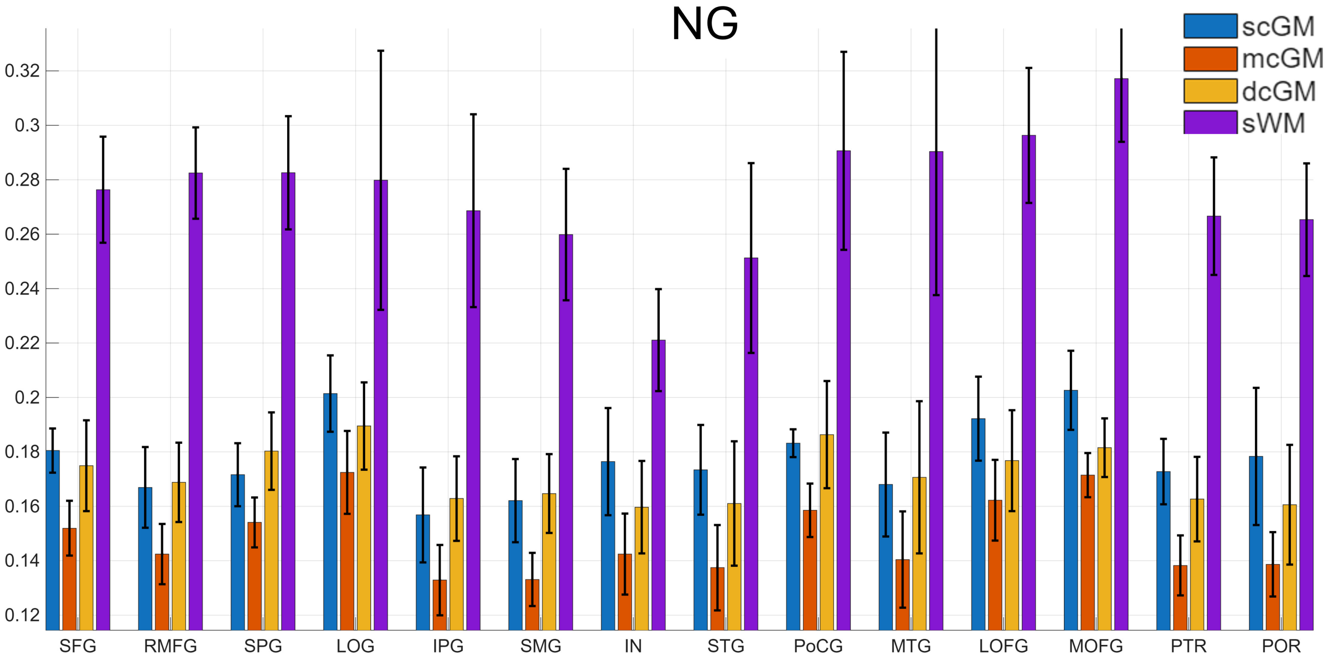


Figure 6: Group (N=5) statistics (mean and standard deviations) of the cortical depth dependence of the Non-Gaussianity in several large cortical areas.

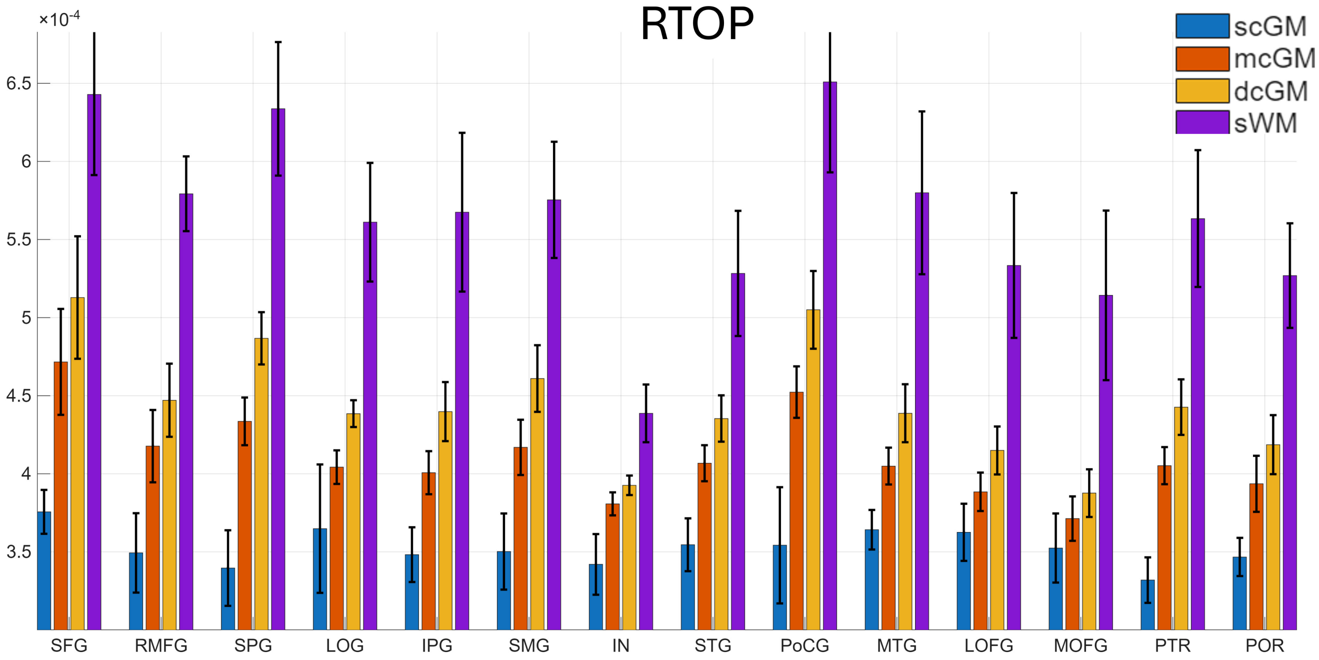


Figure 7: Group (N=5) statistics (mean and standard deviations) of the cortical depth dependence of the Return-to-Origin-Probability in several large cortical areas.

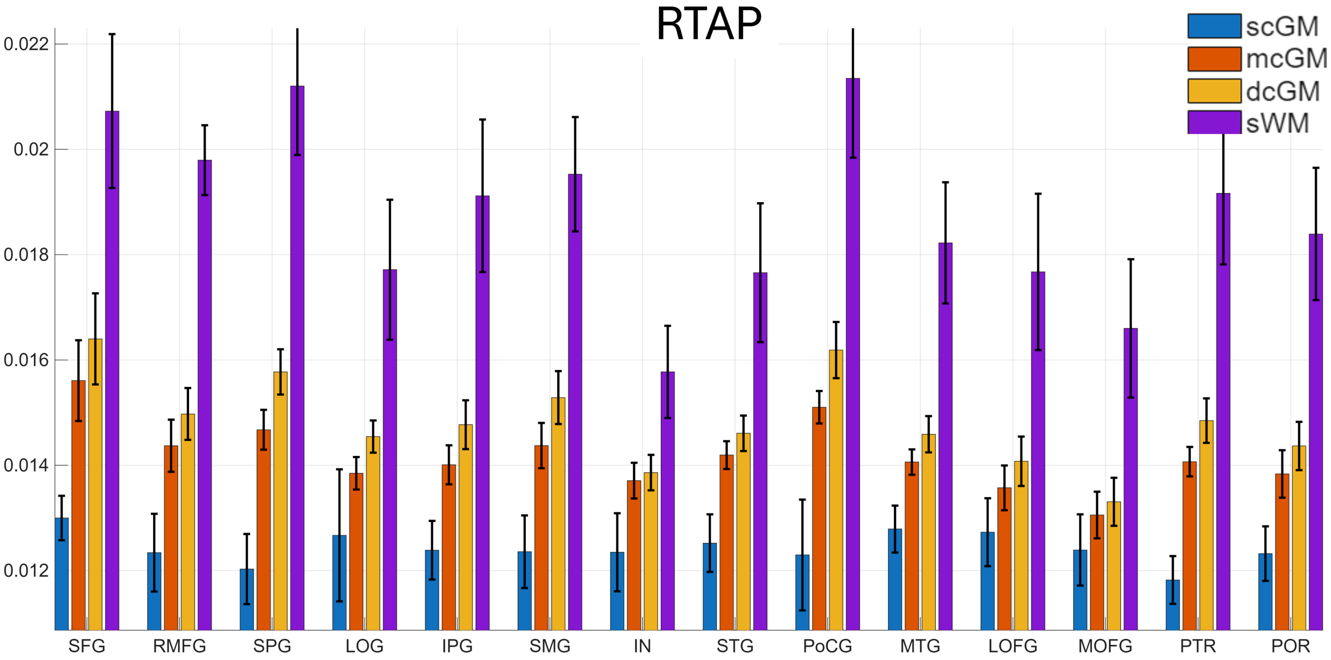


Figure 8: Group (N=5) statistics (mean and standard deviations) of the cortical depth dependence of the Return-to-Axis-Probability in several large cortical areas.

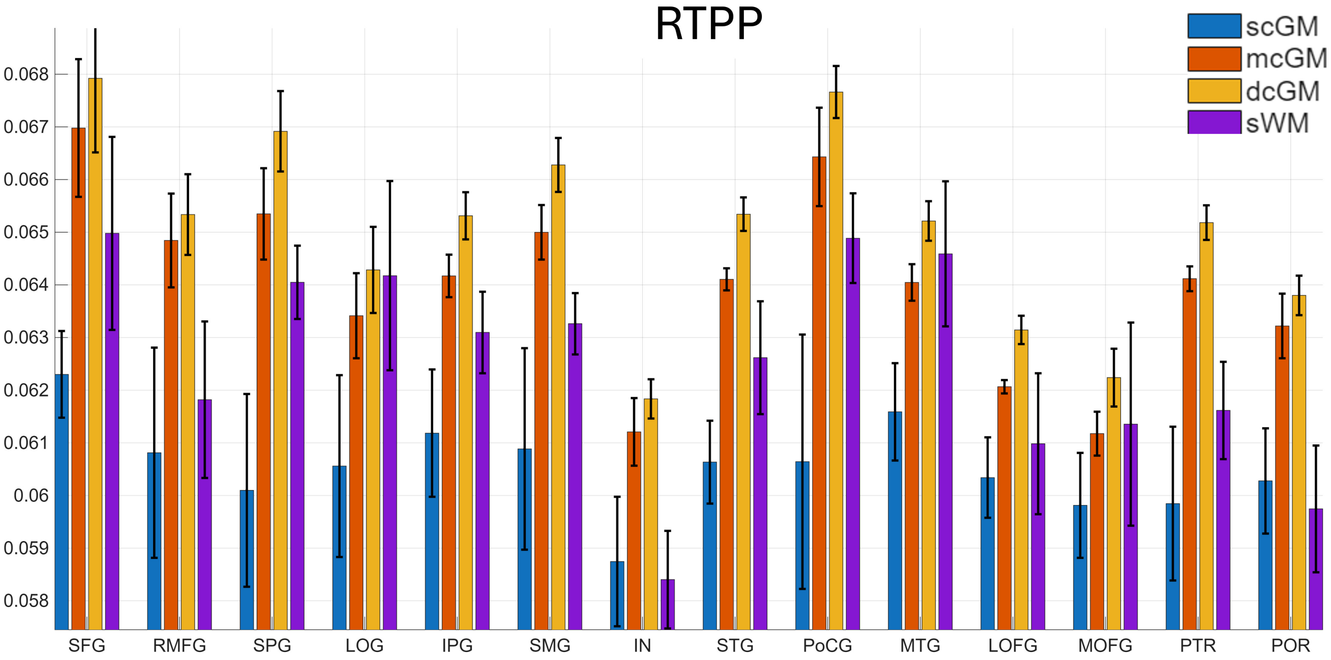


Figure 9: Group (N=5) statistics (mean and standard deviations) of the cortical depth dependence of the Return-to-Plane-Probability in several large cortical areas.
